# Drought Stress Reveals Variation in Agronomic Performance and Seed Composition among German Soybean Breeding Lines

**DOI:** 10.64898/2026.11.27.769639

**Authors:** Clemens Hacke, Christiane Balko, Volker Hahn, Karl Schmid

**Author notes:** Email addresses: CH, CB, VH.

## Abstract

The increase in extreme weather conditions caused by climate change has resulted in a heightened importance of drought tolerance in modern crop varieties. Soybean [Glycine max (L.) Merr.] is one of the most important crops for food production worldwide. The low water use efficiency of soybean however makes it especially susceptible to drought stress. While research on drought tolerance in soybean has been conducted extensively, the drought response of early maturing breeding material for the Northern European market was to our knowledge not assessed. Here we show that current breeding material has substantial variation for the response to drought stress and investigate underlying genetic loci. For our analyses a two-year field trial was conducted for 132 genotypes using a mobile rain-out shelter to administer drought stress. Twelve traits were measured in controlled and stressed plants. Genome wide association studies (GWAS) were performed for all traits independently for both conditions using genotypic data for 130 genotypes. Significant genotype by treatment effects for yield indicate a variable response to drought conditions between the genotypes. Our results showed that plant height in control conditions is the best indicator for the reduction of yield resulting of drought stress. We were able to identify drought specific QTL and classify candidate genes, including an auxin responsive GH3 family protein. The role of GH3 family proteins in limiting plant height in drought conditions was shown for multiple crops, advocating its potential role in controlling plant height in soybean. Overall, our results show that current German breeding material has substantial variation for the response to drought conditions, which allows breeders to improve drought tolerance without the introgression of exotic breeding material.

## Introduction

Soybean [Glycine max (L.) Merr.] is one of the most important crops worldwide and is playing an increasingly prominent role in the nutrition of the global population due to an increasing demand for plant based proteins (Singer et al., 2023). Soybean import volumes to Germany have remained relatively stable at between 3 and 3.5 million tons in recent years (DESTASIS, 2026b), In contrast, the area cultivated with soybean in Germany has increased substantially, from 15,800 hectares in 2016, when records began to 43,300 hectares in 2025 (Eurostat, 2026). Over the same period, soybean yields in Germany have fluctuated considerably from year to year, with an average yield of 2.8 tons (DESTASIS, 2026a), significantly lower than the average yield of 3.4 tons in the United States (USDA, n.d.). To close this productivity gap, breeding efforts aimed at adapting soybean genotypes to the European and German climatic conditions are ongoing (Fogelberg & Recknagel, 2017). The need to grow early maturing varieties (Maturity groups 000 to II) in Northern Europe (Kurasch et al., 2017) restricts the genetic resources available for breeding, as these maturity groups represent only a subset of the genetic diversity found in soybean (Andrijanić et al., 2023; Haupt & Schmid, 2025). Climate change and the increasing frequency and severity of extreme weather events (Pirani et al., 2024), are making drought tolerance an increasingly important breeding target for soybean cultivation in Europe (Büntgen et al., 2021). Globally, drought has long been recognized as one of the major limiting factors in soybean production (Chebrolu et al., 2016; Das et al., 2017; Sloane et al., 1990), partly due to the relatively low water-use efficiency of soybean (Gonçalves et al., 2017). Evaluating drought stress responses in European breeding material is therefore a key objective of ongoing breeding programs.

Soybean yield reductions of up to 40% under drought stress have been reported (Specht et al., 1999), with other studies indicating potential yield losses of up to 80%, depending on the severity and timing of drought (Guimarães-Dias et al., 2012). The reproductive stage is considered the most drought-sensitive phase of soybean development (Nogueira & Nagai, 1988). Water deficits during this stage can result in severe yield losses (Chebrolu et al., 2016; Das et al., 2017), partly due to increased seed abortion (Duan et al., 2026).

Research on drought-tolerant soybean genotypes has identified several physiological and morphological traits that may contribute to improved drought tolerance (Arya et al., 2021), with increased water use efficiency appearing particularly promising (Ye et al., 2020). Genotypes exhibiting the slow-wilting phenotype (Sloane et al., 1990) have been identified as valuable genetic resources for drought tolerance in soybean and have been extensively studied (Hufstetler et al., 2007; Sinclair et al., 2008; Ye et al., 2020). This phenotype is characterized by a delayed onset of canopy wilting under drought conditions and has been used to develop several late-maturing drought-tolerant varieties (Devi et al., 2014). Root characteristics represent another potential target for improving drought tolerance, and the shoot-to-root biomass ratio has been shown to be highly correlated with yield under drought stress (*r*^2^ = 0.95; (Jumrani & Bhatia, 2019). This suggests that limiting aboveground biomass production relative to root growth may contribute to maintaining stable yields under drought conditions. Other studies have also reported negative correlations between plant height and yield under drought stress (Giordani et al., 2019). Osmotic adjustment in slow-wilting genotypes may also be associated with reduced shoot growth, or improved soil moisture extraction (Sloane et al., 1990). This findings are consistent with the positive correlation between SPAD measurements, as an indirect indicator of leaf chlorophyll content and photosynthetic capacity, and yield reported by Jumrani and Bhatia (Jumrani & Bhatia, 2019).

Although drought tolerance in soybean has been extensively studied, variation in drought responses across a large panel of early maturing breeding material has, to our knowledge, not yet been systematically assessed. Given the narrow genetic basis of German soybean breeding material (Haupt & Schmid, 2025) and the increasing importance of drought tolerance in the context of climate change (Hatfield et al., 2011), evaluating the genetic variation for drought tolerance in current breeding material is an important objective of soybean breeding programs. The use of rainout shelters allows breeding material to be evaluated in its target production environment over multiple years, while ensuring sufficient drought stress. The objectives of this study were to: (i) evaluate genotypic variation in drought responses and identify promising candidates for breeding drought-tolerant varieties, (ii) investigate the relationships among measured traits under both control and drought conditions, and (iii) assess the underlying genetic architecture using genome-wide association studies (GWAS). Our results revealed considerable genetic variation in drought responses among current soybean breeding lines, indicating that standing genetic variation provides opportunities within existing breeding programs. Furthermore, we identified several drought-specific quantitative trait loci (QTL) that provide insights into the genetic architecture of drought relative traits in early maturing soybean breading material.

## Material and Methods

### Plant Material and Field Trials

This study was based on plant material from the soybean [*Glycine max (L.) Merr.*] breeding program at the State Plant Breeding Institute of the University of Hohenheim. The dataset included 132 genotypes, of these six were registered varieties, and 126 were advanced breeding lines F6 to F8 developed using single-seed descent. The 126 lines can be traced back to 21 distinct crosses. To evaluate drought stress tolerance, we carried out a field trial using a rainout shelter located in Groß-Lüsewitz in Northern Germany. The aim of the field trial was to expose the genotypes to severe drought stress. The drought treatment was administered by covering the experimental plots with a mobile rain out shelters during rainfall and keeping it open otherwise. The treatment was applied at two levels, control and drought stress. The drought stress was applied starting with the beginning of flowering. Optimal irrigation of the control treatment and the drought treatment before the initiation of drought stress was provided using drip irrigation and controlled using time domain reflectometry probes. The trial design was a resolvable incomplete block design; it was conducted for two years in 2023 and 2024. Each year had two repetitions for both treatments, and each repetition was split into 12 incomplete blocks.

The traits measured in the trial were the time of beginning of flowering, end of flowering and maturity defined as days after sowing. The plant height measured as the mean of three plants after flowering in cm, the number of pods per plant as the mean out of 10 plants, the yield measured in dt/ha at 86% dry matter content, the thousand seed weight in g at 86% dry matter content and the number of seeds per plot calculated from the previous traits. In addition, the quality traits protein content and oil content were measured as percentages based on dry matter. In 2023 these percentages were measured using a Polytech 2120 spectrometer (Polytech GmBH, Waldebronn, Germany) and near infrared spectroscopy. In 2024, the same measurements were conducted using a Zeiss Corona Extreme (Zeiss G, Oberkochen, Germany). Chlorophyll content was measured at two time points indirectly using aKonica Minolta SPAD 502Plus meter. The first SPAD measurement was conducted at stress begin and the second measurement between four and five weeks after the stress was applied.

### Genotyping of breeding lines

The breeding lines were genotyped by low coverage whole genome sequencing. Seeds were available for 130 of the 132 genotypes present in the field trials. The seeds were grown in a greenhouse at the University of Hohenheim until sufficient leaf tissue was available for DNA extraction. Young leaves were then sampled and dried using a desiccator and silica gel. DNA was subsequently extracted using the Genomic Micro AX Blood Gravity extraction kit (A&A Biotechnology, Gdynia, Poland) following the manufacturer’s instructions. DNA purity and quality were assessed using agarose gel electrophoresis and a NanoDrop 2000c Spectrophotometer (Thermo Scientific), while DNA concentration was measured using a Qubit 2.0 Fluorometer (Invitrogen). Multiplexed short read libraries for whole genome sequencing were prepared in-house using the Illumina DNA Prep (M) tagmentation kit and IDT for Illumina DNA/RNA UD Indexes, following the manufacturer’s instructions. Several quality control steps were performed using a Qubit 2.0 fluorometer, a Blue Pippin system (Saige Science) and a 2100 Bioanalyzer (Agilent Technologies). The libraries were sent to BMKGENE (Münster, Germany) for low-coverage whole-genome sequencing. Sequencing was performed on an Illumina NovaSeq X platform using 25B flow cells and 150-bp paired-end reads (PE150), targeting a minimum average sequencing depth of approximately 3x per sample across. The samples were sequenced in three separate batches.

Raw sequencing reads were processed using an in-house mapping pipeline. Reads were filtered using Trim Galore v0.4.5 (Krueger, 2015) using the parameters `-q 30, --length 20 and –paired`. The filtered reads were then aligned separately for each sample against version 4 of the Williams soybean reference genome for soybean (Valliyodan et al., 2019) using BWA-MEM v0.7.17 (Li, 2013). The resulting alignment files were sorted and indexed using SAMtools v1.6 (Danecek et al., 2021). Prior to variant calling, SAMtools v1.15.1 was used to retain only reads mapped as proper pairs `(-f 3`) and to exclude secondary `(-F 264`) and supplementary `(-F 2048`) alignments. In addition, a minimum mapping quality of 30 was required `(-q 30`). Duplicate reads were subsequently marked using the `SAMtools fixmate -m` and `markdup` commands. The resulting BAM files were split by chromosome to enable parallel variant calling. Variant calling was performed using BCFtools v1.15.1(Danecek et al., 2021) First, genotype likelihoods were calculated using bcftools mpileup with the parameters `-q 20, -Q 20, --max-depth 300`, and `-a DP, AD, ADF, ADR, SP`. Variants were then called using bcftools call with the `-mv` option to retain only variant sites. After merging the chromosome-specific VCF files, the resulting dataset contained 8,444,146 unfiltered SNPs. Heterozygosity was calculated for each SNP using VCFtools v0.1.16 (Danecek et al., 2011), and SNPs with more than 10% heterozygosity were excluded. Further filtering was performed using VCFtools to remove variants with more than 50% missing genotype calls, non-biallelic SNPs, and variants with a minor allele frequency below 0.05. Genotype calls supported by a sequencing depth of two or fewer reads were set to missing. Subsequently, all insertions and deletions (indels) were removed using BCFtools. The filtered dataset was imputed using Beagle v5.4 (Browning, 2021). The final imputed VCF file contained 350,795 high-quality SNPs for downstream analyses.

### Phenotypic Data Analysis

The drought experiment was analyzed using a mixed-model approach. For the trait number of pods per plant, a generalized linear mixed model (GLMM) assuming a Poisson distribution was fitted, whereas linear mixed models (LMMs) were used for all other traits. Both approaches included the same model terms. Model selection was performed by calculating the average Akaike weights of candidate models across all (Wagenmakers & Farrell, 2004). Based on these weights, the following mixed model was selected for the analysis of the complete trial:

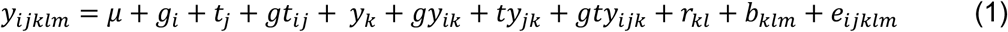

where *y_i_*_j*klm*_ denotes the observed value of the respective trait for the i_th_ genotype under the j_th_ treatment in the k_th_ year, l_th_ replication*, and* m_th_ incomplete block. The term *μ* represents the overall mean*; g_i_* is the effect of the i_th_ genotype*; t*_j_ is the effect of the j_th_ treatment*; gt_i_*_j_ *is* the genotype*-*by*-*treatment interaction*; y_k_* is the effect of the k_th_ year*; gy_ik_is* the genotype*-*by*-*year interaction, *ty*_j*k*_ is the treatment*-*by*-*year interaction, and *gty_i_*_j*k*_ *is* the three-way genotype*-*by*-*treatment*-*by*-*year interaction. Furthermore, *r_kl_* represents the effect of the l_th_ replication nested within the k_th_ year, *b_klm_* is the effect of the m_th_ incomplete block nested in the l_th_ replication of the k_th_ year, and *e_i_*_j*klm*_ *is* the residual error. Genotype, treatment, and genotype-by-treatment interaction effects were treated as fixed, whereas all remaining effects were treated as random. Separate residual error variances were estimated for the two experimental years, 2023 and 2024. Outlier detection was performed separately for each trait using the Bonferroni–Holm procedure (Bernal-Vasquez et al., 2016). The significance of fixed effects was assessed using Wald tests. For the estimation of variance components, all model effects were treated as random. The significance of the variance components was assessed using likelihood ratio tests (Stram & Lee, 1994), excluding components associated with the experimental design from significance testing.

To assess drought responses within each treatment, the dataset was divided into two subsets corresponding to the control and drought treatments. The following reduced mixed model was fitted separately to each subset:

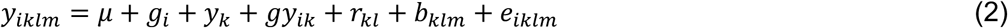

where all effects retain their definitions from the full model, with genotype (*g)* being the only fixed effect. Variance components and their significance were estimated using the same procedures as for the full model. Best linear unbiased estimates (BLUEs) were calculated for each genotype within each treatment using the reduced model.

For both the full and reduced models, trait-specific broad-sense heritability was estimated using the approach of (Cullis et al., 2006; Schreck et al., 2019):

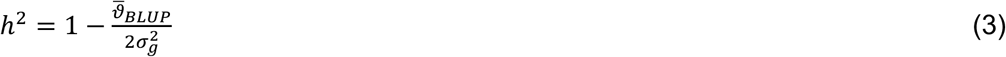

where *ϑ̅_BLUP_* is the mean variance of pairwise differences between best linear unbiased predictors (BLUPs), and *σ^2^_g_* is the genetic variance (Cullis et al., 2006; Schreck et al., 2019).

Based on the genotype BLUEs, Pearson correlation coefficients were calculated for all pairs of traits separately under control and drought conditions. To assess whether correlations differed significantly between treatments, the correlation coefficients were compared using Fisher’s *z*-transformation. Two-sided *p*-values were calculated from the resulting test statistics and adjusted for multiple testing using the Benjamini–Hochberg false discovery rate (FDR) procedure (Benjamini & Hochberg, 1995). In addition, correlations between genotype BLUEs under control and drought conditions were calculated for each trait.

To quantify the effects of drought stress on grain yield, the relative yield reduction was calculated for each genotype. In addition, the drought susceptibility (Fischer & Maurer, 1978) was calculated as

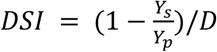

where *Y_s_ and Y_p_* represent grain yield under drought and control conditions, respectively, and *D* represents the overall drought intensity, calculated as:

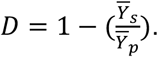

Here, *Y̅_s_* and *Y̅_p_* denote the mean grain yields across all genotypes under drought and control conditions, respectively. A DSI below 1 indicates that a genotype exhibits a smaller relative yield reduction than the panel average. Furthermore, the stress tolerance *index* (Fernandez, 1992) was calculated as

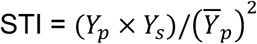

Higher STI values indicate genotypes with relatively high yields under both control and drought conditions. Associations between the drought tolerance indices and the recorded traits were assessed using Spearman’s rank correlation coefficients. The resulting *p*-values were adjusted for multiple testing using the Benjamini–Hochberg FDR procedure (Benjamini & Hochberg, 1995). To account for the potential bias arising from the greater relative yield reductions observed in high-yielding genotypes under control conditions, correlations involving relative yield reduction were additionally calculated for a restricted subset comprising the top 20% of genotypes based on grain yield under control conditions (*n = 26*).

In addition to Pearson correlations between phenotypic traits, genetic correlations were estimated as:

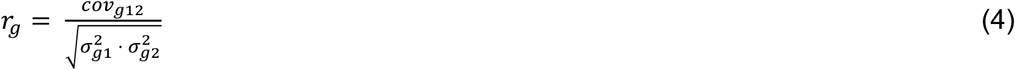

where *cov*_g12_ represents the genetic covariance between two traits and *σ^2^_g1_ and σ^2^_g2_* represent their respective genetic variances. Genetic correlations were estimated for two types of comparisons. First, genetic correlations between the same trait under control and drought conditions were estimated using a simplified version of the full model (Equation 1):

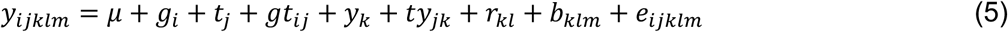

All effects retained their definitions from Equation 1. The genotype-by-year and genotype-by-treatment-by-year interaction effects were excluded because their inclusion adversely affected model performance. The genotype effect was modeled using an unstructured variance–covariance matrix across treatments, allowing the estimation of genetic variances under control and drought conditions and the genetic covariance between treatments.

Second, genetic correlations between different traits within each treatment were estimated using bivariate mixed models fitted separately to all pairwise combinations of traits. These analyses were performed independently for the control and drought subsets. The models followed Equation 2, excluding the genotype-by-year interaction effect. The genotype effect was modeled using an unstructured variance–covariance matrix across traits, allowing the estimation of trait-specific genetic variances and their covariance. All statistical analyses were performed, and figures were generated, using R version 4.4.0 (R Core Team, 2024-04-24) and additional R packages. Mixed-model analyses were conducted using ASReml-R version 4.2.0.355 (Butler et al., 2023).

### Genetic Data Analysis

To characterize the genetic diversity and population structure of the soybean breeding panel, we analyzed genetic relationships among genotypes, patterns of linkage disequilibrium (LD), and runs of homozygosity (ROH). For these analyses, PLINK input files were generated using PLINK v1.9.0-b.8 (Chang et al., 2015; Purcell et al., 2007).

LD-based pruning was performed using the --indep-pairwise function with the parameters 50 20 0.7, corresponding to windows of 50 SNPs, a step size of 20 SNPs, and the removal of one SNP from each pair exceeding an r^2^ threshold of 0.7. Principal component analysis (PCA) was subsequently performed using the LD-pruned dataset. The first 20 principal components were calculated using the --pca 20 function in PLINK (Yang et al., 2011). The results were visualized using scatter plots of individual principal components and a scree plot showing the proportion of genetic variance explained by each component. To characterize LD decay, we used PopLDdecay v3.43 (C. Zhang et al., 2019) to calculate pairwise LD between SNPs. The resulting *r^2^* values were grouped into bins according to the physical distance between SNPs. LD decay was visualized using a scatter plot with a fitted LOESS curve, highlighting the physical distances at which the fitted curve fell below *r^2^* thresholds of 0.3 and 0.2.

To further investigate genetic relationships among the genotypes, we constructed a tree based on genetic distances using the unpruned SNP dataset. The tree was generated using FastreeR v2.1.3 (Gkanogiannis et al., 2016), which calculates a cosine-based dissimilarity measure between genotypes, bounded between 0 and 1. The resulting distance matrix was used to construct a tree through hierarchical clustering. Both steps were performed using the VCF2TREE function in FastreeR. Branch support was assessed using 100 bootstrap replicates. The resulting tree was visualized in R using the ape package v5.8.1 (Paradis & Schliep, 2019). Tree tips were colored according to the crosses from which the genotypes originated. Red tip labels indicated registered varieties, whereas green tip labels highlighted genotypes that performed well under both control and drought conditions.

Runs of homozygosity were identified using the roh function in BCFtools (Danecek et al., 2021), applied to the non-imputed, biallelic SNP dataset. ROH segments were extracted from the resulting output. To characterize the genome-wide distribution of ROH, each chromosome was divided into non-overlapping 100-kb windows. For each window, the percentage of genotypes carrying at least one overlapping ROH segment was calculated. The resulting genome-wide ROH profiles were visualized in R.

### Genome Wide Association Studies

Genome wide association studies were conducted using REGENIE v.4.1 (Mbatchou et al., 2021). The previously described PLINK-format files, containing the unpruned, imputed SNP dataset, were used as input. To account for potential confounding due to population stratification, the first five principal components from the genomic PCA were included as covariates. The number of principal components was selected based on the scree plot showing the proportion of genetic variance explained by each component.

GWAS analyses were performed separately for each trait under control and drought conditions, using treatment-specific best linear unbiased estimates (BLUEs) as phenotypic input. To increase the statistical power of GWAS by incorporating information from neighboring SNPs, we applied a local score approach. This method was originally introduced in genetics to improve the detection of selective sweeps (Fariello et al., 2017) and was subsequently proposed to increase the power of single-locus GWAS by aggregating association signals across neighboring markers.

The local score approach is particularly useful for identifying minor quantitative trait loci (QTL), as it combines association signals from neighboring variants while accounting for linkage disequilibrium (LD). By accumulating signals across adjacent SNPs, the method can identify genomic regions with moderate association signals, even when no individual SNP exceeds the Bonferroni-corrected significance threshold.

Because drought responses are generally polygenic and our study aimed to identify drought-specific QTL, we focused particularly on detecting minor QTL potentially contributing to genetic variation under drought conditions.The local score approach uses the *p*-values obtained from a single-locus GWAS model, in this case REGENIE, to calculate a score for each SNP. For a *p*-value *p_i_* at *i_th_* locus, the score is defined as

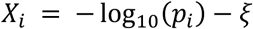

where *ξ* is a user-defined parameter (Bonhomme et al., 2019). Values of *ξ* between 2 and 3 have been proposed for detecting minor QTL (Bonhomme et al., 2019). In this study, we selected *ξ*= 2 after evaluating several alternative values. Based on these scores, the Lindley process was calculated sequentially along each chromosome as:

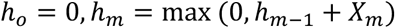

The local score statistic was defined as the maximum value of this process. Each candidate region was defined as the interval extending from the beginning of a positive local score excursion to its maximum (Bonhomme et al., 2019). The significance of candidate regions was assessed using chromosome-specific significance thresholds derived from a Gumbel approximation of the null distribution of the local score statistic. These thresholds were calculated using chromosome length and the autocorrelation *p* of − log_10_(*p*) values along each chromosome, with a significance level of *α* = 0.05. Local scores and significance thresholds were calculated using the R functions provided by (Bonhomme et al., 2019; Fariello et al., 2017). The results were visualized in R using Manhattan-style plots. For each trait, the visualization consisted of two panels. The first panel displayed the − log_10_(*p*) values obtained from REGENIE, with association signals under control conditions plotted above the horizontal axis and those under drought conditions plotted below it. The second panel displayed the calculated local scores and corresponding chromosome-wide significance thresholds, using the same arrangement to distinguish between control and drought conditions.

We identified all significant loci and examined their overlap across traits and treatment conditions. For this purpose, loci were redefined based on their physical proximity and a linkage disequilibrium (LD) threshold of *r^2^*=0.2. For each defined locus, the effect size was estimated using the REGENIE GWAS results, with the SNP showing the largest effect within the locus used as its representative. Based on these effect sizes and the previously estimated treatment-specific genetic variance components, we calculated the proportion of genotypic variance explained by each locus. Traits without a significant genotypic variance component were excluded from this analysis. To identify candidate genes within the associated genomic regions, genome annotations for version 4 of the Williams soybean reference genome (Valliyodan et al., 2019) were downloaded from SoyBase (https://www.soybase.org; (Campbell et al., 2026). Gene coordinates and structural features were extracted from the corresponding GFF3 file, while functional annotations were obtained from the associated annotation file. Candidate genes were identified based on positional overlap with the defined loci. A subset of genes considered particularly relevant was selected for presentation in this study based on their annotated functions.

## Results

### Population Structure in the Genetic Material

A total of 132 genotypes comprising 6 registered varieties and 126 advanced breeding lines were evaluated over two years. Genotypic data were available for 130 of these genotypes, including all 6 varieties. The advanced breeding lines originated from 21 distinct crosses, with some parents shared among crosses. Based on this known pedigree structure, we expected genotypes derived from the same crosses to cluster together, without pronounced differentiation across the breeding panel. The genomic principal component analysis (PCA) revealed clustering patterns that were broadly consistent with the known pedigree relationships (Figure 1a, S1). The first three principal components accounted for 13.1%, 11.1%, and 8.9%, respectively, of the variance explained by the first 20 principal components. Genotypes derived from the same crosses tended to cluster together, suggesting that shared ancestry contributed to the observed patterns of genetic variation. However, the PCA did not reveal clearly separated groups across the breeding panel. These patterns were further supported by the hierarchical clustering tree based on genetic distances (Figure 1b). High bootstrap support was observed for several terminal branches, indicating well-supported clusters of closely related genotypes, whereas bootstrap support generally decreased towards the deeper branches of the tree, suggesting greater uncertainty in the relationships among larger groups of genotypes.

**Figure 1:**
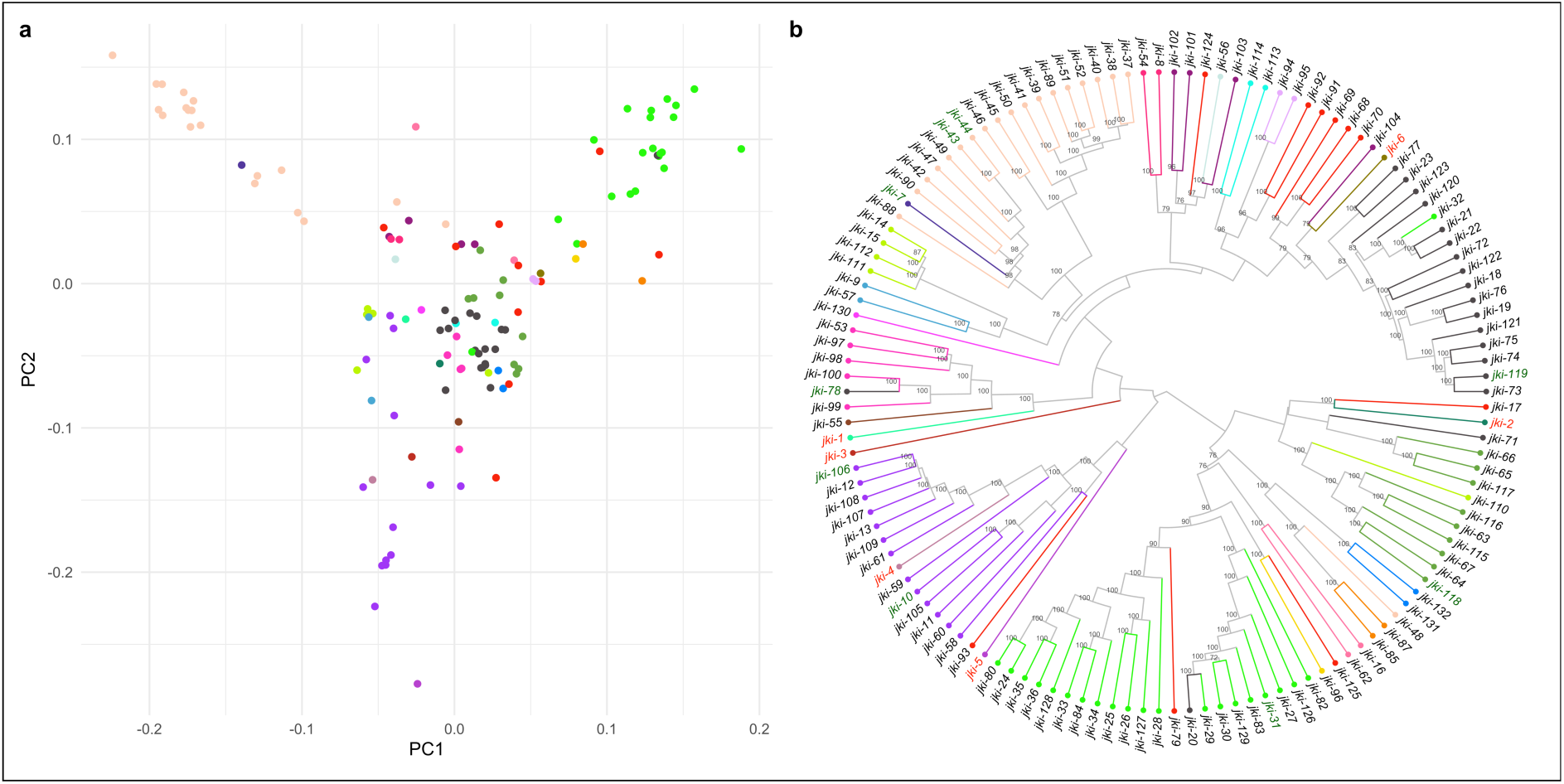
Visualization of the population structure in the breeding population. Colors denote the cross from which each genotype derives. a) Scatter plot visualization of the first two principal components from the genomic PCA calculated from the pruned genetic dataset. b) Distance-based clustering of the 130 genotypes. Tree reconstructed by hierarchical clustering (complete linkage) of pairwise cosine dissimilarities computed from genome-wide SNPs. Red labels mark the six registered varieties included in the trial; green labels mark the genotypes identified as high performing under both control and drought conditions. Node values are bootstrap support (%) from 100 replicates; only values ≥70% are depicted.

### Heritabilities under Control and Drought Conditions

All 12 measured traits differed significantly between control and drought treatments (Figure 2). In the drought treatment the plants exhibited an earlier stop of flowering and faster maturity times, a reduction in plant height and pods per plant, lower photosynthesis activity as measured by SPAD and a strong reduction of yield and seeds produced per plot. Among seed traits, thousand grain weight and protein content were reduced, whereas oil content was increased under drought stress.

**Figure 2:**
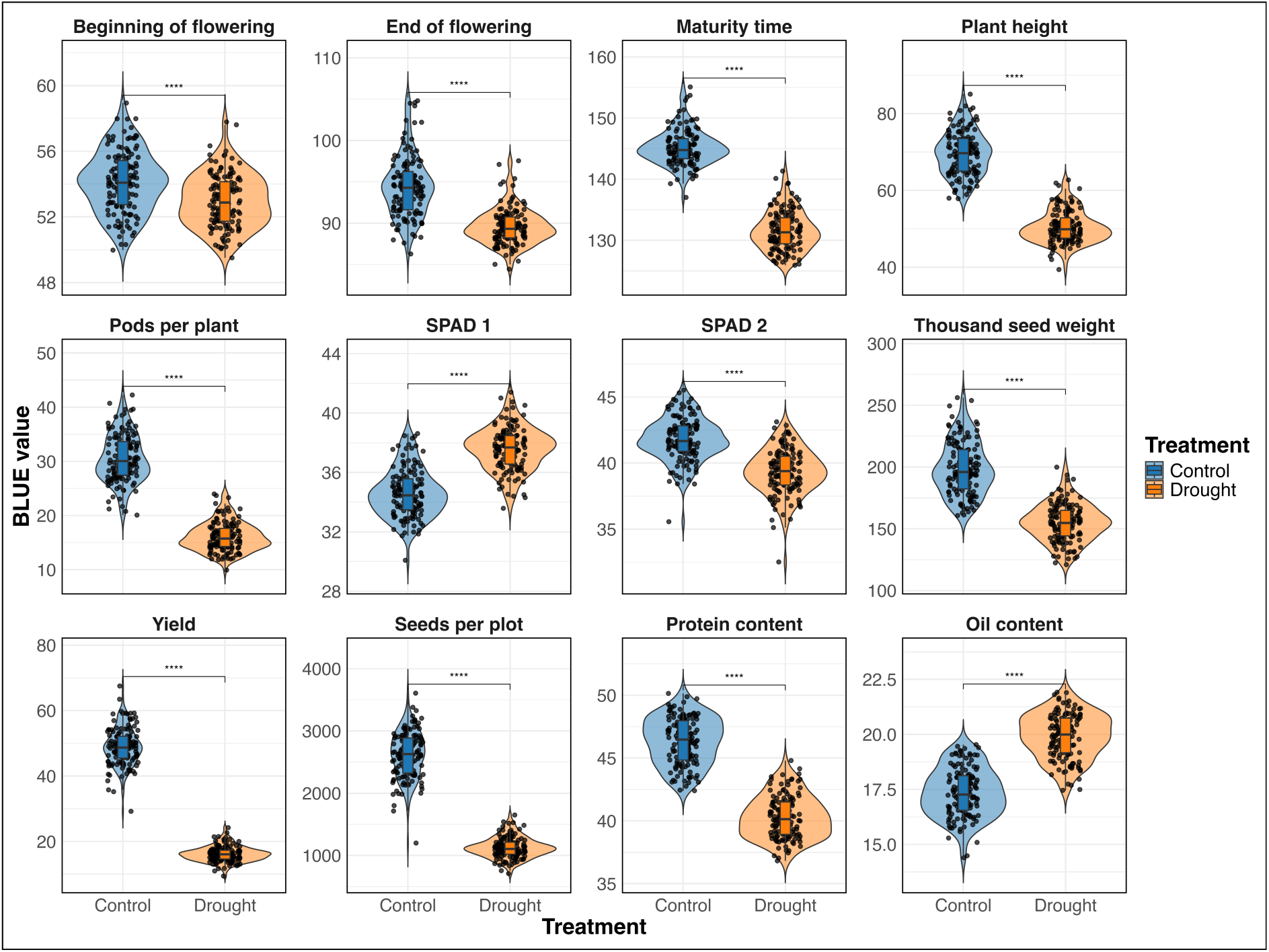
Overview of the analyzed traits. The BLUEs calculated using the treatment specific model are visualized as violin-plots with overlapping box-plots. The BLUEs were calculated across the two trial years 2023 and 2024. *** indicating a significant difference between the treatments with a p-value of less than 0.001.

Considerable genotypic variance was present for most traits (Table 1). We observed a significantly (p<0.001) higher genotypic variance in the control than the drought treatment, except for beginning of flowering, pods per plant and the second SPAD measurement, which showed a higher genotypic variance in the drought than the control treatment, although only the SPAD measurement was significantly different from the control treatment.

**Table 1:** Summary statistics, heritabilities and estimates of variance components for the traits beginning of flowering, end of flowering, maturity time, plant height, pods per plant, SPAD 1, SPAD 2, thousand seed weight, yield, seeds per plot, protein content and oil content.

|  | min | mean | max | h<sup>2</sup> | *σ*<sub>*g*</sub><sup>2</sup> | *σ*<sub>*y*</sub><sup>2</sup> | *σ*<sub>*gy*</sub><sup>2</sup> | *σ*<sub>*e*</sub><sup>2</sup>2023 | *σ*<sub>*e*</sub><sup>2</sup>2024 |
|---|---|---|---|---|---|---|---|---|---|
| ***Beginning of flowering*** |  |  |  |  |  |  |  |  |  |
| *Control* | 49.98 | 54.11 | 58.93 | 0.08 | 0.23 | 9.6*** | 2.61*** | 10.49 | 2.33 |
| *Drought* | 49.51 | 52.97 | 57.78 | 0.27 | 0.69 | 5.71*** | 1.53*** | 11.32 | 1.67 |
| **End of flowering** |  |  |  |  |  |  |  |  |  |
| Control | 86.28 | 94.39 | 104.8 | 0.50 | 6.24*** | 38.94*** | 5.24*** | 19.22 | 10.05 |
| *Drought* | 84.44 | 89.57 | 97.55 | 0.42 | 1.13*** | 121.91*** | 0 | 28.69 | 3.33 |
| **Maturity time** |  |  |  |  |  |  |  |  |  |
| Control | 137.01 | 145.21 | 155.08 | 0.56 | 4.31*** | 3.38 | 0.64 | 23.04 | 7.44 |
| *Drought* | 125.92 | 131.56 | 141.32 | 0.43 | 4.05*** | 17.13 | 3.04*** | 10.09 | 22.89 |
| **Plant height** |  |  |  |  |  |  |  |  |  |
| Control | 57.85 | 69.54 | 85.06 | 0.63 | 20.61*** | 0 | 10*** | 24.94 | 25.22 |
| *Drought* | 39.38 | 50.48 | 62.72 | 0.57 | 9.78*** | 0 | 3.89*** | 25.36 | 16.36 |
| **Pods per plant** |  |  |  |  |  |  |  |  |  |
| Control | 20.08 | 30.54 | 42.25 | 0.30 | 0.01 | 0.02 | 0.01*** | 1 | 1 |
| *Drought* | 9.94 | 16.09 | 23.98 | 0.23 | 0.01 | 0.02 | 0 | 1 | 1 |
| **SPAD 1** |  |  |  |  |  |  |  |  |  |
| Control | 30.08 | 34.6 | 38.62 | 0.53 | 1.39*** | 3.52*** | 0.49 | 3.69 | 3.42 |
| *Drought* | 33.58 | 37.59 | 41.41 | 0.37 | 0.79*** | 5.93 | 0.99*** | 2.78 | 3.46 |
| **SPAD 2** |  |  |  |  |  |  |  |  |  |
| Control | 35.56 | 41.81 | 45.53 | 0.00 | 0 | 21.09*** | 3.19*** | 4.01 | 7.14 |
| *Drought* | 32.51 | 39.35 | 43.12 | 0.40 | 0.91*** | 19.46 | 0.06 | 2.89 | 20.61 |
| **Thousand seed weight** |  |  |  |  |  |  |  |  |  |
| Control | 160.71 | 198.81 | 256.2 | 0.90 | 414.25*** | 417.1 | 44.96*** | 115.82 | 75.63 |
| *Drought* | 120.97 | 154.87 | 199.9 | 0.72 | 161.67*** | 376.91 | 39.36*** | 227.39 | 114.6 |
| **Yield (dt/ha)** |  |  |  |  |  |  |  |  |  |
| Control | 29.22 | 48.93 | 67.51 | 0.28 | 9.03*** | 31.42*** | 20.78*** | 40.67 | 59.13 |
| *Drought* | 9.44 | 16.2 | 24.22 | 0.07 | 0.37 | 0 | 3.68*** | 14.61 | 11.13 |
| **Seeds per plot** |  |  |  |  |  |  |  |  |  |
| Control | 1199.07 | 2614.73 | 3606.69 | 0.57 | 79821.39*** | 0.01 | 49854.04*** | 118064.78 | 146031.96 |
| *Drought* | 709.63 | 1125.13 | 1649.93 | 0.19 | 5201.99 | 32329.91 | 13517.52*** | 83715.17 | 38528.87 |
| **Protein content** |  |  |  |  |  |  |  |  |  |
| Control | 42.41 | 46.34 | 50.15 | 0.91 | 3.19*** | 0 | 0.22*** | 0.69 | 0.83 |
| *Drought* | 36.82 | 40.32 | 44.81 | 0.70 | 2.01*** | 0.11 | 0.62*** | 2.19 | 1.84 |
| **Oil content** |  |  |  |  |  |  |  |  |  |
| Control | 14.4 | 17.35 | 19.54 | 0.93 | 1.15*** | 1.49*** | 0.06*** | 0.22 | 0.19 |
| *Drought* | 17.46 | 19.92 | 21.92 | 0.75 | 0.76*** | 1.94*** | 0.19*** | 0.51 | 0.68 |

\*, \*\*, \*\*\* Significantly different from zero at the 0.05, 0.01 and 0.001 level of probability. σ<sub>g</sub><sup>2</sup> genotypic variance, σ<sub>y</sub><sup>2</sup> year variance, σ<sub>gy</sub><sup>2</sup>variance of the genotype by year interaction, σ<sub>e</sub><sup>2</sup>2023 and σ<sub>e</sub><sup>2</sup>2024 error variance of the respective year, h<sup>2</sup> heritability

For most traits the variance component of the treatment effect explained most of the variance (Table S1) in the full mixed model (Equation 1). Compared with the main treatment effect, the treatment-by-year and genotype-by-treatment-by-year interaction variance components explained considerably less variation, supporting our decision to analyze data from both years jointly. For end of flowering, the second SPAD measurement, yield and seeds per plot the genotype by treatment variance components were significant (Table S1), indicating a differential response of the genotypes to drought stress. This was supported by the Wald test conducted for the fixed effects in the full model (Table S2).

Treatment specific heritabilities vary between traits. For most traits, heritabilities were lower in the drought treatment, but heritabilities did not differ much of any trait between the two treatments (Table 1). The only exception is the second SPAD measurement for which no genotypic variance was observed under control conditions, resulting in a heritability of zero, while within the drought treatment the heritability of the trait was at a moderate 0.4. For the seed composition traits and thousand seed weight, heritabilities were very high under control conditions (0.90, 0.91 and 0.93 for thousand seed weight, protein content, and oil content, respectively) and remained high under drought conditions (0.72, 0.70 and 0.75, respectively). For most other traits, heritabilities were moderate under both treatments, ranging from 0.37 for SPAD1 under drought conditions to 0.63 for plant height under control conditions. Notable exceptions were yield and number of seeds per plot, for which heritabilities under drought conditions were low (0.07 and 0.19, respectively), compared with higher values under control conditions (0.28 and 0.57, respectively).

### Phenotypic Correlations between Conditions and Traits

Pearson correlation coefficients between trait values under control and drought conditions were moderate to high for most traits (Figure 3), ranging from *r* = 0.45 for the first SPAD measurement (SPAD1) to *r* = 0.84 for thousand seed weight. Exceptions were the second SPAD measurement (SPAD2; *r* = 0.3), yield (*r* = 0.3) and the number of seeds per plot (*r* = 0.38). These three traits also exhibited significant genotype-by-treatment variance components (Table S1), indicating changes in genotype ranging between control and drought conditions, which may explain the weaker correlations between treatments.

**Figure 3:**
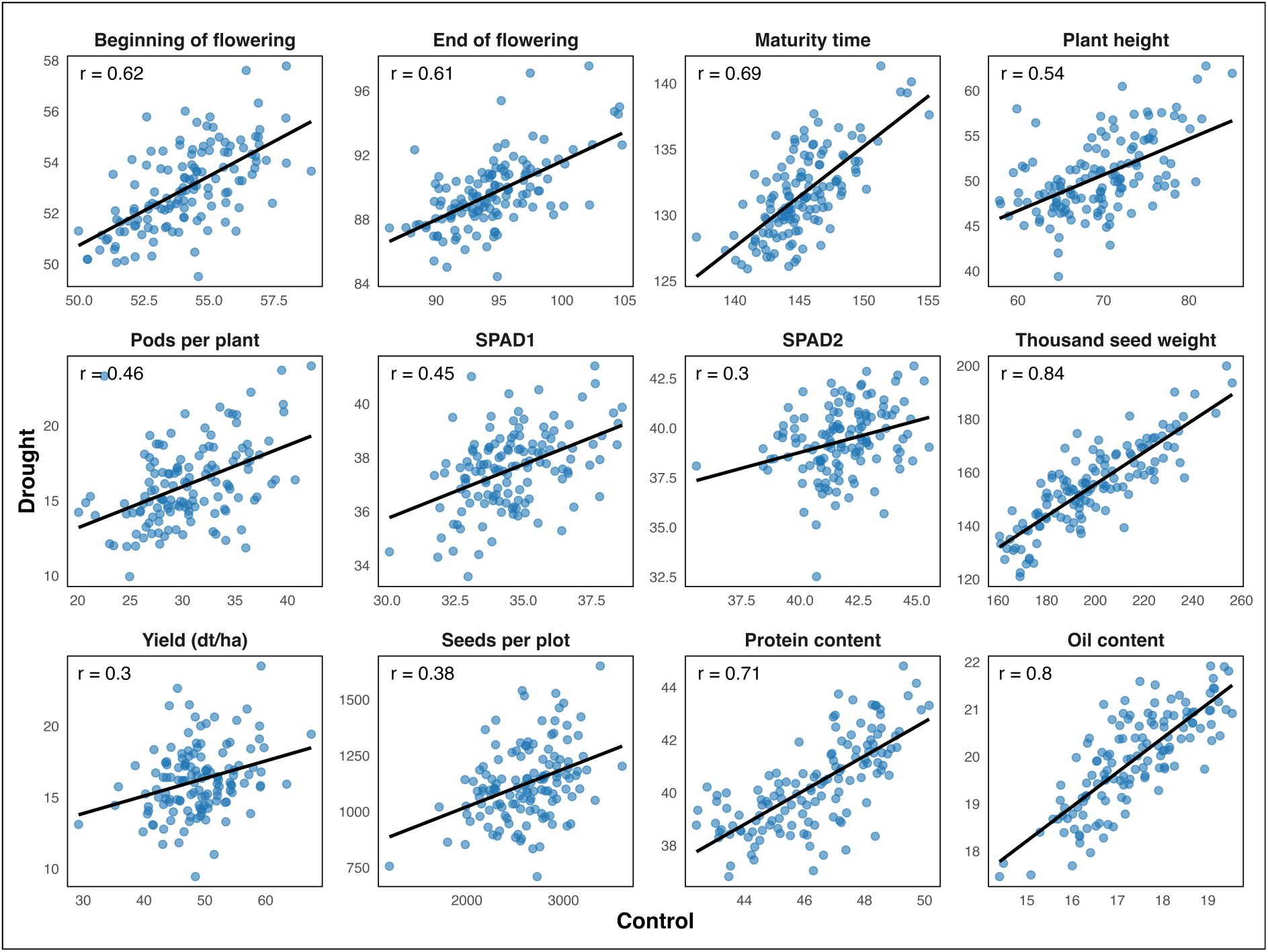
Correlations between control and drought treatment. Displayed as scatter plots with the control value on the x axis and the drought value on the y axis. The correlation is displayed as *r* in the plot.

Under control conditions, correlations among traits were largely consistent with expectations (Figure 4). Protein and oil content were strongly negatively correlated (*r* = -0.93), resulting in generally opposite patterns of correlation with other traits. Protein content was weakly negatively correlated with yield (*r* = −0.11), whereas oil content showed a weak positive correlation with yield (*r* = 0.1). Protein content was moderately positively correlated with plant height (*r* = 0.27), while oil content showed a moderate negative correlation with plant height (*r* = −0.24). Yield was most strongly correlated with seeds per plot (*r* = 0.69), followed by plant height (*r* = 0.37) and end of flowering (*r* = 0.25).

**Figure 4:**
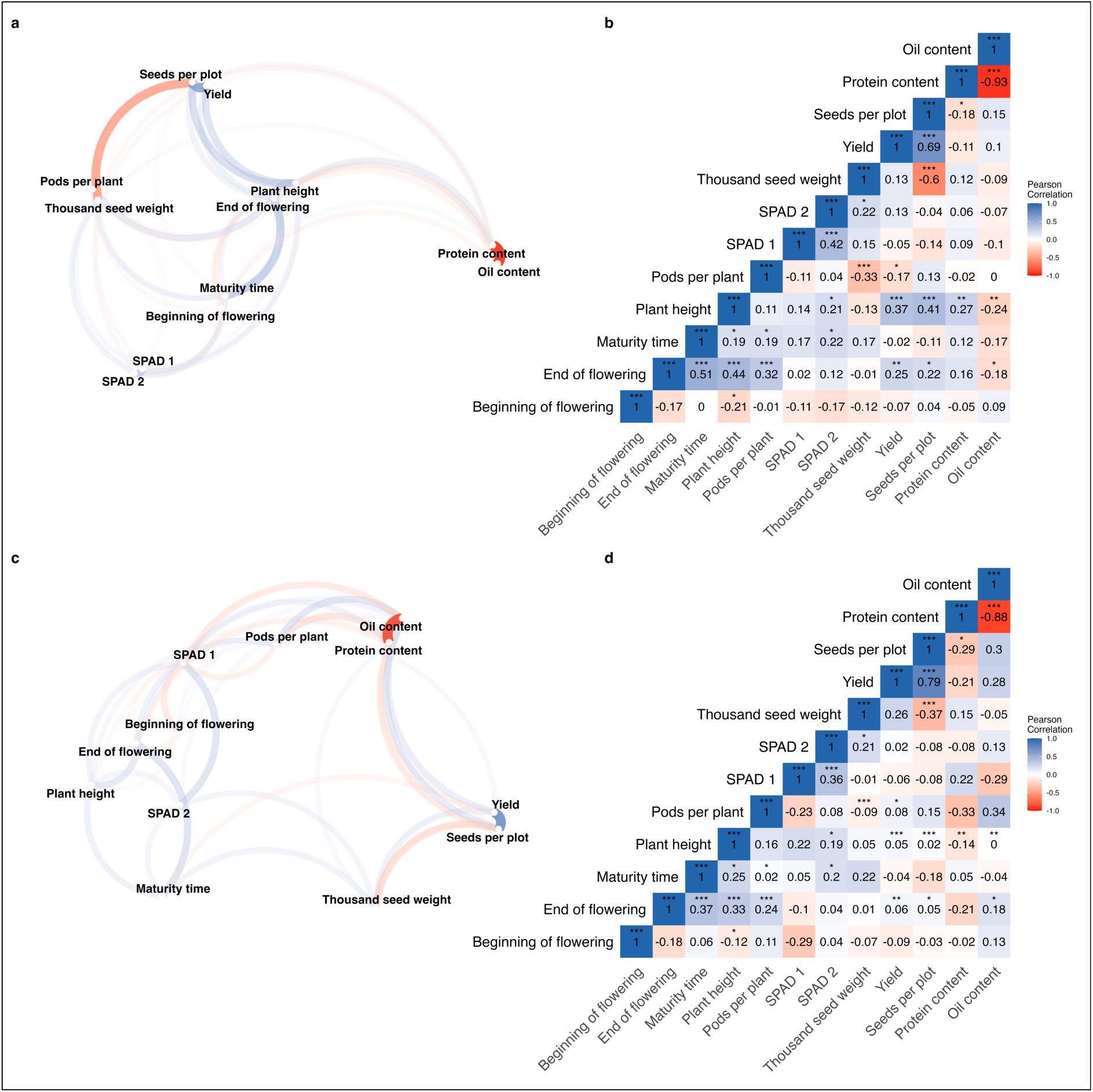
Correlation between the traits displayed as network plots and heatmaps. Correlations were calculated from the BLUEs. The stars indicating a significant correlation between the traits with a p-value of * less than 0.05, ** less than 0.01 or *** less than 0.001. a) Network plot of the correlations between the traits under control conditions. b) Heat map of the correlations between the traits under control conditions. c) Network plot of the correlations between the traits under drought conditions. d) Heatmap of the correlations between the traits under drought conditions.

Under drought conditions, the positive correlations of yield with plant height and the end of flowering are no longer present. Instead, yield showed a stronger correlation with thousand seed weight (*r* = 0.26). Furthermore, the negative correlation between yield and protein content became more pronounced (*r* = −0.21), which is mirrored by the moderate positive correlation between yield and oil content at *r* = 0.28. The negative correlation between protein and oil content remained strong but was slightly weaker than under control conditions (*r* = - 0.88). Oil content was also positively correlated with the number of pods per plant (*r* = 0.34) and negatively correlated with the first SPAD measurement (*r* = −0.29).

Fisher’s *Z* tests were used to compare trait correlations between control and drought conditions. After correction for multiple testing using Benjamini-Hochberg procedure, only correlations between plant height and the number of seeds per plot, and between plant height and protein content differed significantly between conditions (Table S3). In summary the analysis of trait correlations suggests that the relationships between plant height and other agronomic traits differ between drought and control conditions.

### Yield Stability in Drought Conditions

Stable yields under drought conditions is a key breeding objective for developing climate-resilient soybean varieties. However, in countries such as Germany, where drought stress does not occur every year, high yield potential under favorable conditions is equally important. We therefore compared yield retention under drought stress with yield performance under control conditions to identify breeding lines combining both desirable characteristics. The pronounced effect of the drought treatment on grain yield is illustrated in Figure 2. On average, genotypes experienced a yield reduction of 66.9%, with individual reductions ranging from 50.2 to 80.5 percent (Table S4). Genotypic variance for yield was lower under drought than under control conditions (Table 1). Given the reduced genotypic variance under drought conditions, genotypes with higher yield under control conditions generally exhibited greater relative yield losses. This relationship was supported by a high positive correlation between relative yield reduction and yield under control conditions (r = 0.49; Table S2).

The significant genotype-by-treatment interaction variance component for yield (Table S1) indicated that genotypes differed in their response to drought stress. A comparison of the top 20% of genotypes ranked by yield under control and drought conditions, respectively, revealed that some genotypes performed well under both conditions (Figure 5). This observation was further supported by the drought susceptibility index and the stress tolerance index (Table S4). However, genotypes performing well under both conditions did not form distinct clusters based on their genetic relationships (Figure 1b).

**Figure 5:**
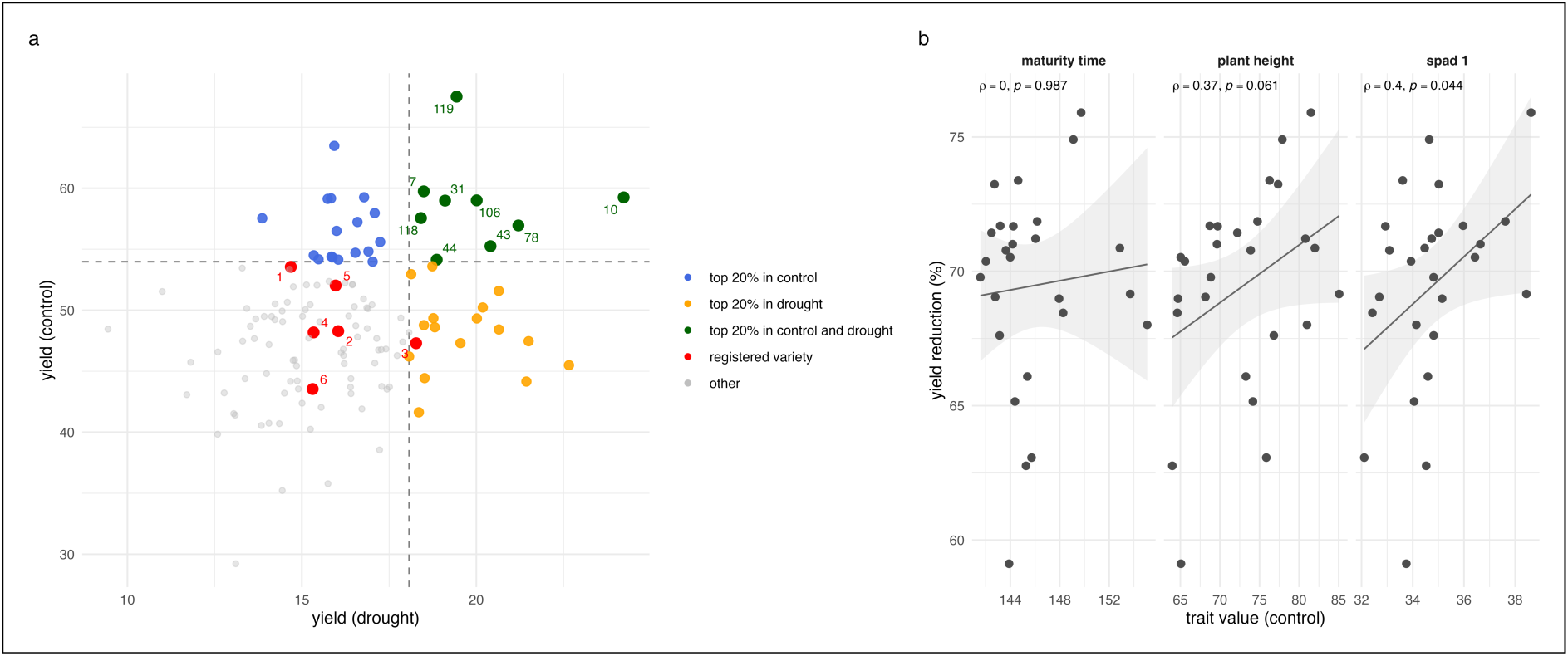
a) Scatter plot comparing yield in control and drought blue highlighted points indicate genotypes in the top 20% for yield in control conditions, orange highlighted points indicate genotypes in the top 20% for yield in drought conditions, green highlighted points indicate genotypes in the top 20% for yield both in control and drought conditions b) Correlation between the relative reduction of yield and the three traits maturity time, plant height and SPAD 1 in control conditions.

To identify traits associated with yield losses among high-yielding genotypes, we restricted the dataset to the top 20% of genotypes ranked by yield under control conditions (*n* = 26) and examined correlations between individual traits and relative yield reduction. The first SPAD measurement and plant height showed the strongest associations with relative yield loss in this subset (Figure 5). In contrast, no correlation was observed between maturity time and relative yield reduction, suggesting that drought escape through earlier maturity did not contribute to drought tolerance in the evaluated germplasm.

### GWAS Results

The analysis of the 130 genotypes identified a total of 589 significant loci using the local score approach (*ξ* = 2; Table S5) across the 12 recorded traits and two treatments. After accounting for overlaps among trait- and treatment-specific loci, 325 unique significant loci remained. The number of significant loci varied considerably among traits (Table S6) from 11 for yield (4 under control and 7 under drought conditions) to 115 for the first SPAD measurement (SPAD1;66 under control and under 49 drought conditions).

The distribution of significant loci across chromosomes was uneven, with a pronounced enrichment on chromosome 15 (Table S7). Chromosome 15 contained 241 significant loci (106 under control and 135 under drought conditions), approximately ∼80% of which could be consolidated into 28 unique genomic regions. Given this accumulation of significant loci and the broad association signals observed on chromosome 15 in the Manhattan plots (Figure 6, 7, S4 and S5), we further investigated the genetic variation along this chromosome. An analysis on runs of homozygosity (ROH) revealed extensive homozygous regions spanning large portions of chromosome 15 (Figure S6). The pattern observed on chromosome 15 differed markedly from that of the other chromosomes, with large chromosomal regions exhibiting alternating patterns of homozygosity across genotypes. This unusual genetic structure may explain the distinct GWAS association patterns observed on this chromosome.

**Figure 6:**
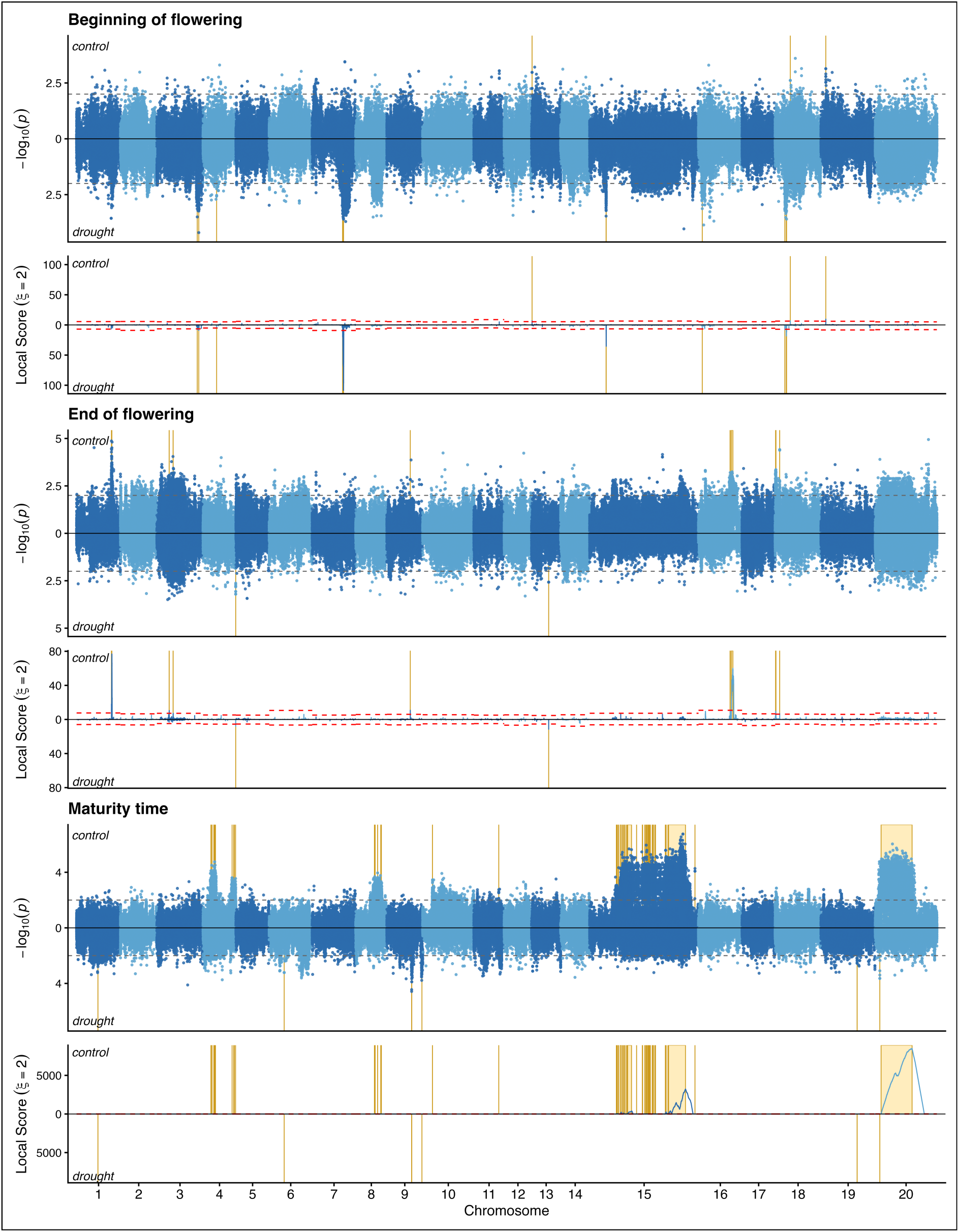
GWAS results for the traits beginning of flowering, end of flowering and maturity time. The upper panels display the Manhattan plots with the negative logarithm of the p-values of the GWAS conducted with Regenie. The bottom panels display the local score approach with a ξ value of 2. The dashed red line in the lower panels represent the chromosome specific significance threshold for a false discovery rate of 0.05. The orange rectangles represent significant loci. Each panel is separated into control and drought treatment as indicated by the labels.

**Figure 7:**
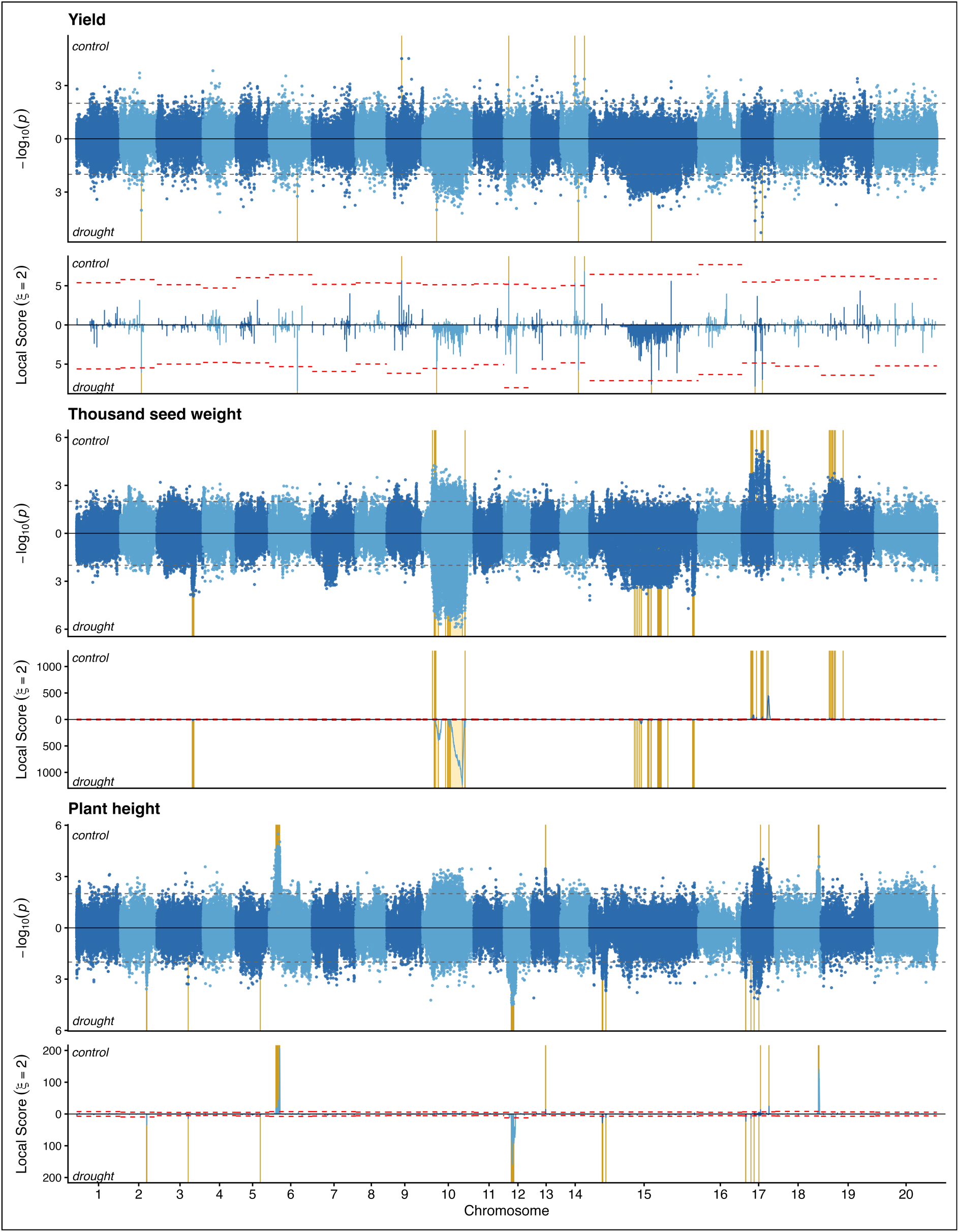
GWAS results for the traits yield, thousand seed weight and plant height. The upper panels display the Manhattan plots with the negative logarithm of the p-values of the GWAS conducted with Regenie. The bottom panels display the local score approach with a ξ value of 2. The dashed red line in the lower panels represent the chromosome specific significance threshold for a false discovery rate of 0.05. The orange rectangles represent significant loci. Each panel is separated into control and drought treatment as indicated by the labels.

To facilitate comparisons of GWAS results across treatments and traits and to reduce the number of individual association signals, particularly on chromosome 15, we consolidated significant GWAS hits into genomic regions based on linkage disequilibrium (LD). The LD decay analysis revealed that LD declined below *r*^2^ = 0.2 at 521.3kb (Figure S7). Based on the calculated distance, we merged significant loci for each trait into distinct regions for subsequent analyses, resulting in a total of 272 loci (Table S8). As expected, merging substantially reduced the number of loci per trait. The number of significant loci associated with the first SPAD measurement (SPAD1) decreased from 115 to 38 (27 under control and 11 drought conditions; Table 2).

**Table 2:** *Summary of the significant loci detected for all traits in the GWAS analysis* using the local score approach with a xi value of 2. The maximum explained variance by a locus for the trait is indicating the explained genotypic variation. Missing explained variance indicates traits with little genotypic variation for the trait.

| **Trait and condition** | **Loci** | **Chromosomes** | **Max variance explained (%)** |
|---|---|---|---|
| **Beginning of Flowering** |  |  |  |
| Control | 3 | 13, 18, 19 | - |
| Drought | 8 | 3, 4, 7, 15, 16, 18 | - |
| **End of Flowering** |  |  |  |
| Control | 7 | 1, 3, 9, 16, 18 | 8.5 |
| Drought | 2 | 4, 13 | 15.1 |
| **Maturity Time** |  |  |  |
| Control | 27 | 4, 8, 10, 11, 15, 20 | 17.9 |
| Drought | 6 | 1, 6, 9, 19, 20 | 11.9 |
| **Oil Content** |  |  |  |
| Control | 23 | 1, 7, 9, 11, 12, 15, 17, 18, 20 | 8.3 |
| Drought | 10 | 8, 9, 11, 13, 18, 19, 20 | 16.1 |
| **Plant Height** |  |  |  |
| Control | 6 | 6, 13, 17, 18 | 6.5 |
| Drought | 11 | 2, 3, 5, 12, 15, 17 | 7.6 |
| **Pods per Plant** |  |  |  |
| Control | 17 | 2, 3, 6, 15, 16, 18 | - |
| Drought | 7 | 1, 9, 13, 15 | - |
| **Protein Content** |  |  |  |
| Control | 16 | 1, 4, 8, 9, 12, 15, 16, 18, 19, 20 | 11.3 |
| Drought | 8 | 3, 9, 13, 14, 19 | 6.1 |
| **Seeds per Plot** |  |  |  |
| Control | 5 | 3, 6, 8, 9, 18 | 7.1 |
| Drought | 10 | 6, 7, 10, 15, 20 | - |
| **Spad 1** |  |  |  |
| Control | 27 | 1, 3, 4, 11, 13, 14, 15, 18, 20 | 15.1 |
| Drought | 11 | 3, 15 | 10.6 |
| **Spad 2** |  |  |  |
| Control | 13 | 3, 9, 10, 17, 18, 19 | - |
| Drought | 13 | 9, 10, 13, 15, 18, 19, 20 | 42.6 |
| **Thousand Seed Weight** |  |  |  |
| Control | 15 | 10, 17, 19 | 5.1 |
| Drought | 16 | 3, 10, 15 | 13.4 |
| **Yield** |  |  |  |
| Control | 4 | 9, 12, 14 | 21.1 |
| Drought | 7 | 2, 6, 10, 14, 15, 17 | - |

### Overlap of Associated Genomic Regions between Traits and Conditions

Significant loci were identified for all traits under both conditions. However, overlap between loci identified under control and drought conditions was generally limited (Figure S8). The greatest overlap was observed for SPAD1, with seven shared loci. Notably, SPAD1 was measured at the beginning of the drought treatment. The only other two traits with overlapping loci between conditions were thousand seed weight (two shared loci) and oil content (one shared locus). Both traits exhibited high heritabilities under control (approximately 0.9) and drought conditions (approximately 0.7). The limited overlap between conditions contrasted with expectations based on the high genetic correlations observed for the same traits across treatments (Table S9, Figure S9).

Consistent with the similar patterns of genetic correlations among traits under control (Table S10) and drought conditions (Table S11), the overall extent of locus overlap among different traits was comparable between combinations, although the specific trait combinations sharing loci differed (Figure S8). One consistent pattern was the overlap between protein and oil content, with four shared loci under control conditions and three under drought conditions. These traits also exhibited strong negative genetic correlations under both conditions (−0.94 under control and −0.89 under drought conditions). Under drought conditions, most overlapping loci were shared between SPAD1, SPAD2, thousand seed weight, the number of seeds per plot, and the number of pods per plant. All these overlapping loci were located on chromosome 15, which was characterized by the previously described runs of homozygosity. The resulting broad association regions complicate the interpretation of locus overlap on this chromosome.

The phenotypic correlation between yield and plant height decreased from 0.37 under control conditions to 0.05 under drought conditions. This change was accompanied by a shift in the genetic correlation from positive under control conditions (0.41) to negative under drought conditions (−0.36). Based on these relationships, we expected to identify overlapping loci between the two traits. However, no overlapping loci were detected although significant loci for both traits were identified on chromosomes 2, 12 and 17 (Table 2). A comparison of locus effect sizes under drought conditions revealed antagonistic effects in some cases. LD096 and LD097 (Table S8), both significantly associated with plant height under drought conditions, showed effects consistent with reduced plant height and increased yield. For the remaining loci, either an effect was observed for only one of the two traits or the effects on both traits were in the same direction (Figure S10). In contrast, under control conditions, the effects of loci associated with both traits were concordant, with allelic effects on plant height and yield consistently occurring in the same direction (Figure S11).

### Candidate Genes in Significantly Associated Genomic Regions

To further investigate the genetic basis of the observed trait associations, particularly the contrasting effects on yield and plant height under drought conditions, we identified candidate genes located within the significant LD-based genomic regions. In total, 3,204 genes overlapped these regions. Of these, 727 had unknown functions, while 2,452 were functionally annotated but showed no clear association with the investigated traits or abiotic stress responses. For 25 genes, we identified plausible functional links to at least one of the investigated traits or abiotic stress responses (Table 3). Seven of these genes were associated with abiotic stress responses, while 18 were linked to one more of the investigated traits. The candidate genes associated with drought stress were located in genomic regions associated with a range of traits and included genes encoding hydroxyproline-rich glycoproteins, peroxidase superfamily proteins, trehalose-6-phosphate synthases, and heat shock proteins. On chromosome 15, several candidate genes involved in senescence and photosynthesis were identified. In addition, two clusters of genes potentially associated with oil content were identified on chromosomes 7 and 11. Of particular interest was a gene encoding the auxin-responsive GH3 protein located on chromosome 12 within the drought-associated locus LD096. This locus was previously identified as exhibiting antagonistic allelic effects on plant height and yield under drought conditions, with allelic effects consistent with reduced plant height and increased yield. The presence of an auxin-responsive gene within this region suggests a potential functional link between auxin signaling and the contrasting effects on these two traits.

**Table 3:** Identified candidate genes for the discovered loci.

| **Gene ID** | **Chromosome** | **Start** | **End** | **Match** | **Trait(s)** | **Arabidopsis ortholog** | **Predicted function (Arabidopsis ortholog)** |
|---|---|---|---|---|---|---|---|
| Glyma.02G215100 | 2 | 41,949,741 | 41,955,446 | stress | plant height drought |  | hydroxyproline-rich glycoprotein family protein |
| Glyma.15G259500 | 15 | 51,192,939 | 51,196,027 | stress | thousand seed weight drought |  | Peroxidase superfamily protein |
| Glyma.09G079600 | 9 | 9,065,978 | 9,070,760 | stress | pods per plant drought |  | hydroxyproline-rich glycoprotein family protein |
| Glyma.15G210100 | 15 | 33,102,184 | 33,136,902 | stress | pods per plant drought; spad 1 control; spad 2 drought | ATTPS1,TPS1 | trehalose-6-phosphate synthase |
| Glyma.13G000500 | 13 | 250,100 | 251,058 | stress | oil content drought |  | Late embryogenesis abundant (LEA) hydroxyproline-rich glycoprotein family |
| Glyma.10G083800 | 10 | 10,180,954 | 10,186,555 | stress | thousand seed weight drought |  | DNAJ heat shock N-terminal domain-containing protein |
| Glyma.10G117100 | 10 | 29,272,506 | 29,283,625 | stress | thousand seed weight drought | FSD2 | Fe superoxide dismutase 2 |
| Glyma.10G080301 | 10 | 9,128,074 | 9,129,072 | trait | maturity time control; thousand seed weight control |  | Late embryogenesis abundant (LEA) hydroxyproline-rich glycoprotein family |
| Glyma.04G247600 | 4 | 50,301,708 | 50,309,646 | trait | maturity time control; protein content control | ILL6 | IAA-leucine resistant (ILR)-like gene 6 |
| Glyma.18G243500 | 18 | 53,436,087 | 53,441,139 | trait | spad 1 control | BCCP,BCCP-1,BCCP1,CAC1,CAC1-A,CAC1A | chloroplastic acetylcoenzyme A carboxylase 1 |
| Glyma.11G209681 | 11 | 35,272,638 | 35,275,670 | trait | oil content control | AAE12 | acyl activating enzyme 12 |
| Glyma.06G164900 | 6 | 13,626,690 | 13,632,154 | trait | plant height control | ARF1-BP,ARF2,HSS,ORE14 | auxin response factor 2 |
| Glyma.15G166500 | 15 | 14,464,073 | 14,467,850 | trait | pods per plant control; spad 1 control | CIA2 | chloroplast import apparatus 2 |
| Glyma.07G114200 | 7 | 11,783,923 | 11,793,730 | trait | oil content control | CER1 | Fatty acid hydroxylase superfamily |
| Glyma.11G202100 | 11 | 33,480,080 | 33,485,012 | trait | oil content control |  | TRAM, LAG1 and CLN8 (TLC) lipid-sensing domain containing protein |
| Glyma.12G108900 | 12 | 10,068,679 | 10,073,813 | trait | plant height drought | DFL2,GH3-10 | Auxin-responsive GH3 family protein |
| Glyma.15G181500 | 15 | 17,648,942 | 17,681,199 | trait | oil content control; pods per plant drought | ATKAS2,FAB1,KAS2 | fatty acid biosynthesis 1 |
| Glyma.17G204000 | 17 | 32,744,946 | 32,791,305 | trait | thousand seed weight control | emb2410 | embryo defective 2410 |
| Glyma.07G115200 | 7 | 12,299,189 | 12,305,872 | trait | oil content control | AtPLAIVA,PLA IVA,PLP1 | Acyl transferase/acyl hydrolase/lysophospholipase superfamily protein |
| Glyma.07G115400 | 7 | 12,322,757 | 12,327,421 | trait | oil content control | AtPLAIVA,PLA IVA,PLP1 | Acyl transferase/acyl hydrolase/lysophospholipase superfamily protein |
| Glyma.07G115500 | 7 | 12,338,245 | 12,343,805 | trait | oil content control | AtPLAIVA,PLA IVA,PLP1 | Acyl transferase/acyl hydrolase/lysophospholipase superfamily protein |
| Glyma.15G225000 | 15 | 42,078,641 | 42,079,744 | trait | maturity time control; pods per plant drought; spad 2 drought | SAG12 | senescence-associated gene 12 |
| Glyma.07G116200 | 7 | 12,507,214 | 12,508,362 | trait | oil content control | LACS2,LRD2 | long-chain acyl-CoA synthetase 2 |
| Glyma.15G240600 | 15 | 47,632,779 | 47,636,633 | trait | maturity time control | ATSRG1,SRG1 | senescence-related gene 1 |
| Glyma.07G121500 | 7 | 13,989,840 | 14,008,910 | trait | oil content control | CER1 | Fatty acid hydroxylase superfamily |

## Discussion

### Drought Tolerance and Trait Interactions

The substantial reduction in yield (66.9%) observed in our study is consistent with previously reported yield losses in soybean under drought stress. The drought treatment imposed in our experiment was severe and specifically timed to affect the reproductive stage, during which soybean is particularly susceptible to water limitation (Nogueira & Nagai, 1988). Yield losses of up to 80% have been reported when drought occurs during this stage (Guimarães-Dias et al., 2012). Although genotypic variance for yield was low under drought conditions, the genotype-by-treatment interaction for yield indicated that genotypes differed in their responses to drought stress. This variation was also evident among the highest-yielding genotypes under control conditions (top 20%), some of which also ranked among the highest yielding genotypes under drought conditions (top 20%). Among genotypes with high yield under control conditions, the positive correlation between plant height and relative yield reduction suggests the taller plants tended to experience greater proportional yield losses under drought stress. Similar relationships have been reported in previous studies. For example, (Giordani et al., 2019) observed a negative correlation between plant height and yield under drought conditions. Although we did not observe such a negative correlation, the positive correlation between plant height and yield decreased substantially from 0.37 under control to 0.05 under drought conditions. Furthermore, Jumrani and Bhatia (2019) reported a strong correlation between yield under drought and the shoot-to-root biomass ration. Together, these finding suggest that drought tolerance and yield retention in soybean are influenced by multiple interactions among plant architecture, biomass allocation, and physiological responses to water limitation, rather than by plant height alone.

In the germplasm evaluated in this study, we observed no significant correlation between yield and maturity time under either the control or drought conditions, suggesting that drought escape through earlier maturity may not be an effective breeding strategy for this material. This finding was expected given the narrow genetic basis of the breeding material, especially with respect to maturity time. Soybean cultivation in Germany requires early maturing varieties (Kurasch et al., 2017), and the genotypes evaluated in this study were already selected for early maturity. Furthermore, the relatively short growing season for soybean in Germany offers limited opportunities for further adjustments to crop phenology.

An unexpected finding was the increase in oil content under drought conditions, accompanied by a decrease in protein content. Previous studies have frequently reported the opposite response (Dornbos & Mullen, 1992; Miransari, 2016). However, increases in oil content have also been documented (Bellaloui et al., 2015; Carrera et al., 2009; Šarčević et al., 2022), with the magnitude and direction of the response depending strongly on the genotype (Bellaloui et al., 2015). The decrease in protein concentration might be caused by reduced nitrogen fixation rates of the rhizobia in drought conditions, as nitrogen fixation of rhizobia drops off before plant photosynthesis is severely limited (Serraj et al., 1999).

Oil and protein content were strongly negatively correlated under both control and drought conditions (−0.93 and −0.88, respectively), consistent with the well-established inverse relationship between these traits (Braun et al., 2026). Similarly, the negative correlation between yield and protein content, and the positive correlation between yield and oil content have been reported previously (Hwang et al., 2014; Shi et al., 2025; Yu et al., 2025). Interestingly, both relationships became more pronounced under drought conditions. The correlation between yield changed from *r*=-0.11 in control conditions to *r*=-0.21 in drought conditions, whereas the correlation between yield and oil content increased from 0.21 to 0.28. The strong correlations between yield and seed composition traits in drought conditions suggest an advantage of genotypes with high oil content over genotypes with high protein content under drought conditions. However, this relationship may have been influenced by the composition of the evaluated breeding material, which had been selected primarily for high protein content.

### Genetic Architecture of the Evaluated Traits Under Control Conditions

All traits evaluated in this study have been extensively investigated in previous research, allowing us to compare the loci identified under control conditions with previously reported quantitative trait loci (QTL). For both the beginning and end of flowering, we observed limited overlap with previously identified loci. LD016 is an exception, associated with the end of flowering, which is located on chromosome 16 between positions 29,747,633 and 30,280,990, near the soybean E9 locus. The E9 locus has been identified in several previous GWAS studies of flowering-related traits (Mao et al., 2017; Raghuvanshi et al., 2025). We did not detect associations with other commonly reported flowering loci, such as E1 on chromosome 6 (Copley et al., 2018; Kim et al., 2020; Yan et al., 2021) or E2 on chromosome 10 (Escamilla et al., 2024; Raghuvanshi et al., 2025). For maturity time, we observed some overlap with previously reported QTL. In particular, LD026 and LD027 on chromosome 4 located near position 50 Mb, were consistent with recent findings (Sileshi et al., 2026), while LD046 overlapped a QTL reported by (Ravelombola et al., 2021). The majority of loci associated with maturity time in our study have not been previously reported. Although the limited overlap with well-characterized loci for these three developmental traits may appear unexpected, it is consistent with the limited genetic diversity of the evaluated breeding material. This limitation is particularly pronounced for development traits, as soybean cultivation in Germany requires early maturing varieties adapted to the relatively short growing season. Given that the genetic architecture of these traits can vary among populations, the limited genetic diversity of our breeding population reduced our ability to detect associations with previously identified loci.

The limited overlap with previously reported QTL was also observed for the remaining traits, notable exceptions to this were: For plant height, LD087 and LD088 on chromosome 6, as well as LD089 on chromosome 13, were located near previously reported QTL (Ravelombola et al., 2021). LD234 on chromosome 17, associated with thousand-seed weight, overlapped with a previously identified QTL (Ravelombola et al., 2021). For protein content, LD134 on chromosome 9 and LD135 on chromosome 12 were located near previously reported QTL (Hwang et al., 2014). In addition, LD143 on chromosome 20 overlapped a region associated with oil content (LD076). Chromosome 20 has previously been identified as a major contributor to the negative correlation between protein and oil content in soybean (Braun et al., 2026). For oil content, LD056 on chromosome 7 did not directly overlap previously reported QTL, although associations have been identified approximately 3 Mb downstream of this region (Hwang et al., 2014).

The contrasting genetic architectures of protein and oil content provide an opportunity. The evaluated breeding material had been selected primarily for high protein content, with oil content representing a secondary breeding target. Accordingly, we identified several loci specifically associated with oil content. Of particular interest were LD056 on chromosome 7, spanning approximately 3 Mb, and LD058 and LD059 on chromosome 11, which contained clusters of candidate genes potentially involved in oil metabolism. These regions may represent promising targets for improving oil content without compromising protein content. Further research is required to determine whether the effects of the oil content specific loci are independent of protein content.

### Genetic Architecture of the Drought-Dependent Trait Responses

One of the main objectives of this study was to investigate the genetic architecture underlying drought responses across a broad range of traits. Identifying genomic regions associated with treatment-specific responses could support breeding efforts by enabling the development of genetic markers for selection under drought conditions. For such markers to be useful, it is important to identify genetic associations that differ between control and drought conditions and to understand the relationships among the affected traits. Our GWAS analysis revealed treatment-specific associations that may provide a basis for marker development. From a breeding perspective, the object should be to combine high yield potential under favorable conditions with the ability to maintain yield under drought stress.

One of the most notable findings of our study was the contrasting relationship between plant height and yield under control and drought conditions. While taller plants tended to produce higher yields under favorable conditions, they also exhibited greater relative yield losses under drought stress. In contrast, genotypes combining high yield potential with moderate plant height tended to retain a greater proportion of their yield under drought conditions. The loci LD096 and LD097 on chromosome 12 (Table S8) were associated with reduce plant height under drought conditions, whereas not significant associations with plant height were detected under these loci under control conditions. To our knowledge, these genomic regions have not previously been reported to be associated with plant height responses to drought stress in soybean.

At these genomic regions, we identified an auxin responsive GH3 family protein as a potential candidate gene. The role of auxin in regulating plant growth and development is well established, and GH3 proteins were first characterized in soybean in the 1980s (Hagen et al., 1984). In *Arabidopsis thaliana,* overexpression of GH3 genes has been shown to reduce plant height and lateral root development (Nakazawa et al., 2001). Similar effects have been reported for DFL2 gene, an auxin-responsive GH3 gene to which our identified candidate gene is orthologous (Takase et al., 2003). Further evidence for a potential role of GH3 genes in drought responses comes from studies in rice. The GH3.13 gene TLD1 was shown to be repressed under normal conditions but induced by drought stress (S.-W. Zhang et al., 2009). Its expression resulted in changes in plant architecture, including reduced plant height, and was associated with enhanced drought tolerance. In legumes, numerous GH3 family members have been identified, particularly in soybean, where repeated whole-genome duplication events have contributed to the expansion of this gene family. These genes exhibit differential expression across tissues, developmental stages, and abiotic stress conditions (Singh et al., 2014). For the specific candidate gene identified in our study, Glyma.12G108900 no direct association with plant height or drought tolerance in soybean has been reported to date. However, tissue-specific expression analyses have revealed elevated expression in elongation zones near the apical shoot apex, suggesting a potential role in regulating plant growth and architecture. Together with the previously reported functions of GH3 genes in other plant species, these findings support Glyma.12G108900 as a promising candidate for further investigation of drought-dependent plant height regulation in soybean.

Although we identified several candidate genes with putative functions related to drought responses, the polygenic nature of drought complicates the identification of individual causal genes and the elucidation of the underlying molecular mechanisms. Several associated loci explained substantial proportions of the estimated genetic variance (Tables 2 and S8). However, given the limited population size in our study, these estimates are inflated by the Beavis effect, also known as the winner’s curse, which can lead to overestimation of QTL effects in small mapping populations (Xu, 2003). We therefore refrained from placing further emphasis on the estimated effect sizes and instead focused on the identification of candidate genomic regions and their potential biological relevance.

### Implications for Soybean Breeding

The implication that current German breeding material already contains variation in its response to drought stress is a key takeaway from this study. Among genotypes exhibiting high yield under control conditions, responses to drought varied considerably. This suggest that improvements in drought tolerance may be achievable through selection within existing breeding populations, without necessarily requiring the introduction of additional genetic resources. Although the correlations between the evaluated traits and yield under drought conditions did not reveal clear selection targets, plant height emerged as a potentially promising trait. Consistent with previous findings, taller plants tended to exhibit greater relative yield losses under drought stress. Thus, selecting for high yield potential while avoiding excessive plant height may represent a promising breeding strategy for improving yield stability under drought conditions.

The identification of genetic associations across multiple traits under both control and drought conditions provides a potential basis for developing molecular markers for trait- and environment-specific selection. The absence of associations with several well-characterized loci may reflect the restricted genetic diversity of the evaluated breeding material. Further investigations are needed to determine whether the alleles currently present at these loci are favorable or whether the introgression of additional genetic variation could improve agronomic performance and drought tolerance.

### Limitations and Outlook

Several limitations of this study should be considered. The phenotypic traits measured were insufficient to fully explain the mechanisms underlying yield retention under drought stress. While the examination of root characteristics is difficult in large field experiments and for that reason often too unpractical, further measurements of plant architecture, as well data on the canopy of the plants could have improved the understanding of yield retention under drought. Moreover, the limited capacity of rain-out shelters restricted the population size and, consequently, the statistical power of the GWAS.

Future work could use these findings in multiple ways. Evaluating a subset of high performing genotypes under control conditions with varying yield retention rates under drought conditions could allow to understand the actual differences between these genotypes. Such experiments would be best conducted in controlled greenhouse settings and should focus on root traits, shoot to root ratios and plant architecture. Finally investigating and functionally verifying the identified loci and candidate genes such as the drought-specific plant height reducing locus on chromosome 12 could improve our understanding of the genetic mechanisms contributing to yield retention under drought stress in soybean.

## Declarations

### Funding

This paper was written as part of the project “Sensoja - Sensor-assisted breeding of high-performance soybean varieties with increased tolerance to abiotic stresses” (FKZ 2820EPS006). The project is supported by funds of the German Federal Ministry of Agriculture, Food and Regional Identity (BMLEH) based on a decision of the Parliament of the Federal Republic of Germany via the Federal Office for Agriculture and Food (BLE) under the Protein Crop Strategy.

### Conflicts of Interest

The authors declare no conflicts of interest.

### Author Contribution

**Clemens Hacke:** data analysis, data curation, visualization, writing – original draft, writing – review and editing, providing genotypic data, literature research. **Volker Hahn:** writing – review and editing, funding acquisition. **Christiane Balko:** providing phenotypic data, funding acquisition, writing – review and editing. **Karl Schmid:** writing – review and editing, providing genotypic data, funding acquisition.

### Data Availability

The data underlying this study is available at https://doi.org/10.5281/zenodo.24282219.

## Notes

https://doi.org/10.5281/zenodo.24282219

### Competing Interest Statement

The authors have declared no competing interest.

### Summary of Updates

This version of the manuscript ware revised to ensure high quality of the included figures. The original version was compressed resulting in poor image quality.

