## Supplementary material for "Drought Stress Reveals Variation in Agronomic Performance and Seed Composition among German Soybean Breeding Lines"

***Tables***

Supplementary table 1: variance components and heritability’s estimated from the complete model across treatments

|  | | h^2^ | $\sigma_{g}^{2}$ | | $\sigma_{t}^{2}$ | | $\sigma_{y}^{2}$ | | $\sigma_{gt}^{2}$ | | $\sigma_{gy}^{2}$ | | $\sigma_{ty}^{2}$ | | $\sigma_{gty}^{2}$ | | | $\sigma_{e}^{2}2023$ | $\sigma_{e}^{2}2024$ | |
| --- | --- | --- | --- | --- | --- | --- | --- | --- | --- | --- | --- | --- | --- | --- | --- | --- | --- | --- | --- | --- |
| Beginning of flowering | 0.20 | | | 0.52* | | 0.56^**^ | | 7.48 | | 0.00^**^ | | 2.69 | | 0.23 | | 0.11^*^ | 9.15 | | | 2.28 |
| End of flowering | 0.45 | | | 3.21^***^ | | 6.54^***^ | | 69.02^***^ | | 0.25^***^ | | 3.87^***^ | | 11.61 | | 1.22^***^ | 19.42 | | | 7.94 |
| Maturity time | 0.70 | | | 6.34 | | 90.88^***^ | | 8.87^**^ | | 0.00^**^ | | 0.00** | | 1.44 | | 2.80 | 14.48 | | | 16.45 |
| Plant height | 0.66 | | | 12.94 | | 155.61 | | 4.45 | | 1.89 | | 0.00 | | 0.00 | | 0.00 | 50.23 | | | 38.63 |
| Pods per plant | 0.31 | | | 0.01^*^ | | 0.23^**^ | | 0.02 | | 0.00 | | 0.01^***^ | | 0.00 | | 0.00 | 1.00 | | | 1.00 |
| SPAD 1 | 0.27 | | | 0.48 | | 4.39^**^ | | 4.74 | | 0.64 | | 0.83 | | 0.17 | | 0.00^*^ | 3.35 | | | 5.46 |
| SPAD 2 | 0.00 | | | 0.00^***^ | | 0.00^***^ | | 0.00^***^ | | 0.68^***^ | | 1.61^***^ | | 16.14 | | 0.00^***^ | 3.92 | | | 14.83 |
| Thousand seed weight | 0.86 | | | 268.21 | | 1040.00 | | 399.48 | | 28.93 | | 10.68 | | 0.00 | | 15.31 | 237.03 | | | 107.15 |
| Yield (dt/ha) | 0.07 | | | 0.82^***^ | | 510.33^***^ | | 0.00^***^ | | 3.74^***^ | | 6.30^***^ | | 15.84 | | 3.58^***^ | 38.50 | | | 40.34 |
| Seeds per plot | 0.23 | | | 12345.60^***^ | | 1037983.69^***^ | | 0.04^***^ | | 27166.27^***^ | | 21118.12^***^ | | 21316.41 | | 5438.29^***^ | 129105.98 | | | 109189.68 |
| Protein content | 0.79 | | | 2.19 | | 17.36^***^ | | 0.00^***^ | | 0.43 | | 0.23** | | 0.13 | | 0.13^***^ | 1.74 | | | 1.73 |
| Oil content | 0.83 | | | 0.85 | | 3.30^*^ | | 1.71 | | 0.11 | | 0.11 | | 0.01 | | 0.02 | 0.42 | | | 0.54 |

Supplementary table 2: Wald test statistics for the complete model

| **Df** | **Sum_of_Sq** | **Wald_stat** | **Pr** | **Effect** | **Trait** |
| --- | --- | --- | --- | --- | --- |
| 131 | 143.10 | 143.10 | 2.22e-01 | Genotyp | Beginning of flowering |
| 1 | 5.59 | 5.59 | 1.81e-02 | Treatment | Beginning of flowering |
| 131 | 111.21 | 111.21 | 8.94e-01 | Genotyp:Treatment | Beginning of flowering |
| 131 | 214.71 | 214.71 | 5.50e-06 | Genotyp | End of flowering |
| 1 | 2.12 | 2.12 | 1.45e-01 | Treatment | End of flowering |
| 131 | 148.57 | 148.57 | 1.40e-01 | Genotyp:Treatment | End of flowering |
| 131 | 386.67 | 386.67 | 0.00e+00 | Genotyp | Maturity time |
| 1 | 120.56 | 120.56 | 0.00e+00 | Treatment | Maturity time |
| 131 | 84.00 | 84.00 | 1.00e+00 | Genotyp:Treatment | Maturity time |
| 131 | 448.53 | 448.53 | 0.00e+00 | Genotyp | Plant height |
| 1 | 1,870.89 | 1,870.89 | 0.00e+00 | Treatment | Plant height |
| 131 | 152.74 | 152.74 | 9.41e-02 | Genotyp:Treatment | Plant height |
| 131 | 196.72 | 196.72 | 1.79e-04 | Genotyp | Pods per plant |
| 1 | 291.66 | 291.66 | 0.00e+00 | Treatment | Pods per plant |
| 131 | 197.50 | 197.50 | 1.55e-04 | Genotyp:Treatment | Pods per plant |
| 131 | 255.09 | 255.09 | 5.17e-10 | Genotyp | SPAD 1 |
| 1 | 50.42 | 50.42 | 1.24e-12 | Treatment | SPAD 1 |
| 131 | 212.24 | 212.24 | 9.11e-06 | Genotyp:Treatment | SPAD 1 |
| 131 | 103.23 | 103.23 | 9.65e-01 | Genotyp | SPAD 2 |
| 1 | 0.31 | 0.31 | 5.77e-01 | Treatment | SPAD 2 |
| 131 | 208.63 | 208.63 | 1.88e-05 | Genotyp:Treatment | SPAD 2 |
| 131 | 1,446.57 | 1,446.57 | 0.00e+00 | Genotyp | Thousand seed weight |
| 1 | 2,687.93 | 2,687.93 | 0.00e+00 | Treatment | Thousand seed weight |
| 131 | 192.06 | 192.06 | 4.08e-04 | Genotyp:Treatment | Thousand seed weight |
| 131 | 168.26 | 168.26 | 1.56e-02 | Genotyp | Yield (dt/ha) |
| 1 | 64.12 | 64.12 | 1.22e-15 | Treatment | Yield (dt/ha) |
| 131 | 177.99 | 177.99 | 3.97e-03 | Genotyp:Treatment | Yield (dt/ha) |
| 131 | 253.93 | 253.93 | 6.92e-10 | Genotyp | Seeds per plot |
| 1 | 96.00 | 96.00 | 0.00e+00 | Treatment | Seeds per plot |
| 131 | 238.84 | 238.84 | 2.67e-08 | Genotyp:Treatment | Seeds per plot |
| 131 | 973.23 | 973.23 | 0.00e+00 | Genotyp | Protein content |
| 1 | 258.57 | 258.57 | 0.00e+00 | Treatment | Protein content |
| 131 | 242.08 | 242.08 | 1.24e-08 | Genotyp:Treatment | Protein content |
| 131 | 1,102.02 | 1,102.02 | 0.00e+00 | Genotyp | Oil content |
| 1 | 397.41 | 397.41 | 0.00e+00 | Treatment | Oil content |
| 131 | 235.61 | 235.61 | 5.68e-08 | Genotyp:Treatment | Oil content |

Supplementary table 3: Fisher’s Z comparison of the correlations between scored traits in the JKI drought trial in control and drought conditions. Adjusted p values were calculated using a Benjamini Hochberg correction and significant differences are indicated with a * after the P ADJ column.

| **Trait 1** | **Trait 2** | **r Control** | **r Drought** | **z** | **p** | **p adj** |  |
| --- | --- | --- | --- | --- | --- | --- | --- |
| Beginning of flowering | End of flowering | -0.171 | -0.183 | 0.104 | 9.17e-01 | 9.17e-01 |  |
| Beginning of flowering | Maturity time | 0.001 | 0.061 | -0.483 | 6.29e-01 | 8.61e-01 |  |
| Beginning of flowering | Plant height | -0.206 | -0.117 | -0.736 | 4.62e-01 | 7.84e-01 |  |
| Beginning of flowering | Pods per plant | -0.005 | 0.109 | -0.925 | 3.55e-01 | 6.70e-01 |  |
| Beginning of flowering | SPAD 1 | -0.115 | -0.286 | 1.437 | 1.51e-01 | 4.98e-01 |  |
| Beginning of flowering | SPAD 2 | -0.171 | 0.039 | -1.696 | 8.98e-02 | 4.27e-01 |  |
| Beginning of flowering | Thousand seed weight | -0.123 | -0.066 | -0.463 | 6.43e-01 | 8.61e-01 |  |
| Beginning of flowering | Yield | -0.073 | -0.091 | 0.139 | 8.89e-01 | 9.15e-01 |  |
| Beginning of flowering | Seeds per plot | 0.037 | -0.031 | 0.545 | 5.86e-01 | 8.61e-01 |  |
| Beginning of flowering | Protein concentration | -0.047 | -0.017 | -0.245 | 8.07e-01 | 9.15e-01 |  |
| Beginning of flowering | Oil concentration | 0.087 | 0.125 | -0.311 | 7.56e-01 | 9.14e-01 |  |
| End of flowering | Maturity time | 0.506 | 0.371 | 1.349 | 1.77e-01 | 4.98e-01 |  |
| End of flowering | Plant height | 0.440 | 0.328 | 1.055 | 2.91e-01 | 6.63e-01 |  |
| End of flowering | Pods per plant | 0.324 | 0.240 | 0.733 | 4.63e-01 | 7.84e-01 |  |
| End of flowering | SPAD 1 | 0.017 | -0.101 | 0.946 | 3.44e-01 | 6.68e-01 |  |
| End of flowering | SPAD 2 | 0.116 | 0.042 | 0.599 | 5.49e-01 | 8.61e-01 |  |
| End of flowering | Thousand seed weight | -0.014 | 0.007 | -0.169 | 8.66e-01 | 9.15e-01 |  |
| End of flowering | Yield | 0.248 | 0.058 | 1.569 | 1.17e-01 | 4.53e-01 |  |
| End of flowering | Seeds per plot | 0.221 | 0.052 | 1.384 | 1.66e-01 | 4.98e-01 |  |
| End of flowering | Protein concentration | 0.162 | -0.212 | 3.037 | 2.40e-03 | 5.28e-02 |  |
| End of flowering | Oil concentration | -0.181 | 0.178 | -2.914 | 3.60e-03 | 5.81e-02 |  |
| Maturity time | Plant height | 0.193 | 0.246 | -0.447 | 6.55e-01 | 8.61e-01 |  |
| Maturity time | Pods per plant | 0.193 | 0.025 | 1.375 | 1.69e-01 | 4.98e-01 |  |
| Maturity time | SPAD 1 | 0.169 | 0.050 | 0.966 | 3.34e-01 | 6.68e-01 |  |
| Maturity time | SPAD 2 | 0.217 | 0.197 | 0.172 | 8.63e-01 | 9.15e-01 |  |
| Maturity time | Thousand seed weight | 0.166 | 0.224 | -0.489 | 6.25e-01 | 8.61e-01 |  |
| Maturity time | Yield | -0.018 | -0.036 | 0.150 | 8.81e-01 | 9.15e-01 |  |
| Maturity time | Seeds per plot | -0.113 | -0.176 | 0.513 | 6.08e-01 | 8.61e-01 |  |
| Maturity time | Protein concentration | 0.119 | 0.048 | 0.574 | 5.66e-01 | 8.61e-01 |  |
| Maturity time | Oil concentration | -0.165 | -0.042 | -0.999 | 3.18e-01 | 6.68e-01 |  |
| Plant height | Pods per plant | 0.110 | 0.163 | -0.432 | 6.65e-01 | 8.61e-01 |  |
| Plant height | SPAD 1 | 0.139 | 0.220 | -0.674 | 5.00e-01 | 8.25e-01 |  |
| Plant height | SPAD 2 | 0.212 | 0.193 | 0.159 | 8.74e-01 | 9.15e-01 |  |
| Plant height | Thousand seed weight | -0.135 | 0.052 | -1.506 | 1.32e-01 | 4.73e-01 |  |
| Plant height | Yield | 0.373 | 0.051 | 2.736 | 6.20e-03 | 6.82e-02 |  |
| Plant height | Seeds per plot | 0.410 | 0.023 | 3.306 | 9.00e-04 | 2.97e-02 | ***** |
| Plant height | Protein concentration | 0.267 | -0.139 | 3.323 | 9.00e-04 | 2.97e-02 | ***** |
| Pods per plant | SPAD 1 | -0.106 | -0.229 | 1.019 | 3.08e-01 | 6.68e-01 |  |
| Pods per plant | SPAD 2 | 0.040 | 0.078 | -0.303 | 7.62e-01 | 9.14e-01 |  |
| Pods per plant | Thousand seed weight | -0.330 | -0.085 | -2.062 | 3.92e-02 | 2.48e-01 |  |
| Pods per plant | Yield | -0.172 | 0.080 | -2.041 | 4.13e-02 | 2.48e-01 |  |
| Pods per plant | Seeds per plot | 0.128 | 0.153 | -0.203 | 8.39e-01 | 9.15e-01 |  |
| Pods per plant | Protein concentration | -0.018 | -0.325 | 2.568 | 1.02e-02 | 8.83e-02 |  |
| SPAD 1 | SPAD 2 | 0.421 | 0.364 | 0.534 | 5.93e-01 | 8.61e-01 |  |
| SPAD 1 | Thousand seed weight | 0.154 | -0.011 | 1.337 | 1.81e-01 | 4.98e-01 |  |
| SPAD 1 | Yield | -0.045 | -0.061 | 0.124 | 9.01e-01 | 9.15e-01 |  |
| SPAD 2 | Thousand seed weight | 0.221 | 0.206 | 0.128 | 8.98e-01 | 9.15e-01 |  |
| SPAD 2 | Yield | 0.128 | 0.018 | 0.889 | 3.74e-01 | 6.86e-01 |  |
| Thousand seed weight | Yield | 0.126 | 0.256 | -1.086 | 2.78e-01 | 6.54e-01 |  |
| Seeds per plot | SPAD 1 | -0.145 | -0.081 | -0.520 | 6.03e-01 | 8.61e-01 |  |
| Seeds per plot | SPAD 2 | -0.040 | -0.083 | 0.346 | 7.29e-01 | 9.14e-01 |  |
| Seeds per plot | Thousand seed weight | -0.605 | -0.365 | -2.553 | 1.07e-02 | 8.83e-02 |  |
| Seeds per plot | Yield | 0.693 | 0.788 | -1.693 | 9.05e-02 | 4.27e-01 |  |
| Protein content | SPAD 1 | 0.090 | 0.224 | -1.106 | 2.69e-01 | 6.54e-01 |  |
| Protein content | SPAD 2 | 0.059 | -0.079 | 1.112 | 2.66e-01 | 6.54e-01 |  |
| Protein content | Thousand seed weight | 0.120 | 0.145 | -0.202 | 8.40e-01 | 9.15e-01 |  |
| Protein content | Yield | -0.110 | -0.209 | 0.819 | 4.13e-01 | 7.36e-01 |  |
| Protein content | Seeds per plot | -0.178 | -0.292 | 0.968 | 3.33e-01 | 6.68e-01 |  |
| Oil content | Plant height | -0.237 | 0.001 | -1.949 | 5.13e-02 | 2.82e-01 |  |
| Oil content | Pods per plant | 0.001 | 0.342 | -2.850 | 4.40e-03 | 5.81e-02 |  |
| Oil content | SPAD 1 | -0.098 | -0.293 | 1.636 | 1.02e-01 | 4.48e-01 |  |
| Oil content | SPAD 2 | -0.069 | 0.127 | -1.577 | 1.15e-01 | 4.53e-01 |  |
| Oil content | Thousand seed weight | -0.090 | -0.049 | -0.332 | 7.40e-01 | 9.14e-01 |  |
| Oil content | Yield | 0.098 | 0.276 | -1.490 | 1.36e-01 | 4.73e-01 |  |
| Oil content | Seeds per plot | 0.148 | 0.302 | -1.304 | 1.92e-01 | 5.07e-01 |  |
| Oil content | Protein concentration | -0.929 | -0.883 | -2.095 | 3.62e-02 | 2.48e-01 |  |

Supplementary table 4: Comparison of yield in control and drought conditions, including the absolute reduction and the relative reduction. In addition, the drought susceptibility index (DSI) was included to calculate how much the genotype suffered compared to the other genotypes, as well as the stress tolerance index (STI).

| Genotype | yield control | yield drought | | abs_reduction | rel_reduction | DSI | STI |
| --- | --- | --- | --- | --- | --- | --- | --- |
| 1 | 53.552 | | 14.683 | 38.869 | 72.582 | 1.085 | 0.328 |
| 2 | 48.284 | | 16.041 | 32.243 | 66.778 | 0.998 | 0.324 |
| 3 | 47.293 | | 18.274 | 29.019 | 61.360 | 0.917 | 0.361 |
| 4 | 48.182 | | 15.336 | 32.846 | 68.171 | 1.019 | 0.309 |
| 5 | 52.026 | | 15.968 | 36.059 | 69.309 | 1.036 | 0.347 |
| 6 | 43.542 | | 15.309 | 28.233 | 64.842 | 0.969 | 0.278 |
| 7 | 59.742 | | 18.493 | 41.249 | 69.044 | 1.032 | 0.462 |
| 8 | 49.491 | | 14.133 | 35.358 | 71.443 | 1.068 | 0.292 |
| 9 | 43.755 | | 17.288 | 26.467 | 60.489 | 0.904 | 0.316 |
| 10 | 59.250 | | 24.222 | 35.027 | 59.118 | 0.884 | 0.600 |
| 11 | 43.527 | | 17.437 | 26.090 | 59.939 | 0.896 | 0.317 |
| 12 | 50.226 | | 20.186 | 30.040 | 59.810 | 0.894 | 0.424 |
| 13 | 46.294 | | 16.193 | 30.101 | 65.022 | 0.972 | 0.313 |
| 14 | 57.965 | | 17.087 | 40.878 | 70.522 | 1.054 | 0.414 |
| 15 | 56.502 | | 15.994 | 40.508 | 71.693 | 1.072 | 0.378 |
| 16 | 47.186 | | 14.059 | 33.127 | 70.206 | 1.050 | 0.277 |
| 17 | 35.221 | | 14.438 | 20.783 | 59.008 | 0.882 | 0.212 |
| 18 | 54.710 | | 16.535 | 38.176 | 69.778 | 1.043 | 0.378 |
| 19 | 44.433 | | 18.518 | 25.915 | 58.324 | 0.872 | 0.344 |
| 20 | 46.283 | | 17.730 | 28.552 | 61.692 | 0.922 | 0.343 |
| 21 | 50.658 | | 14.584 | 36.075 | 71.212 | 1.065 | 0.309 |
| 22 | 47.401 | | 17.890 | 29.511 | 62.258 | 0.931 | 0.354 |
| 23 | 47.811 | | 16.595 | 31.216 | 65.290 | 0.976 | 0.331 |
| 24 | 51.928 | | 14.755 | 37.173 | 71.586 | 1.070 | 0.320 |
| 25 | 49.367 | | 17.836 | 31.531 | 63.870 | 0.955 | 0.368 |
| 26 | 43.075 | | 11.703 | 31.373 | 72.832 | 1.089 | 0.211 |
| 27 | 45.736 | | 11.814 | 33.923 | 74.170 | 1.109 | 0.226 |
| 28 | 54.175 | | 15.477 | 38.698 | 71.432 | 1.068 | 0.350 |
| 29 | 49.066 | | 14.448 | 34.618 | 70.555 | 1.055 | 0.296 |
| 30 | 52.366 | | 15.779 | 36.587 | 69.868 | 1.045 | 0.345 |
| 31 | 58.985 | | 19.104 | 39.881 | 67.613 | 1.011 | 0.471 |
| 32 | 45.890 | | 14.747 | 31.143 | 67.864 | 1.015 | 0.283 |
| 33 | 50.148 | | 13.421 | 36.727 | 73.237 | 1.095 | 0.281 |
| 34 | 49.221 | | 14.225 | 34.996 | 71.100 | 1.063 | 0.292 |
| 35 | 40.246 | | 15.246 | 25.000 | 62.119 | 0.929 | 0.256 |
| 36 | 47.688 | | 17.144 | 30.544 | 64.049 | 0.958 | 0.342 |
| 37 | 48.497 | | 16.874 | 31.624 | 65.207 | 0.975 | 0.342 |
| 38 | 47.467 | | 13.303 | 34.164 | 71.974 | 1.076 | 0.264 |
| 39 | 50.519 | | 14.232 | 36.287 | 71.828 | 1.074 | 0.300 |
| 40 | 52.050 | | 15.433 | 36.617 | 70.350 | 1.052 | 0.336 |
| 41 | 52.124 | | 16.450 | 35.673 | 68.440 | 1.023 | 0.358 |
| 42 | 43.702 | | 16.394 | 27.309 | 62.488 | 0.934 | 0.299 |
| 43 | 55.251 | | 20.406 | 34.846 | 63.068 | 0.943 | 0.471 |
| 44 | 54.138 | | 18.864 | 35.274 | 65.156 | 0.974 | 0.427 |
| 45 | 48.775 | | 18.498 | 30.277 | 62.074 | 0.928 | 0.377 |
| 46 | 52.956 | | 18.133 | 34.823 | 65.758 | 0.983 | 0.401 |
| 47 | 57.232 | | 16.593 | 40.640 | 71.008 | 1.062 | 0.397 |
| 48 | 52.076 | | 15.132 | 36.945 | 70.943 | 1.061 | 0.329 |
| 49 | 50.125 | | 16.895 | 33.230 | 66.295 | 0.991 | 0.354 |
| 50 | 49.492 | | 13.920 | 35.572 | 71.874 | 1.075 | 0.288 |
| 51 | 39.836 | | 12.585 | 27.251 | 68.409 | 1.023 | 0.209 |
| 52 | 51.586 | | 20.643 | 30.943 | 59.983 | 0.897 | 0.445 |
| 53 | 43.550 | | 14.899 | 28.651 | 65.788 | 0.984 | 0.271 |
| 54 | 46.740 | | 17.196 | 29.544 | 63.209 | 0.945 | 0.336 |
| 55 | 35.781 | | 15.748 | 20.034 | 55.989 | 0.837 | 0.235 |
| 56 | 29.219 | | 13.105 | 16.114 | 55.148 | 0.824 | 0.160 |
| 57 | 46.821 | | 17.410 | 29.411 | 62.816 | 0.939 | 0.341 |
| 58 | 44.391 | | 16.405 | 27.986 | 63.045 | 0.943 | 0.304 |
| 59 | 41.912 | | 16.720 | 25.192 | 60.108 | 0.899 | 0.293 |
| 60 | 55.595 | | 17.244 | 38.351 | 68.983 | 1.031 | 0.400 |
| 61 | 48.421 | | 20.647 | 27.774 | 57.359 | 0.858 | 0.418 |
| 62 | 43.201 | | 14.499 | 28.701 | 66.437 | 0.993 | 0.262 |
| 63 | 54.816 | | 16.908 | 37.908 | 69.155 | 1.034 | 0.387 |
| 64 | 52.247 | | 16.238 | 36.009 | 68.920 | 1.030 | 0.354 |
| 65 | 47.306 | | 19.544 | 27.762 | 58.686 | 0.877 | 0.386 |
| 66 | 52.081 | | 16.447 | 35.634 | 68.420 | 1.023 | 0.358 |
| 67 | 54.392 | | 15.848 | 38.543 | 70.862 | 1.059 | 0.360 |
| 68 | 46.525 | | 16.125 | 30.401 | 65.342 | 0.977 | 0.313 |
| 69 | 50.045 | | 15.098 | 34.947 | 69.831 | 1.044 | 0.316 |
| 70 | 40.738 | | 14.055 | 26.683 | 65.499 | 0.979 | 0.239 |
| 71 | 53.977 | | 17.028 | 36.949 | 68.453 | 1.023 | 0.384 |
| 72 | 48.728 | | 16.545 | 32.183 | 66.046 | 0.987 | 0.337 |
| 73 | 63.475 | | 15.929 | 47.546 | 74.905 | 1.120 | 0.422 |
| 74 | 59.129 | | 15.739 | 43.390 | 73.382 | 1.097 | 0.389 |
| 75 | 45.494 | | 22.655 | 22.839 | 50.203 | 0.751 | 0.431 |
| 76 | 43.166 | | 16.408 | 26.759 | 61.990 | 0.927 | 0.296 |
| 77 | 49.053 | | 15.511 | 33.542 | 68.379 | 1.022 | 0.318 |
| 78 | 56.948 | | 21.205 | 35.743 | 62.764 | 0.938 | 0.504 |
| 79 | 38.547 | | 17.227 | 21.320 | 55.309 | 0.827 | 0.277 |
| 80 | 49.504 | | 15.018 | 34.486 | 69.663 | 1.041 | 0.311 |
| 81 | 43.221 | | 12.773 | 30.448 | 70.447 | 1.053 | 0.231 |
| 82 | 45.444 | | 14.847 | 30.597 | 67.329 | 1.007 | 0.282 |
| 83 | 46.801 | | 16.187 | 30.614 | 65.412 | 0.978 | 0.316 |
| 84 | 47.715 | | 15.196 | 32.519 | 68.153 | 1.019 | 0.303 |
| 85 | 50.201 | | 16.860 | 33.340 | 66.414 | 0.993 | 0.354 |
| 86 | 44.206 | | 14.868 | 29.338 | 66.366 | 0.992 | 0.275 |
| 87 | 46.579 | | 12.592 | 33.987 | 72.967 | 1.091 | 0.245 |
| 88 | 48.175 | | 18.070 | 30.105 | 62.491 | 0.934 | 0.364 |
| 89 | 53.455 | | 13.290 | 40.165 | 75.137 | 1.123 | 0.297 |
| 90 | 47.462 | | 21.499 | 25.963 | 54.703 | 0.818 | 0.426 |
| 91 | 59.170 | | 15.835 | 43.335 | 73.238 | 1.095 | 0.391 |
| 92 | 44.170 | | 14.671 | 29.500 | 66.786 | 0.998 | 0.271 |
| 93 | 54.337 | | 15.877 | 38.459 | 70.780 | 1.058 | 0.360 |
| 94 | 41.523 | | 13.047 | 28.477 | 68.580 | 1.025 | 0.226 |
| 95 | 40.554 | | 13.839 | 26.716 | 65.877 | 0.985 | 0.234 |
| 96 | 44.388 | | 13.372 | 31.016 | 69.875 | 1.045 | 0.248 |
| 97 | 45.918 | | 14.793 | 31.124 | 67.783 | 1.013 | 0.284 |
| 98 | 53.599 | | 18.739 | 34.860 | 65.038 | 0.972 | 0.420 |
| 99 | 41.633 | | 18.353 | 23.280 | 55.918 | 0.836 | 0.319 |
| 100 | 50.447 | | 17.011 | 33.436 | 66.279 | 0.991 | 0.358 |
| 101 | 46.775 | | 17.278 | 29.497 | 63.062 | 0.943 | 0.338 |
| 102 | 49.530 | | 16.342 | 33.187 | 67.005 | 1.002 | 0.338 |
| 103 | 47.673 | | 13.638 | 34.035 | 71.393 | 1.067 | 0.272 |
| 104 | 48.684 | | 13.523 | 35.161 | 72.223 | 1.080 | 0.275 |
| 105 | 53.353 | | 14.645 | 38.707 | 72.550 | 1.085 | 0.326 |
| 106 | 59.003 | | 20.011 | 38.992 | 66.085 | 0.988 | 0.493 |
| 107 | 49.347 | | 18.768 | 30.578 | 61.966 | 0.926 | 0.387 |
| 108 | 49.936 | | 14.434 | 35.501 | 71.094 | 1.063 | 0.301 |
| 109 | 43.707 | | 17.512 | 26.195 | 59.933 | 0.896 | 0.320 |
| 110 | 48.603 | | 18.810 | 29.793 | 61.299 | 0.916 | 0.382 |
| 111 | 44.154 | | 21.436 | 22.718 | 51.452 | 0.769 | 0.395 |
| 112 | 50.453 | | 15.238 | 35.215 | 69.798 | 1.044 | 0.321 |
| 113 | 49.325 | | 20.015 | 29.309 | 59.421 | 0.888 | 0.412 |
| 114 | 50.293 | | 16.505 | 33.788 | 67.183 | 1.004 | 0.347 |
| 115 | 57.539 | | 13.863 | 43.676 | 75.906 | 1.135 | 0.333 |
| 116 | 54.505 | | 15.339 | 39.165 | 71.857 | 1.074 | 0.349 |
| 117 | 42.037 | | 15.553 | 26.484 | 63.003 | 0.942 | 0.273 |
| 118 | 57.555 | | 18.412 | 39.142 | 68.009 | 1.017 | 0.443 |
| 119 | 67.510 | | 19.434 | 48.076 | 71.213 | 1.065 | 0.548 |
| 120 | 46.207 | | 18.074 | 28.133 | 60.885 | 0.910 | 0.349 |
| 121 | 59.256 | | 16.783 | 42.473 | 71.677 | 1.072 | 0.415 |
| 122 | 42.379 | | 15.005 | 27.374 | 64.592 | 0.966 | 0.266 |
| 123 | 54.143 | | 16.042 | 38.101 | 70.372 | 1.052 | 0.363 |
| 124 | 49.289 | | 13.679 | 35.611 | 72.249 | 1.080 | 0.282 |
| 125 | 48.448 | | 9.442 | 39.006 | 80.511 | 1.204 | 0.191 |
| 126 | 51.530 | | 10.997 | 40.533 | 78.660 | 1.176 | 0.237 |
| 127 | 44.809 | | 13.987 | 30.822 | 68.786 | 1.028 | 0.262 |
| 128 | 50.926 | | 16.767 | 34.159 | 67.075 | 1.003 | 0.357 |
| 129 | 45.666 | | 17.090 | 28.576 | 62.577 | 0.936 | 0.326 |
| 130 | 41.402 | | 13.089 | 28.313 | 68.386 | 1.022 | 0.226 |
| 131 | 45.624 | | 16.213 | 29.411 | 64.465 | 0.964 | 0.309 |
| 132 | 40.705 | | 14.354 | 26.351 | 64.736 | 0.968 | 0.244 |

Supplementary table 5: Significant hits in the local score GWAS approach for all traits. The Lindley value represents the peak Lindley value for the hit assuming a xi value of 2.

| locus_id | trait | condition | chromosome | start | end | width_bp | lindley | n_snps |
| --- | --- | --- | --- | --- | --- | --- | --- | --- |
| L001 | beginning of flowering | control | 13 | 516,345 | 516,466 | 121 | 6.947 | 16 |
| L002 | beginning of flowering | control | 18 | 23,685,567 | 23,685,851 | 284 | 6.758 | 11 |
| L003 | beginning of flowering | control | 19 | 4,478,022 | 4,478,311 | 289 | 9.646 | 14 |
| L004 | beginning of flowering | drought | 3 | 39,206,831 | 39,218,487 | 11,656 | 7.706 | 32 |
| L005 | beginning of flowering | drought | 3 | 39,865,501 | 39,900,825 | 35,324 | 9.035 | 13 |
| L006 | beginning of flowering | drought | 4 | 26,549,524 | 26,549,762 | 238 | 5.527 | 13 |
| L007 | beginning of flowering | drought | 7 | 19,327,362 | 19,405,084 | 77,722 | 20.001 | 40 |
| L008 | beginning of flowering | drought | 7 | 19,622,362 | 20,147,270 | 524,908 | 108.638 | 332 |
| L009 | beginning of flowering | drought | 15 | 12,669,336 | 12,686,629 | 17,293 | 35.422 | 66 |
| L010 | beginning of flowering | drought | 16 | 5,887,092 | 5,889,442 | 2,350 | 6.861 | 16 |
| L011 | beginning of flowering | drought | 18 | 17,104,376 | 17,104,598 | 222 | 7.985 | 7 |
| L012 | beginning of flowering | drought | 18 | 19,357,592 | 19,399,395 | 41,803 | 18.296 | 63 |
| L013 | beginning of flowering | drought | 18 | 19,414,819 | 19,526,383 | 111,564 | 9.771 | 28 |
| L014 | beginning of flowering | drought | 18 | 19,529,501 | 19,600,380 | 70,879 | 11.919 | 31 |
| L015 | end of flowering | control | 1 | 44,075,279 | 44,319,462 | 244,183 | 76.876 | 191 |
| L016 | end of flowering | control | 3 | 8,229,764 | 8,237,127 | 7,363 | 10.529 | 37 |
| L017 | end of flowering | control | 3 | 10,099,038 | 10,130,906 | 31,868 | 7.307 | 40 |
| L018 | end of flowering | control | 9 | 34,965,676 | 34,965,722 | 46 | 10.887 | 13 |
| L019 | end of flowering | control | 16 | 29,747,633 | 29,760,181 | 12,548 | 11.006 | 81 |
| L020 | end of flowering | control | 16 | 30,112,163 | 30,280,990 | 168,827 | 59.978 | 656 |
| L021 | end of flowering | control | 18 | 594,496 | 599,397 | 4,901 | 7.381 | 10 |
| L022 | end of flowering | control | 18 | 662,815 | 690,643 | 27,828 | 9.693 | 17 |
| L023 | end of flowering | control | 18 | 803,414 | 817,419 | 14,005 | 6.903 | 35 |
| L024 | end of flowering | control | 18 | 6,863,244 | 6,863,407 | 163 | 7.201 | 3 |
| L025 | end of flowering | drought | 4 | 51,007,966 | 51,008,189 | 223 | 8.182 | 11 |
| L026 | end of flowering | drought | 13 | 26,750,704 | 26,750,743 | 39 | 11.479 | 20 |
| L027 | maturity time | control | 4 | 15,372,765 | 15,409,422 | 36,657 | 8.942 | 23 |
| L028 | maturity time | control | 4 | 17,364,282 | 17,549,123 | 184,841 | 15.153 | 24 |
| L029 | maturity time | control | 4 | 17,609,041 | 17,765,923 | 156,882 | 9.714 | 21 |
| L030 | maturity time | control | 4 | 21,050,779 | 21,090,418 | 39,639 | 9.531 | 13 |
| L031 | maturity time | control | 4 | 21,295,253 | 21,297,029 | 1,776 | 8.368 | 14 |
| L032 | maturity time | control | 4 | 21,601,233 | 21,609,583 | 8,350 | 7.741 | 12 |
| L033 | maturity time | control | 4 | 22,194,638 | 22,283,413 | 88,775 | 7.837 | 18 |
| L034 | maturity time | control | 4 | 22,461,365 | 22,985,944 | 524,579 | 34.723 | 117 |
| L035 | maturity time | control | 4 | 24,027,598 | 24,039,290 | 11,692 | 13.594 | 12 |
| L036 | maturity time | control | 4 | 49,597,029 | 49,598,697 | 1,668 | 7.311 | 6 |
| L037 | maturity time | control | 4 | 50,215,277 | 50,368,332 | 153,055 | 30.266 | 247 |
| L038 | maturity time | control | 4 | 50,907,458 | 50,911,509 | 4,051 | 8.063 | 22 |
| L039 | maturity time | control | 8 | 24,988,800 | 25,005,423 | 16,623 | 7.950 | 12 |
| L040 | maturity time | control | 8 | 25,699,835 | 25,700,707 | 872 | 7.807 | 13 |
| L041 | maturity time | control | 8 | 26,040,316 | 26,081,192 | 40,876 | 7.756 | 12 |
| L042 | maturity time | control | 8 | 29,724,572 | 29,749,847 | 25,275 | 14.592 | 41 |
| L043 | maturity time | control | 8 | 34,183,032 | 34,194,238 | 11,206 | 7.979 | 20 |
| L044 | maturity time | control | 8 | 34,204,960 | 34,222,068 | 17,108 | 9.790 | 40 |
| L045 | maturity time | control | 8 | 34,752,261 | 34,768,580 | 16,319 | 13.312 | 40 |
| L046 | maturity time | control | 10 | 9,125,409 | 9,151,499 | 26,090 | 11.391 | 36 |
| L047 | maturity time | control | 11 | 31,145,096 | 31,145,364 | 268 | 7.230 | 14 |
| L048 | maturity time | control | 15 | 17,156,567 | 17,166,140 | 9,573 | 10.248 | 43 |
| L049 | maturity time | control | 15 | 17,362,079 | 17,575,865 | 213,786 | 58.191 | 210 |
| L050 | maturity time | control | 15 | 18,298,703 | 18,391,561 | 92,858 | 11.958 | 80 |
| L051 | maturity time | control | 15 | 20,544,221 | 21,271,778 | 727,557 | 233.953 | 475 |
| L052 | maturity time | control | 15 | 22,111,242 | 22,129,100 | 17,858 | 9.828 | 11 |
| L053 | maturity time | control | 15 | 22,301,173 | 22,405,993 | 104,820 | 144.787 | 188 |
| L054 | maturity time | control | 15 | 22,990,408 | 22,995,208 | 4,800 | 13.245 | 13 |
| L055 | maturity time | control | 15 | 23,008,514 | 23,015,785 | 7,271 | 10.107 | 15 |
| L056 | maturity time | control | 15 | 23,082,072 | 23,083,096 | 1,024 | 7.456 | 14 |
| L057 | maturity time | control | 15 | 23,544,658 | 23,550,304 | 5,646 | 8.238 | 4 |
| L058 | maturity time | control | 15 | 23,575,687 | 23,586,855 | 11,168 | 7.661 | 4 |
| L059 | maturity time | control | 15 | 23,932,985 | 23,938,589 | 5,604 | 9.027 | 18 |
| L060 | maturity time | control | 15 | 24,028,742 | 25,936,487 | 1,907,745 | 395.785 | 1,591 |
| L061 | maturity time | control | 15 | 30,663,228 | 30,722,376 | 59,148 | 18.818 | 20 |
| L062 | maturity time | control | 15 | 33,220,717 | 33,222,865 | 2,148 | 10.439 | 9 |
| L063 | maturity time | control | 15 | 33,265,996 | 33,269,501 | 3,505 | 14.669 | 10 |
| L064 | maturity time | control | 15 | 33,787,883 | 33,795,038 | 7,155 | 8.960 | 13 |
| L065 | maturity time | control | 15 | 33,859,473 | 33,893,813 | 34,340 | 13.107 | 20 |
| L066 | maturity time | control | 15 | 35,077,919 | 35,221,985 | 144,066 | 10.036 | 25 |
| L067 | maturity time | control | 15 | 35,361,367 | 35,406,398 | 45,031 | 10.035 | 7 |
| L068 | maturity time | control | 15 | 35,524,237 | 35,529,328 | 5,091 | 11.317 | 5 |
| L069 | maturity time | control | 15 | 35,813,966 | 35,814,406 | 440 | 12.473 | 10 |
| L070 | maturity time | control | 15 | 35,974,432 | 35,974,572 | 140 | 8.909 | 4 |
| L071 | maturity time | control | 15 | 36,035,028 | 36,035,317 | 289 | 9.499 | 8 |
| L072 | maturity time | control | 15 | 36,079,734 | 36,079,923 | 189 | 7.592 | 8 |
| L073 | maturity time | control | 15 | 36,124,216 | 36,125,082 | 866 | 7.547 | 5 |
| L074 | maturity time | control | 15 | 36,150,190 | 36,150,444 | 254 | 7.463 | 5 |
| L075 | maturity time | control | 15 | 36,322,159 | 36,322,284 | 125 | 7.867 | 5 |
| L076 | maturity time | control | 15 | 36,365,348 | 36,368,114 | 2,766 | 7.790 | 5 |
| L077 | maturity time | control | 15 | 36,374,985 | 36,375,015 | 30 | 11.758 | 5 |
| L078 | maturity time | control | 15 | 36,391,374 | 36,393,770 | 2,396 | 7.717 | 13 |
| L079 | maturity time | control | 15 | 36,610,182 | 36,655,461 | 45,279 | 13.033 | 55 |
| L080 | maturity time | control | 15 | 36,678,675 | 36,754,016 | 75,341 | 28.241 | 93 |
| L081 | maturity time | control | 15 | 36,830,088 | 36,834,092 | 4,004 | 7.723 | 6 |
| L082 | maturity time | control | 15 | 37,084,668 | 37,084,997 | 329 | 8.980 | 6 |
| L083 | maturity time | control | 15 | 37,689,817 | 37,740,333 | 50,516 | 15.718 | 52 |
| L084 | maturity time | control | 15 | 37,756,579 | 37,758,750 | 2,171 | 8.825 | 8 |
| L085 | maturity time | control | 15 | 38,070,296 | 38,077,072 | 6,776 | 8.089 | 8 |
| L086 | maturity time | control | 15 | 40,779,162 | 40,783,383 | 4,221 | 9.829 | 9 |
| L087 | maturity time | control | 15 | 40,814,269 | 41,008,686 | 194,417 | 263.316 | 283 |
| L088 | maturity time | control | 15 | 41,310,664 | 41,339,976 | 29,312 | 54.835 | 64 |
| L089 | maturity time | control | 15 | 41,476,413 | 48,637,470 | 7,161,057 | 3,226.791 | 6,899 |
| L090 | maturity time | control | 15 | 51,887,648 | 51,890,442 | 2,794 | 8.502 | 4 |
| L091 | maturity time | control | 20 | 11,760,335 | 19,024,624 | 7,264,289 | 8,485.144 | 12,641 |
| L092 | maturity time | drought | 1 | 25,732,326 | 25,732,384 | 58 | 7.583 | 12 |
| L093 | maturity time | drought | 6 | 29,060,180 | 29,060,433 | 253 | 10.950 | 9 |
| L094 | maturity time | drought | 9 | 37,931,751 | 37,933,359 | 1,608 | 7.979 | 6 |
| L095 | maturity time | drought | 9 | 38,017,031 | 38,062,137 | 45,106 | 9.212 | 8 |
| L096 | maturity time | drought | 9 | 49,926,602 | 49,962,875 | 36,273 | 10.969 | 15 |
| L097 | maturity time | drought | 19 | 31,500,692 | 31,500,773 | 81 | 10.758 | 40 |
| L098 | maturity time | drought | 20 | 9,348,260 | 9,348,410 | 150 | 5.765 | 4 |
| L099 | oil content | control | 1 | 4,597,738 | 4,695,885 | 98,147 | 20.934 | 58 |
| L100 | oil content | control | 1 | 4,845,594 | 4,986,683 | 141,089 | 16.716 | 91 |
| L101 | oil content | control | 1 | 27,329,058 | 27,336,447 | 7,389 | 13.709 | 65 |
| L102 | oil content | control | 7 | 11,174,751 | 11,298,014 | 123,263 | 97.182 | 307 |
| L103 | oil content | control | 7 | 11,309,812 | 14,216,683 | 2,906,871 | 992.146 | 3,855 |
| L104 | oil content | control | 7 | 38,593,873 | 38,648,428 | 54,555 | 27.896 | 88 |
| L105 | oil content | control | 9 | 5,266,359 | 5,315,673 | 49,314 | 16.227 | 13 |
| L106 | oil content | control | 9 | 47,060,357 | 47,078,034 | 17,677 | 12.336 | 41 |
| L107 | oil content | control | 11 | 33,033,557 | 33,070,755 | 37,198 | 11.546 | 15 |
| L108 | oil content | control | 11 | 33,207,686 | 33,298,810 | 91,124 | 85.397 | 208 |
| L109 | oil content | control | 11 | 33,608,271 | 33,695,415 | 87,144 | 24.290 | 51 |
| L110 | oil content | control | 11 | 34,998,904 | 35,444,380 | 445,476 | 46.703 | 125 |
| L111 | oil content | control | 12 | 34,475,217 | 34,523,767 | 48,550 | 65.114 | 53 |
| L112 | oil content | control | 15 | 17,269,736 | 21,318,007 | 4,048,271 | 1,546.532 | 1,897 |
| L113 | oil content | control | 15 | 24,108,432 | 24,156,386 | 47,954 | 23.204 | 51 |
| L114 | oil content | control | 15 | 24,351,174 | 24,370,255 | 19,081 | 8.679 | 25 |
| L115 | oil content | control | 15 | 25,779,634 | 25,854,696 | 75,062 | 18.938 | 43 |
| L116 | oil content | control | 15 | 25,941,972 | 25,977,888 | 35,916 | 8.036 | 10 |
| L117 | oil content | control | 15 | 33,787,883 | 33,795,038 | 7,155 | 8.364 | 13 |
| L118 | oil content | control | 15 | 40,816,926 | 40,865,510 | 48,584 | 64.628 | 172 |
| L119 | oil content | control | 15 | 41,266,029 | 41,266,317 | 288 | 12.108 | 10 |
| L120 | oil content | control | 15 | 41,272,824 | 41,275,089 | 2,265 | 13.111 | 20 |
| L121 | oil content | control | 15 | 41,310,664 | 41,315,909 | 5,245 | 8.407 | 19 |
| L122 | oil content | control | 15 | 41,477,418 | 41,479,312 | 1,894 | 19.806 | 48 |
| L123 | oil content | control | 15 | 41,502,573 | 41,512,742 | 10,169 | 23.797 | 86 |
| L124 | oil content | control | 15 | 41,646,112 | 41,714,736 | 68,624 | 15.976 | 143 |
| L125 | oil content | control | 15 | 42,457,071 | 42,634,353 | 177,282 | 86.183 | 425 |
| L126 | oil content | control | 15 | 43,048,977 | 43,063,040 | 14,063 | 12.938 | 54 |
| L127 | oil content | control | 15 | 43,079,178 | 43,082,342 | 3,164 | 15.077 | 49 |
| L128 | oil content | control | 15 | 43,105,789 | 43,157,299 | 51,510 | 27.491 | 53 |
| L129 | oil content | control | 15 | 43,190,717 | 43,216,133 | 25,416 | 35.397 | 121 |
| L130 | oil content | control | 15 | 43,236,217 | 43,239,138 | 2,921 | 15.210 | 28 |
| L131 | oil content | control | 15 | 43,853,922 | 43,858,425 | 4,503 | 15.125 | 37 |
| L132 | oil content | control | 15 | 44,768,870 | 44,770,702 | 1,832 | 12.152 | 12 |
| L133 | oil content | control | 15 | 44,843,867 | 44,859,447 | 15,580 | 16.224 | 55 |
| L134 | oil content | control | 15 | 45,648,513 | 45,780,145 | 131,632 | 73.256 | 190 |
| L135 | oil content | control | 15 | 47,654,991 | 47,671,624 | 16,633 | 14.129 | 18 |
| L136 | oil content | control | 15 | 47,963,656 | 48,090,168 | 126,512 | 17.079 | 34 |
| L137 | oil content | control | 15 | 48,271,017 | 48,313,295 | 42,278 | 12.324 | 49 |
| L138 | oil content | control | 15 | 48,506,966 | 48,585,191 | 78,225 | 7.629 | 22 |
| L139 | oil content | control | 15 | 53,359,497 | 53,372,480 | 12,983 | 9.830 | 83 |
| L140 | oil content | control | 17 | 37,680,315 | 37,680,399 | 84 | 5.900 | 8 |
| L141 | oil content | control | 18 | 55,922,013 | 55,928,760 | 6,747 | 9.376 | 11 |
| L142 | oil content | control | 18 | 56,058,826 | 56,064,326 | 5,500 | 7.106 | 19 |
| L143 | oil content | control | 18 | 56,103,704 | 56,124,586 | 20,882 | 9.272 | 15 |
| L144 | oil content | control | 18 | 56,351,812 | 56,386,511 | 34,699 | 7.758 | 48 |
| L145 | oil content | control | 20 | 11,760,335 | 19,025,172 | 7,264,837 | 24,700.972 | 12,646 |
| L146 | oil content | drought | 8 | 35,779,442 | 35,779,495 | 53 | 5.913 | 6 |
| L147 | oil content | drought | 9 | 17,474,520 | 17,474,750 | 230 | 5.381 | 2 |
| L148 | oil content | drought | 11 | 9,062,145 | 9,074,203 | 12,058 | 11.747 | 25 |
| L149 | oil content | drought | 11 | 23,451,018 | 23,536,457 | 85,439 | 9.720 | 69 |
| L150 | oil content | drought | 13 | 218,723 | 223,938 | 5,215 | 7.235 | 29 |
| L151 | oil content | drought | 13 | 467,315 | 511,528 | 44,213 | 5.896 | 22 |
| L152 | oil content | drought | 13 | 1,720,909 | 1,727,325 | 6,416 | 8.293 | 9 |
| L153 | oil content | drought | 13 | 9,215,748 | 9,288,033 | 72,285 | 9.035 | 27 |
| L154 | oil content | drought | 18 | 33,351,727 | 33,351,957 | 230 | 12.046 | 6 |
| L155 | oil content | drought | 19 | 39,387,499 | 39,736,201 | 348,702 | 179.425 | 315 |
| L156 | oil content | drought | 20 | 11,760,335 | 17,539,251 | 5,778,916 | 7,973.939 | 10,514 |
| L157 | plant height | control | 6 | 13,366,669 | 13,375,189 | 8,520 | 17.344 | 13 |
| L158 | plant height | control | 6 | 13,388,825 | 13,404,158 | 15,333 | 19.967 | 58 |
| L159 | plant height | control | 6 | 13,524,363 | 13,529,244 | 4,881 | 19.268 | 17 |
| L160 | plant height | control | 6 | 13,640,778 | 13,643,014 | 2,236 | 11.972 | 19 |
| L161 | plant height | control | 6 | 13,673,645 | 13,679,990 | 6,345 | 14.061 | 12 |
| L162 | plant height | control | 6 | 13,704,488 | 13,717,307 | 12,819 | 9.623 | 14 |
| L163 | plant height | control | 6 | 13,744,278 | 13,777,545 | 33,267 | 11.497 | 14 |
| L164 | plant height | control | 6 | 13,798,119 | 13,825,998 | 27,879 | 43.387 | 82 |
| L165 | plant height | control | 6 | 14,444,185 | 15,198,110 | 753,925 | 206.219 | 259 |
| L166 | plant height | control | 13 | 20,951,466 | 21,075,132 | 123,666 | 14.371 | 117 |
| L167 | plant height | control | 17 | 29,652,658 | 29,716,779 | 64,121 | 13.591 | 32 |
| L168 | plant height | control | 17 | 36,049,689 | 36,058,638 | 8,949 | 24.710 | 46 |
| L169 | plant height | control | 18 | 56,351,812 | 56,613,400 | 261,588 | 141.915 | 311 |
| L170 | plant height | drought | 2 | 41,840,013 | 41,975,282 | 135,269 | 34.975 | 187 |
| L171 | plant height | drought | 3 | 24,176,838 | 24,182,283 | 5,445 | 14.329 | 15 |
| L172 | plant height | drought | 5 | 37,500,975 | 37,505,469 | 4,494 | 7.338 | 25 |
| L173 | plant height | drought | 12 | 10,034,158 | 10,042,612 | 8,454 | 15.045 | 29 |
| L174 | plant height | drought | 12 | 10,508,935 | 10,564,670 | 55,735 | 158.137 | 288 |
| L175 | plant height | drought | 12 | 11,110,369 | 11,230,268 | 119,899 | 28.789 | 78 |
| L176 | plant height | drought | 12 | 11,516,954 | 11,585,852 | 68,898 | 92.474 | 293 |
| L177 | plant height | drought | 15 | 10,353,970 | 10,408,834 | 54,864 | 28.220 | 132 |
| L178 | plant height | drought | 15 | 10,491,676 | 10,556,040 | 64,364 | 12.791 | 58 |
| L179 | plant height | drought | 15 | 12,426,233 | 12,521,488 | 95,255 | 10.823 | 64 |
| L180 | plant height | drought | 17 | 11,246,823 | 11,344,327 | 97,504 | 22.853 | 105 |
| L181 | plant height | drought | 17 | 15,892,135 | 15,892,372 | 237 | 13.218 | 9 |
| L182 | plant height | drought | 17 | 19,014,316 | 19,051,760 | 37,444 | 6.344 | 20 |
| L183 | plant height | drought | 17 | 27,561,403 | 27,606,541 | 45,138 | 7.128 | 17 |
| L184 | pods per plant | control | 2 | 40,371,448 | 40,449,123 | 77,675 | 14.673 | 61 |
| L185 | pods per plant | control | 2 | 42,663,957 | 43,145,286 | 481,329 | 633.733 | 1,160 |
| L186 | pods per plant | control | 3 | 6,439,551 | 6,478,211 | 38,660 | 61.236 | 123 |
| L187 | pods per plant | control | 3 | 6,842,463 | 7,552,477 | 710,014 | 76.021 | 240 |
| L188 | pods per plant | control | 3 | 7,775,392 | 7,796,127 | 20,735 | 6.168 | 12 |
| L189 | pods per plant | control | 3 | 7,804,745 | 7,822,817 | 18,072 | 10.151 | 21 |
| L190 | pods per plant | control | 3 | 7,873,756 | 7,907,670 | 33,914 | 18.640 | 29 |
| L191 | pods per plant | control | 3 | 8,011,890 | 8,044,560 | 32,670 | 74.147 | 133 |
| L192 | pods per plant | control | 3 | 8,242,214 | 8,261,567 | 19,353 | 12.325 | 34 |
| L193 | pods per plant | control | 3 | 8,278,927 | 8,294,385 | 15,458 | 13.408 | 19 |
| L194 | pods per plant | control | 3 | 8,437,689 | 8,448,747 | 11,058 | 8.192 | 13 |
| L195 | pods per plant | control | 3 | 8,468,178 | 8,472,067 | 3,889 | 6.519 | 6 |
| L196 | pods per plant | control | 3 | 8,557,290 | 8,569,761 | 12,471 | 30.156 | 60 |
| L197 | pods per plant | control | 3 | 8,615,432 | 8,887,751 | 272,319 | 53.919 | 265 |
| L198 | pods per plant | control | 3 | 9,119,742 | 9,129,035 | 9,293 | 7.551 | 7 |
| L199 | pods per plant | control | 3 | 10,320,763 | 10,591,046 | 270,283 | 26.400 | 49 |
| L200 | pods per plant | control | 3 | 11,018,548 | 11,039,034 | 20,486 | 6.868 | 13 |
| L201 | pods per plant | control | 3 | 11,354,885 | 11,362,055 | 7,170 | 11.516 | 8 |
| L202 | pods per plant | control | 3 | 11,562,248 | 11,570,316 | 8,068 | 9.789 | 9 |
| L203 | pods per plant | control | 3 | 12,125,743 | 12,147,169 | 21,426 | 7.270 | 10 |
| L204 | pods per plant | control | 3 | 12,406,831 | 12,447,434 | 40,603 | 8.867 | 9 |
| L205 | pods per plant | control | 3 | 12,716,253 | 12,733,050 | 16,797 | 8.079 | 11 |
| L206 | pods per plant | control | 3 | 13,093,525 | 13,147,326 | 53,801 | 10.253 | 20 |
| L207 | pods per plant | control | 3 | 13,333,679 | 13,403,381 | 69,702 | 15.972 | 32 |
| L208 | pods per plant | control | 3 | 13,621,979 | 13,627,494 | 5,515 | 7.669 | 5 |
| L209 | pods per plant | control | 3 | 14,210,000 | 14,215,042 | 5,042 | 9.121 | 7 |
| L210 | pods per plant | control | 3 | 14,492,637 | 14,840,665 | 348,028 | 154.427 | 450 |
| L211 | pods per plant | control | 3 | 15,030,195 | 15,068,510 | 38,315 | 18.193 | 28 |
| L212 | pods per plant | control | 3 | 15,101,971 | 15,106,182 | 4,211 | 6.480 | 7 |
| L213 | pods per plant | control | 3 | 15,112,799 | 15,129,945 | 17,146 | 10.865 | 19 |
| L214 | pods per plant | control | 3 | 15,134,595 | 15,347,270 | 212,675 | 48.610 | 233 |
| L215 | pods per plant | control | 3 | 15,516,313 | 15,543,096 | 26,783 | 15.406 | 40 |
| L216 | pods per plant | control | 3 | 15,605,552 | 15,608,700 | 3,148 | 6.575 | 9 |
| L217 | pods per plant | control | 3 | 15,638,291 | 15,638,914 | 623 | 7.106 | 5 |
| L218 | pods per plant | control | 3 | 15,842,311 | 15,879,279 | 36,968 | 16.680 | 19 |
| L219 | pods per plant | control | 3 | 15,962,962 | 15,980,880 | 17,918 | 8.785 | 21 |
| L220 | pods per plant | control | 3 | 16,048,709 | 16,053,670 | 4,961 | 7.249 | 7 |
| L221 | pods per plant | control | 3 | 16,064,536 | 16,097,005 | 32,469 | 7.836 | 19 |
| L222 | pods per plant | control | 3 | 16,142,767 | 16,147,020 | 4,253 | 9.937 | 11 |
| L223 | pods per plant | control | 3 | 16,348,171 | 16,354,465 | 6,294 | 9.367 | 14 |
| L224 | pods per plant | control | 3 | 16,422,678 | 16,481,783 | 59,105 | 9.734 | 44 |
| L225 | pods per plant | control | 3 | 16,844,849 | 17,107,367 | 262,518 | 31.801 | 101 |
| L226 | pods per plant | control | 3 | 17,426,862 | 17,724,189 | 297,327 | 147.200 | 262 |
| L227 | pods per plant | control | 6 | 34,146,283 | 34,166,080 | 19,797 | 10.026 | 32 |
| L228 | pods per plant | control | 6 | 37,856,970 | 37,859,012 | 2,042 | 10.806 | 27 |
| L229 | pods per plant | control | 6 | 37,866,547 | 37,885,215 | 18,668 | 23.063 | 225 |
| L230 | pods per plant | control | 6 | 38,104,507 | 38,113,328 | 8,821 | 12.701 | 73 |
| L231 | pods per plant | control | 6 | 40,876,638 | 40,905,700 | 29,062 | 26.077 | 192 |
| L232 | pods per plant | control | 6 | 40,922,382 | 40,931,855 | 9,473 | 19.854 | 65 |
| L233 | pods per plant | control | 6 | 41,156,224 | 41,225,415 | 69,191 | 11.221 | 20 |
| L234 | pods per plant | control | 6 | 41,315,950 | 41,581,308 | 265,358 | 279.901 | 827 |
| L235 | pods per plant | control | 6 | 44,826,973 | 44,827,439 | 466 | 11.763 | 10 |
| L236 | pods per plant | control | 6 | 44,893,424 | 45,138,475 | 245,051 | 48.835 | 62 |
| L237 | pods per plant | control | 6 | 45,727,448 | 46,346,127 | 618,679 | 534.030 | 880 |
| L238 | pods per plant | control | 6 | 47,679,874 | 47,705,211 | 25,337 | 24.946 | 55 |
| L239 | pods per plant | control | 6 | 47,947,800 | 48,001,494 | 53,694 | 57.316 | 95 |
| L240 | pods per plant | control | 6 | 48,066,004 | 48,067,999 | 1,995 | 11.480 | 10 |
| L241 | pods per plant | control | 6 | 48,323,269 | 48,375,364 | 52,095 | 15.971 | 58 |
| L242 | pods per plant | control | 15 | 12,841,091 | 13,269,558 | 428,467 | 127.761 | 187 |
| L243 | pods per plant | control | 15 | 13,888,935 | 13,942,264 | 53,329 | 12.795 | 45 |
| L244 | pods per plant | control | 15 | 13,950,826 | 13,978,024 | 27,198 | 15.897 | 24 |
| L245 | pods per plant | control | 15 | 13,982,268 | 14,017,137 | 34,869 | 13.233 | 23 |
| L246 | pods per plant | control | 15 | 14,026,098 | 15,099,832 | 1,073,734 | 852.121 | 1,894 |
| L247 | pods per plant | control | 16 | 36,731,329 | 37,603,516 | 872,187 | 841.640 | 982 |
| L248 | pods per plant | control | 18 | 2,539,087 | 2,574,929 | 35,842 | 6.951 | 7 |
| L249 | pods per plant | control | 18 | 4,849,668 | 4,907,517 | 57,849 | 9.153 | 15 |
| L250 | pods per plant | drought | 1 | 27,322,448 | 27,332,588 | 10,140 | 16.564 | 89 |
| L251 | pods per plant | drought | 9 | 8,926,588 | 8,954,192 | 27,604 | 13.368 | 34 |
| L252 | pods per plant | drought | 9 | 9,034,449 | 9,094,265 | 59,816 | 7.478 | 36 |
| L253 | pods per plant | drought | 9 | 9,121,993 | 9,183,107 | 61,114 | 9.905 | 27 |
| L254 | pods per plant | drought | 13 | 12,681,230 | 12,711,246 | 30,016 | 8.511 | 11 |
| L255 | pods per plant | drought | 13 | 12,868,285 | 12,968,015 | 99,730 | 65.589 | 110 |
| L256 | pods per plant | drought | 15 | 17,060,608 | 17,822,196 | 761,588 | 239.805 | 678 |
| L257 | pods per plant | drought | 15 | 20,523,051 | 21,241,373 | 718,322 | 289.832 | 482 |
| L258 | pods per plant | drought | 15 | 22,348,506 | 22,360,326 | 11,820 | 14.378 | 48 |
| L259 | pods per plant | drought | 15 | 22,366,106 | 22,373,167 | 7,061 | 12.895 | 42 |
| L260 | pods per plant | drought | 15 | 24,103,349 | 45,780,145 | 21,676,796 | 11,849.097 | 22,738 |
| L261 | protein content | control | 1 | 5,408,345 | 5,526,641 | 118,296 | 14.951 | 37 |
| L262 | protein content | control | 1 | 5,722,141 | 5,782,365 | 60,224 | 9.691 | 38 |
| L263 | protein content | control | 1 | 5,954,307 | 6,059,272 | 104,965 | 20.269 | 101 |
| L264 | protein content | control | 1 | 6,392,720 | 6,451,853 | 59,133 | 9.684 | 43 |
| L265 | protein content | control | 4 | 45,228,323 | 45,231,347 | 3,024 | 23.480 | 26 |
| L266 | protein content | control | 4 | 45,487,569 | 45,509,334 | 21,765 | 10.706 | 32 |
| L267 | protein content | control | 4 | 49,335,201 | 49,543,898 | 208,697 | 36.522 | 223 |
| L268 | protein content | control | 4 | 50,109,092 | 50,111,356 | 2,264 | 10.323 | 21 |
| L269 | protein content | control | 4 | 50,214,313 | 50,312,206 | 97,893 | 40.701 | 163 |
| L270 | protein content | control | 4 | 50,451,727 | 50,601,210 | 149,483 | 35.783 | 157 |
| L271 | protein content | control | 4 | 50,901,507 | 50,923,663 | 22,156 | 12.491 | 43 |
| L272 | protein content | control | 8 | 22,609,423 | 22,652,509 | 43,086 | 49.088 | 212 |
| L273 | protein content | control | 9 | 1,688,971 | 1,764,642 | 75,671 | 11.914 | 46 |
| L274 | protein content | control | 9 | 5,315,579 | 5,315,673 | 94 | 18.760 | 11 |
| L275 | protein content | control | 12 | 34,475,217 | 34,486,536 | 11,319 | 8.293 | 25 |
| L276 | protein content | control | 15 | 30,534,900 | 30,547,221 | 12,321 | 8.253 | 19 |
| L277 | protein content | control | 15 | 32,444,830 | 32,522,223 | 77,393 | 25.579 | 138 |
| L278 | protein content | control | 15 | 32,811,927 | 32,973,282 | 161,355 | 21.362 | 149 |
| L279 | protein content | control | 15 | 33,029,584 | 33,039,655 | 10,071 | 13.143 | 32 |
| L280 | protein content | control | 15 | 36,477,479 | 36,488,981 | 11,502 | 11.065 | 44 |
| L281 | protein content | control | 15 | 36,530,077 | 36,536,893 | 6,816 | 10.638 | 25 |
| L282 | protein content | control | 15 | 36,567,160 | 36,570,209 | 3,049 | 7.476 | 14 |
| L283 | protein content | control | 15 | 39,140,989 | 39,151,035 | 10,046 | 8.062 | 15 |
| L284 | protein content | control | 15 | 39,202,625 | 39,208,349 | 5,724 | 10.105 | 18 |
| L285 | protein content | control | 15 | 39,227,208 | 39,233,301 | 6,093 | 9.453 | 27 |
| L286 | protein content | control | 15 | 39,235,154 | 39,248,921 | 13,767 | 14.253 | 46 |
| L287 | protein content | control | 15 | 39,334,784 | 39,347,586 | 12,802 | 7.865 | 40 |
| L288 | protein content | control | 16 | 21,672,513 | 21,679,726 | 7,213 | 6.953 | 13 |
| L289 | protein content | control | 18 | 7,027,269 | 7,049,417 | 22,148 | 8.943 | 22 |
| L290 | protein content | control | 19 | 13,591,026 | 13,591,242 | 216 | 7.724 | 10 |
| L291 | protein content | control | 20 | 11,760,335 | 19,065,474 | 7,305,139 | 25,688.140 | 12,652 |
| L292 | protein content | drought | 3 | 1,819,508 | 1,834,238 | 14,730 | 20.987 | 27 |
| L293 | protein content | drought | 3 | 1,957,343 | 1,987,778 | 30,435 | 7.314 | 14 |
| L294 | protein content | drought | 9 | 39,231,861 | 39,314,016 | 82,155 | 11.432 | 26 |
| L295 | protein content | drought | 13 | 218,723 | 223,938 | 5,215 | 6.026 | 29 |
| L296 | protein content | drought | 13 | 9,215,748 | 9,288,033 | 72,285 | 7.946 | 27 |
| L297 | protein content | drought | 14 | 14,524,327 | 14,524,420 | 93 | 5.790 | 6 |
| L298 | protein content | drought | 19 | 28,477,190 | 28,602,037 | 124,847 | 22.694 | 302 |
| L299 | protein content | drought | 19 | 29,236,889 | 29,460,279 | 223,390 | 28.444 | 264 |
| L300 | protein content | drought | 19 | 29,605,823 | 30,300,176 | 694,353 | 178.040 | 2,259 |
| L301 | protein content | drought | 19 | 39,590,339 | 39,655,043 | 64,704 | 18.759 | 113 |
| L302 | seeds per plot | control | 3 | 39,029,107 | 39,055,990 | 26,883 | 11.701 | 51 |
| L303 | seeds per plot | control | 6 | 44,744,304 | 44,793,174 | 48,870 | 48.542 | 253 |
| L304 | seeds per plot | control | 8 | 10,833,639 | 11,259,972 | 426,333 | 51.179 | 194 |
| L305 | seeds per plot | control | 9 | 49,449,996 | 49,540,197 | 90,201 | 12.775 | 20 |
| L306 | seeds per plot | control | 9 | 49,823,435 | 49,853,669 | 30,234 | 7.904 | 12 |
| L307 | seeds per plot | control | 9 | 49,926,602 | 49,972,280 | 45,678 | 24.893 | 23 |
| L308 | seeds per plot | control | 9 | 50,460,542 | 50,465,172 | 4,630 | 7.199 | 5 |
| L309 | seeds per plot | control | 18 | 9,618,457 | 9,639,559 | 21,102 | 7.366 | 47 |
| L310 | seeds per plot | drought | 6 | 7,528,147 | 7,713,226 | 185,079 | 8.827 | 13 |
| L311 | seeds per plot | drought | 7 | 39,142,526 | 39,145,409 | 2,883 | 12.749 | 21 |
| L312 | seeds per plot | drought | 10 | 4,602,803 | 4,611,953 | 9,150 | 7.973 | 11 |
| L313 | seeds per plot | drought | 15 | 1,554,374 | 1,588,754 | 34,380 | 7.467 | 99 |
| L314 | seeds per plot | drought | 15 | 31,056,266 | 31,106,452 | 50,186 | 7.662 | 39 |
| L315 | seeds per plot | drought | 15 | 32,424,139 | 32,985,912 | 561,773 | 86.829 | 711 |
| L316 | seeds per plot | drought | 15 | 36,476,913 | 36,489,529 | 12,616 | 11.437 | 55 |
| L317 | seeds per plot | drought | 15 | 36,493,467 | 36,514,122 | 20,655 | 13.448 | 130 |
| L318 | seeds per plot | drought | 15 | 36,518,624 | 36,554,067 | 35,443 | 18.094 | 111 |
| L319 | seeds per plot | drought | 15 | 38,543,538 | 38,555,000 | 11,462 | 7.584 | 23 |
| L320 | seeds per plot | drought | 15 | 39,009,058 | 39,015,229 | 6,171 | 11.569 | 28 |
| L321 | seeds per plot | drought | 15 | 39,331,558 | 39,347,957 | 16,399 | 12.113 | 57 |
| L322 | seeds per plot | drought | 15 | 40,285,588 | 40,298,316 | 12,728 | 8.585 | 20 |
| L323 | seeds per plot | drought | 20 | 42,527,752 | 42,531,786 | 4,034 | 6.136 | 21 |
| L324 | spad 1 | control | 1 | 27,145,705 | 27,175,675 | 29,970 | 14.847 | 66 |
| L325 | spad 1 | control | 1 | 27,313,573 | 27,391,734 | 78,161 | 86.512 | 367 |
| L326 | spad 1 | control | 1 | 28,073,718 | 28,152,356 | 78,638 | 24.509 | 41 |
| L327 | spad 1 | control | 1 | 29,751,482 | 29,837,919 | 86,437 | 17.645 | 53 |
| L328 | spad 1 | control | 1 | 30,120,676 | 30,161,228 | 40,552 | 10.369 | 24 |
| L329 | spad 1 | control | 1 | 30,535,148 | 30,592,609 | 57,461 | 13.320 | 43 |
| L330 | spad 1 | control | 1 | 31,366,087 | 31,426,043 | 59,956 | 13.497 | 34 |
| L331 | spad 1 | control | 1 | 32,477,036 | 32,564,326 | 87,290 | 9.313 | 36 |
| L332 | spad 1 | control | 1 | 33,761,903 | 33,870,480 | 108,577 | 10.531 | 8 |
| L333 | spad 1 | control | 3 | 24,063,680 | 24,063,887 | 207 | 12.405 | 14 |
| L334 | spad 1 | control | 4 | 40,975,824 | 40,976,076 | 252 | 5.381 | 6 |
| L335 | spad 1 | control | 11 | 6,443,323 | 6,457,439 | 14,116 | 12.442 | 17 |
| L336 | spad 1 | control | 11 | 7,192,162 | 7,206,138 | 13,976 | 18.438 | 26 |
| L337 | spad 1 | control | 13 | 17,390,964 | 17,492,858 | 101,894 | 11.124 | 64 |
| L338 | spad 1 | control | 14 | 43,277,446 | 43,312,551 | 35,105 | 6.589 | 8 |
| L339 | spad 1 | control | 15 | 1,454,751 | 1,714,900 | 260,149 | 118.457 | 699 |
| L340 | spad 1 | control | 15 | 13,085,015 | 13,269,558 | 184,543 | 16.289 | 88 |
| L341 | spad 1 | control | 15 | 13,986,872 | 14,017,137 | 30,265 | 14.748 | 21 |
| L342 | spad 1 | control | 15 | 14,047,814 | 15,966,386 | 1,918,572 | 3,003.943 | 3,131 |
| L343 | spad 1 | control | 15 | 26,896,069 | 28,846,010 | 1,949,941 | 173.256 | 916 |
| L344 | spad 1 | control | 15 | 30,011,827 | 39,505,941 | 9,494,114 | 2,391.810 | 10,496 |
| L345 | spad 1 | control | 15 | 42,891,934 | 42,901,849 | 9,915 | 9.984 | 11 |
| L346 | spad 1 | control | 15 | 42,906,516 | 42,929,165 | 22,649 | 12.177 | 18 |
| L347 | spad 1 | control | 15 | 42,969,182 | 42,976,150 | 6,968 | 10.369 | 16 |
| L348 | spad 1 | control | 15 | 42,986,081 | 43,015,962 | 29,881 | 30.507 | 53 |
| L349 | spad 1 | control | 15 | 43,030,496 | 43,033,386 | 2,890 | 8.267 | 4 |
| L350 | spad 1 | control | 15 | 43,039,843 | 43,046,645 | 6,802 | 19.246 | 15 |
| L351 | spad 1 | control | 15 | 43,067,386 | 43,077,859 | 10,473 | 8.301 | 11 |
| L352 | spad 1 | control | 15 | 43,169,599 | 43,190,634 | 21,035 | 17.578 | 23 |
| L353 | spad 1 | control | 15 | 43,370,328 | 43,421,008 | 50,680 | 16.922 | 42 |
| L354 | spad 1 | control | 15 | 43,442,769 | 43,742,353 | 299,584 | 419.598 | 583 |
| L355 | spad 1 | control | 15 | 44,735,057 | 44,758,921 | 23,864 | 23.558 | 54 |
| L356 | spad 1 | control | 15 | 49,576,068 | 49,596,745 | 20,677 | 32.630 | 223 |
| L357 | spad 1 | control | 18 | 52,671,433 | 52,732,926 | 61,493 | 11.156 | 29 |
| L358 | spad 1 | control | 18 | 53,044,281 | 53,046,777 | 2,496 | 13.417 | 10 |
| L359 | spad 1 | control | 18 | 53,559,124 | 53,566,246 | 7,122 | 10.209 | 15 |
| L360 | spad 1 | control | 18 | 53,781,314 | 53,793,714 | 12,400 | 8.484 | 7 |
| L361 | spad 1 | control | 18 | 54,837,703 | 55,109,600 | 271,897 | 349.942 | 212 |
| L362 | spad 1 | control | 18 | 56,718,731 | 56,736,741 | 18,010 | 10.946 | 24 |
| L363 | spad 1 | control | 18 | 56,788,472 | 57,242,277 | 453,805 | 188.867 | 193 |
| L364 | spad 1 | control | 20 | 11,829,767 | 11,845,014 | 15,247 | 23.446 | 147 |
| L365 | spad 1 | control | 20 | 11,884,672 | 11,888,595 | 3,923 | 8.378 | 16 |
| L366 | spad 1 | control | 20 | 12,020,854 | 12,042,494 | 21,640 | 13.421 | 63 |
| L367 | spad 1 | control | 20 | 12,115,299 | 12,121,629 | 6,330 | 8.447 | 29 |
| L368 | spad 1 | control | 20 | 12,183,232 | 12,196,814 | 13,582 | 9.883 | 24 |
| L369 | spad 1 | control | 20 | 12,984,598 | 13,001,031 | 16,433 | 11.327 | 29 |
| L370 | spad 1 | control | 20 | 13,070,874 | 13,112,504 | 41,630 | 11.104 | 91 |
| L371 | spad 1 | control | 20 | 13,316,819 | 13,327,304 | 10,485 | 9.045 | 17 |
| L372 | spad 1 | control | 20 | 13,561,261 | 13,580,142 | 18,881 | 9.688 | 41 |
| L373 | spad 1 | control | 20 | 13,728,681 | 13,739,606 | 10,925 | 8.443 | 22 |
| L374 | spad 1 | control | 20 | 13,977,622 | 13,987,331 | 9,709 | 9.455 | 27 |
| L375 | spad 1 | control | 20 | 14,169,955 | 14,178,094 | 8,139 | 7.833 | 23 |
| L376 | spad 1 | control | 20 | 14,247,784 | 14,261,413 | 13,629 | 8.878 | 27 |
| L377 | spad 1 | control | 20 | 14,315,593 | 14,321,349 | 5,756 | 10.658 | 16 |
| L378 | spad 1 | control | 20 | 14,714,370 | 14,722,233 | 7,863 | 7.669 | 15 |
| L379 | spad 1 | control | 20 | 15,682,083 | 15,686,873 | 4,790 | 8.332 | 16 |
| L380 | spad 1 | control | 20 | 15,937,830 | 15,945,814 | 7,984 | 7.632 | 22 |
| L381 | spad 1 | control | 20 | 16,126,187 | 16,134,176 | 7,989 | 9.666 | 24 |
| L382 | spad 1 | control | 20 | 16,150,198 | 16,245,264 | 95,066 | 9.475 | 60 |
| L383 | spad 1 | control | 20 | 16,258,629 | 16,278,746 | 20,117 | 11.967 | 59 |
| L384 | spad 1 | control | 20 | 16,317,889 | 16,372,645 | 54,756 | 11.688 | 84 |
| L385 | spad 1 | control | 20 | 16,492,631 | 16,497,574 | 4,943 | 8.569 | 13 |
| L386 | spad 1 | control | 20 | 17,083,456 | 17,094,048 | 10,592 | 8.525 | 15 |
| L387 | spad 1 | control | 20 | 17,305,638 | 17,322,653 | 17,015 | 7.703 | 22 |
| L388 | spad 1 | control | 20 | 17,349,922 | 17,361,490 | 11,568 | 9.544 | 18 |
| L389 | spad 1 | control | 20 | 17,512,690 | 17,526,929 | 14,239 | 8.365 | 28 |
| L390 | spad 1 | drought | 3 | 6,692,548 | 6,692,966 | 418 | 10.235 | 28 |
| L391 | spad 1 | drought | 3 | 20,365,702 | 20,742,565 | 376,863 | 45.093 | 264 |
| L392 | spad 1 | drought | 3 | 27,123,676 | 27,274,629 | 150,953 | 19.097 | 56 |
| L393 | spad 1 | drought | 3 | 27,483,069 | 27,556,975 | 73,906 | 21.582 | 61 |
| L394 | spad 1 | drought | 15 | 27,165,004 | 27,237,098 | 72,094 | 9.380 | 31 |
| L395 | spad 1 | drought | 15 | 27,438,822 | 27,490,733 | 51,911 | 11.627 | 30 |
| L396 | spad 1 | drought | 15 | 28,337,385 | 28,499,323 | 161,938 | 11.541 | 96 |
| L397 | spad 1 | drought | 15 | 28,532,042 | 28,628,295 | 96,253 | 12.616 | 60 |
| L398 | spad 1 | drought | 15 | 28,811,926 | 28,825,737 | 13,811 | 10.379 | 15 |
| L399 | spad 1 | drought | 15 | 28,826,680 | 28,846,010 | 19,330 | 7.917 | 20 |
| L400 | spad 1 | drought | 15 | 28,948,405 | 28,992,290 | 43,885 | 10.182 | 26 |
| L401 | spad 1 | drought | 15 | 29,412,623 | 29,443,257 | 30,634 | 7.589 | 21 |
| L402 | spad 1 | drought | 15 | 30,011,827 | 30,471,714 | 459,887 | 23.436 | 232 |
| L403 | spad 1 | drought | 15 | 30,534,900 | 30,561,189 | 26,289 | 11.683 | 31 |
| L404 | spad 1 | drought | 15 | 31,054,174 | 31,218,553 | 164,379 | 19.172 | 102 |
| L405 | spad 1 | drought | 15 | 31,535,972 | 31,560,355 | 24,383 | 10.957 | 19 |
| L406 | spad 1 | drought | 15 | 31,713,420 | 31,737,476 | 24,056 | 9.740 | 17 |
| L407 | spad 1 | drought | 15 | 31,925,683 | 31,998,030 | 72,347 | 11.783 | 44 |
| L408 | spad 1 | drought | 15 | 32,061,480 | 32,122,915 | 61,435 | 10.915 | 47 |
| L409 | spad 1 | drought | 15 | 32,232,428 | 32,289,668 | 57,240 | 9.945 | 30 |
| L410 | spad 1 | drought | 15 | 32,366,492 | 33,088,963 | 722,471 | 293.303 | 955 |
| L411 | spad 1 | drought | 15 | 35,836,517 | 35,848,066 | 11,549 | 12.713 | 46 |
| L412 | spad 1 | drought | 15 | 35,897,793 | 35,909,131 | 11,338 | 10.713 | 38 |
| L413 | spad 1 | drought | 15 | 35,943,120 | 35,957,682 | 14,562 | 8.004 | 28 |
| L414 | spad 1 | drought | 15 | 35,974,716 | 35,978,914 | 4,198 | 9.868 | 12 |
| L415 | spad 1 | drought | 15 | 35,979,604 | 36,033,761 | 54,157 | 10.833 | 92 |
| L416 | spad 1 | drought | 15 | 36,036,660 | 36,051,177 | 14,517 | 23.704 | 67 |
| L417 | spad 1 | drought | 15 | 36,082,495 | 36,123,563 | 41,068 | 14.907 | 77 |
| L418 | spad 1 | drought | 15 | 36,151,331 | 36,162,900 | 11,569 | 7.528 | 36 |
| L419 | spad 1 | drought | 15 | 36,178,329 | 36,180,476 | 2,147 | 9.534 | 13 |
| L420 | spad 1 | drought | 15 | 36,369,689 | 36,374,606 | 4,917 | 11.589 | 29 |
| L421 | spad 1 | drought | 15 | 36,399,231 | 36,404,630 | 5,399 | 9.045 | 27 |
| L422 | spad 1 | drought | 15 | 36,475,296 | 36,579,346 | 104,050 | 109.969 | 485 |
| L423 | spad 1 | drought | 15 | 37,439,569 | 37,474,995 | 35,426 | 14.605 | 45 |
| L424 | spad 1 | drought | 15 | 37,661,760 | 37,665,875 | 4,115 | 10.458 | 14 |
| L425 | spad 1 | drought | 15 | 38,512,109 | 38,555,000 | 42,891 | 12.130 | 87 |
| L426 | spad 1 | drought | 15 | 38,782,415 | 38,842,217 | 59,802 | 17.829 | 91 |
| L427 | spad 1 | drought | 15 | 38,891,229 | 39,347,957 | 456,728 | 79.527 | 1,211 |
| L428 | spad 1 | drought | 15 | 39,392,391 | 39,432,804 | 40,413 | 15.793 | 40 |
| L429 | spad 1 | drought | 15 | 39,453,691 | 39,480,273 | 26,582 | 9.200 | 29 |
| L430 | spad 1 | drought | 15 | 40,308,041 | 40,328,177 | 20,136 | 14.085 | 51 |
| L431 | spad 1 | drought | 15 | 40,416,148 | 40,431,716 | 15,568 | 8.618 | 26 |
| L432 | spad 1 | drought | 15 | 40,529,322 | 40,538,617 | 9,295 | 7.440 | 17 |
| L433 | spad 1 | drought | 15 | 40,567,163 | 40,579,284 | 12,121 | 7.884 | 20 |
| L434 | spad 1 | drought | 15 | 41,062,450 | 41,071,594 | 9,144 | 10.341 | 29 |
| L435 | spad 1 | drought | 15 | 41,084,517 | 41,095,344 | 10,827 | 7.365 | 28 |
| L436 | spad 1 | drought | 15 | 41,283,019 | 41,286,288 | 3,269 | 8.206 | 27 |
| L437 | spad 1 | drought | 15 | 41,302,519 | 41,310,471 | 7,952 | 17.132 | 33 |
| L438 | spad 1 | drought | 15 | 43,442,769 | 43,480,071 | 37,302 | 14.205 | 84 |
| L439 | spad 2 | control | 3 | 6,650,700 | 6,652,489 | 1,789 | 5.722 | 11 |
| L440 | spad 2 | control | 9 | 40,319,228 | 40,366,448 | 47,220 | 8.920 | 14 |
| L441 | spad 2 | control | 9 | 40,502,435 | 40,594,253 | 91,818 | 23.887 | 46 |
| L442 | spad 2 | control | 9 | 41,565,358 | 41,791,516 | 226,158 | 62.430 | 282 |
| L443 | spad 2 | control | 10 | 26,183,048 | 26,183,316 | 268 | 9.301 | 4 |
| L444 | spad 2 | control | 17 | 17,907,944 | 17,983,801 | 75,857 | 7.009 | 62 |
| L445 | spad 2 | control | 17 | 19,073,325 | 19,081,663 | 8,338 | 8.993 | 10 |
| L446 | spad 2 | control | 17 | 27,206,153 | 27,234,278 | 28,125 | 7.593 | 10 |
| L447 | spad 2 | control | 17 | 28,735,475 | 28,748,599 | 13,124 | 8.025 | 7 |
| L448 | spad 2 | control | 17 | 29,652,658 | 29,716,779 | 64,121 | 14.212 | 32 |
| L449 | spad 2 | control | 17 | 33,384,174 | 33,388,990 | 4,816 | 8.611 | 17 |
| L450 | spad 2 | control | 17 | 37,987,997 | 37,991,466 | 3,469 | 8.884 | 23 |
| L451 | spad 2 | control | 17 | 38,074,587 | 38,080,456 | 5,869 | 8.148 | 21 |
| L452 | spad 2 | control | 18 | 29,659,642 | 29,659,965 | 323 | 12.557 | 12 |
| L453 | spad 2 | control | 19 | 29,621,058 | 29,836,786 | 215,728 | 39.877 | 807 |
| L454 | spad 2 | drought | 9 | 5,839,026 | 5,839,057 | 31 | 7.562 | 3 |
| L455 | spad 2 | drought | 10 | 19,953,036 | 19,953,246 | 210 | 34.814 | 17 |
| L456 | spad 2 | drought | 13 | 28,273,646 | 28,355,671 | 82,025 | 9.875 | 46 |
| L457 | spad 2 | drought | 15 | 11,481,024 | 11,541,024 | 60,000 | 10.453 | 34 |
| L458 | spad 2 | drought | 15 | 15,750,608 | 15,806,917 | 56,309 | 10.126 | 44 |
| L459 | spad 2 | drought | 15 | 26,927,629 | 27,047,637 | 120,008 | 10.485 | 49 |
| L460 | spad 2 | drought | 15 | 27,150,872 | 27,713,670 | 562,798 | 28.155 | 220 |
| L461 | spad 2 | drought | 15 | 27,783,491 | 27,894,036 | 110,545 | 15.056 | 31 |
| L462 | spad 2 | drought | 15 | 28,047,204 | 28,084,204 | 37,000 | 11.540 | 18 |
| L463 | spad 2 | drought | 15 | 28,379,376 | 28,497,896 | 118,520 | 34.102 | 76 |
| L464 | spad 2 | drought | 15 | 28,783,691 | 28,825,737 | 42,046 | 13.059 | 40 |
| L465 | spad 2 | drought | 15 | 28,826,680 | 28,846,010 | 19,330 | 13.859 | 20 |
| L466 | spad 2 | drought | 15 | 28,948,405 | 28,991,018 | 42,613 | 15.990 | 24 |
| L467 | spad 2 | drought | 15 | 29,048,460 | 29,076,308 | 27,848 | 7.786 | 16 |
| L468 | spad 2 | drought | 15 | 29,164,232 | 29,215,361 | 51,129 | 24.563 | 34 |
| L469 | spad 2 | drought | 15 | 29,395,891 | 29,454,677 | 58,786 | 17.901 | 41 |
| L470 | spad 2 | drought | 15 | 29,467,464 | 29,554,399 | 86,935 | 15.798 | 53 |
| L471 | spad 2 | drought | 15 | 30,011,827 | 30,188,278 | 176,451 | 20.205 | 40 |
| L472 | spad 2 | drought | 15 | 30,414,113 | 30,547,221 | 133,108 | 27.904 | 82 |
| L473 | spad 2 | drought | 15 | 30,906,515 | 30,912,064 | 5,549 | 7.447 | 11 |
| L474 | spad 2 | drought | 15 | 31,052,136 | 31,195,942 | 143,806 | 42.997 | 94 |
| L475 | spad 2 | drought | 15 | 31,814,849 | 31,988,310 | 173,461 | 34.044 | 97 |
| L476 | spad 2 | drought | 15 | 32,096,456 | 32,122,915 | 26,459 | 8.007 | 22 |
| L477 | spad 2 | drought | 15 | 32,181,117 | 32,201,763 | 20,646 | 13.093 | 21 |
| L478 | spad 2 | drought | 15 | 32,232,428 | 33,431,647 | 1,199,219 | 508.680 | 1,595 |
| L479 | spad 2 | drought | 15 | 37,356,773 | 37,365,741 | 8,968 | 7.432 | 12 |
| L480 | spad 2 | drought | 15 | 37,386,135 | 37,425,180 | 39,045 | 10.540 | 39 |
| L481 | spad 2 | drought | 15 | 37,439,569 | 37,489,767 | 50,198 | 27.176 | 68 |
| L482 | spad 2 | drought | 15 | 37,546,156 | 37,698,383 | 152,227 | 38.314 | 153 |
| L483 | spad 2 | drought | 15 | 37,919,068 | 37,944,071 | 25,003 | 10.815 | 21 |
| L484 | spad 2 | drought | 15 | 38,394,263 | 38,412,640 | 18,377 | 8.216 | 12 |
| L485 | spad 2 | drought | 15 | 38,436,955 | 38,491,980 | 55,025 | 7.503 | 14 |
| L486 | spad 2 | drought | 15 | 38,492,791 | 38,507,157 | 14,366 | 21.597 | 36 |
| L487 | spad 2 | drought | 15 | 38,543,714 | 39,345,824 | 802,110 | 315.834 | 1,626 |
| L488 | spad 2 | drought | 15 | 40,239,787 | 40,427,018 | 187,231 | 41.418 | 300 |
| L489 | spad 2 | drought | 15 | 40,518,131 | 40,639,779 | 121,648 | 39.912 | 190 |
| L490 | spad 2 | drought | 15 | 41,009,046 | 41,070,497 | 61,451 | 24.822 | 74 |
| L491 | spad 2 | drought | 15 | 41,158,861 | 41,160,052 | 1,191 | 7.864 | 12 |
| L492 | spad 2 | drought | 15 | 41,162,710 | 41,172,970 | 10,260 | 8.984 | 18 |
| L493 | spad 2 | drought | 15 | 41,226,753 | 41,249,643 | 22,890 | 12.959 | 26 |
| L494 | spad 2 | drought | 15 | 41,277,496 | 41,277,699 | 203 | 8.444 | 7 |
| L495 | spad 2 | drought | 15 | 41,278,468 | 41,310,471 | 32,003 | 48.039 | 129 |
| L496 | spad 2 | drought | 15 | 41,444,327 | 41,473,229 | 28,902 | 16.030 | 64 |
| L497 | spad 2 | drought | 15 | 41,518,128 | 41,541,877 | 23,749 | 16.804 | 59 |
| L498 | spad 2 | drought | 15 | 42,005,394 | 42,014,232 | 8,838 | 10.513 | 11 |
| L499 | spad 2 | drought | 15 | 42,285,577 | 42,306,075 | 20,498 | 8.276 | 22 |
| L500 | spad 2 | drought | 15 | 42,308,927 | 42,314,855 | 5,928 | 11.292 | 22 |
| L501 | spad 2 | drought | 15 | 42,997,500 | 43,015,962 | 18,462 | 18.542 | 37 |
| L502 | spad 2 | drought | 15 | 43,039,843 | 43,046,645 | 6,802 | 12.631 | 15 |
| L503 | spad 2 | drought | 15 | 43,068,676 | 43,077,859 | 9,183 | 7.730 | 8 |
| L504 | spad 2 | drought | 15 | 43,383,435 | 43,421,008 | 37,573 | 7.676 | 36 |
| L505 | spad 2 | drought | 15 | 43,442,769 | 43,541,528 | 98,759 | 123.589 | 295 |
| L506 | spad 2 | drought | 15 | 43,877,371 | 43,883,798 | 6,427 | 12.584 | 15 |
| L507 | spad 2 | drought | 18 | 56,184,396 | 56,199,808 | 15,412 | 23.056 | 21 |
| L508 | spad 2 | drought | 19 | 38,916,364 | 38,940,881 | 24,517 | 32.944 | 52 |
| L509 | spad 2 | drought | 19 | 39,387,573 | 39,435,228 | 47,655 | 34.591 | 64 |
| L510 | spad 2 | drought | 19 | 39,846,541 | 39,849,371 | 2,830 | 47.653 | 88 |
| L511 | spad 2 | drought | 20 | 11,760,335 | 18,731,895 | 6,971,560 | 4,628.680 | 12,165 |
| L512 | thousand seed weight | control | 10 | 9,120,664 | 9,129,770 | 9,106 | 11.546 | 16 |
| L513 | thousand seed weight | control | 10 | 10,235,035 | 10,298,079 | 63,044 | 8.742 | 30 |
| L514 | thousand seed weight | control | 10 | 10,732,484 | 11,014,380 | 281,896 | 39.767 | 272 |
| L515 | thousand seed weight | control | 10 | 37,423,919 | 37,447,974 | 24,055 | 15.446 | 30 |
| L516 | thousand seed weight | control | 17 | 15,643,924 | 15,701,010 | 57,086 | 9.367 | 26 |
| L517 | thousand seed weight | control | 17 | 15,905,817 | 16,035,187 | 129,370 | 23.866 | 54 |
| L518 | thousand seed weight | control | 17 | 16,487,972 | 16,620,613 | 132,641 | 12.048 | 43 |
| L519 | thousand seed weight | control | 17 | 16,688,443 | 16,785,207 | 96,764 | 11.213 | 33 |
| L520 | thousand seed weight | control | 17 | 16,852,479 | 16,976,611 | 124,132 | 9.118 | 25 |
| L521 | thousand seed weight | control | 17 | 17,166,388 | 17,235,690 | 69,302 | 9.148 | 19 |
| L522 | thousand seed weight | control | 17 | 17,318,582 | 17,366,868 | 48,286 | 9.119 | 19 |
| L523 | thousand seed weight | control | 17 | 17,385,069 | 17,430,098 | 45,029 | 8.948 | 13 |
| L524 | thousand seed weight | control | 17 | 17,793,692 | 18,075,275 | 281,583 | 83.207 | 202 |
| L525 | thousand seed weight | control | 17 | 24,043,542 | 24,146,212 | 102,670 | 39.235 | 32 |
| L526 | thousand seed weight | control | 17 | 30,077,477 | 30,124,673 | 47,196 | 15.070 | 18 |
| L527 | thousand seed weight | control | 17 | 30,209,425 | 30,231,532 | 22,107 | 9.103 | 9 |
| L528 | thousand seed weight | control | 17 | 30,638,267 | 30,706,286 | 68,019 | 14.157 | 11 |
| L529 | thousand seed weight | control | 17 | 31,076,503 | 31,171,653 | 95,150 | 12.570 | 28 |
| L530 | thousand seed weight | control | 17 | 31,212,710 | 31,254,024 | 41,314 | 20.234 | 15 |
| L531 | thousand seed weight | control | 17 | 31,473,338 | 31,517,367 | 44,029 | 12.773 | 11 |
| L532 | thousand seed weight | control | 17 | 31,569,795 | 31,609,018 | 39,223 | 21.258 | 14 |
| L533 | thousand seed weight | control | 17 | 31,805,346 | 32,006,307 | 200,961 | 31.686 | 53 |
| L534 | thousand seed weight | control | 17 | 32,761,674 | 32,946,028 | 184,354 | 50.474 | 46 |
| L535 | thousand seed weight | control | 17 | 33,389,105 | 33,390,778 | 1,673 | 9.031 | 4 |
| L536 | thousand seed weight | control | 17 | 34,893,588 | 35,223,183 | 329,595 | 451.732 | 518 |
| L537 | thousand seed weight | control | 19 | 8,444,263 | 8,492,601 | 48,338 | 24.114 | 111 |
| L538 | thousand seed weight | control | 19 | 9,306,656 | 9,388,142 | 81,486 | 9.969 | 30 |
| L539 | thousand seed weight | control | 19 | 11,036,302 | 11,604,613 | 568,311 | 24.216 | 92 |
| L540 | thousand seed weight | control | 19 | 13,077,409 | 13,129,287 | 51,878 | 9.989 | 12 |
| L541 | thousand seed weight | control | 19 | 14,619,886 | 14,794,601 | 174,715 | 11.137 | 56 |
| L542 | thousand seed weight | control | 19 | 16,612,204 | 16,655,755 | 43,551 | 8.816 | 23 |
| L543 | thousand seed weight | control | 19 | 28,099,916 | 28,110,076 | 10,160 | 12.349 | 29 |
| L544 | thousand seed weight | drought | 3 | 32,223,075 | 32,263,786 | 40,711 | 22.357 | 52 |
| L545 | thousand seed weight | drought | 3 | 32,458,185 | 32,460,760 | 2,575 | 8.990 | 53 |
| L546 | thousand seed weight | drought | 3 | 32,494,197 | 32,495,992 | 1,795 | 20.817 | 40 |
| L547 | thousand seed weight | drought | 3 | 32,503,277 | 32,504,325 | 1,048 | 11.310 | 12 |
| L548 | thousand seed weight | drought | 3 | 33,186,239 | 33,209,538 | 23,299 | 8.133 | 27 |
| L549 | thousand seed weight | drought | 10 | 10,135,619 | 10,186,972 | 51,353 | 18.578 | 28 |
| L550 | thousand seed weight | drought | 10 | 10,223,320 | 10,264,665 | 41,345 | 18.829 | 19 |
| L551 | thousand seed weight | drought | 10 | 10,364,168 | 10,412,727 | 48,559 | 28.110 | 47 |
| L552 | thousand seed weight | drought | 10 | 10,524,183 | 10,570,123 | 45,940 | 11.391 | 36 |
| L553 | thousand seed weight | drought | 10 | 10,732,484 | 12,029,454 | 1,296,970 | 401.549 | 1,300 |
| L554 | thousand seed weight | drought | 10 | 18,885,278 | 18,946,642 | 61,364 | 11.599 | 10 |
| L555 | thousand seed weight | drought | 10 | 21,475,944 | 21,512,638 | 36,694 | 9.932 | 11 |
| L556 | thousand seed weight | drought | 10 | 22,606,695 | 23,322,133 | 715,438 | 147.786 | 469 |
| L557 | thousand seed weight | drought | 10 | 24,221,887 | 29,294,180 | 5,072,293 | 1,237.337 | 4,894 |
| L558 | thousand seed weight | drought | 10 | 37,331,831 | 37,479,201 | 147,370 | 148.113 | 164 |
| L559 | thousand seed weight | drought | 15 | 28,811,926 | 28,825,737 | 13,811 | 7.385 | 15 |
| L560 | thousand seed weight | drought | 15 | 30,281,278 | 30,326,160 | 44,882 | 15.295 | 30 |
| L561 | thousand seed weight | drought | 15 | 31,402,226 | 31,424,237 | 22,011 | 9.152 | 22 |
| L562 | thousand seed weight | drought | 15 | 32,368,739 | 32,985,937 | 617,198 | 81.737 | 767 |
| L563 | thousand seed weight | drought | 15 | 35,974,580 | 35,978,914 | 4,334 | 8.728 | 13 |
| L564 | thousand seed weight | drought | 15 | 36,036,660 | 36,051,046 | 14,386 | 17.548 | 66 |
| L565 | thousand seed weight | drought | 15 | 36,178,329 | 36,180,476 | 2,147 | 7.290 | 13 |
| L566 | thousand seed weight | drought | 15 | 36,476,913 | 36,502,357 | 25,444 | 25.923 | 133 |
| L567 | thousand seed weight | drought | 15 | 38,830,000 | 38,842,217 | 12,217 | 7.403 | 21 |
| L568 | thousand seed weight | drought | 15 | 38,993,232 | 39,002,565 | 9,333 | 14.764 | 49 |
| L569 | thousand seed weight | drought | 15 | 39,017,839 | 39,036,892 | 19,053 | 12.897 | 83 |
| L570 | thousand seed weight | drought | 15 | 39,154,040 | 39,184,538 | 30,498 | 8.298 | 64 |
| L571 | thousand seed weight | drought | 15 | 39,202,447 | 39,234,086 | 31,639 | 16.785 | 100 |
| L572 | thousand seed weight | drought | 15 | 39,306,157 | 39,347,957 | 41,800 | 25.045 | 117 |
| L573 | thousand seed weight | drought | 15 | 39,392,391 | 39,432,804 | 40,413 | 11.143 | 40 |
| L574 | thousand seed weight | drought | 15 | 41,302,718 | 41,307,545 | 4,827 | 10.297 | 28 |
| L575 | thousand seed weight | drought | 15 | 51,078,962 | 51,096,378 | 17,416 | 19.283 | 52 |
| L576 | thousand seed weight | drought | 15 | 51,489,816 | 51,500,354 | 10,538 | 7.225 | 24 |
| L577 | thousand seed weight | drought | 15 | 51,601,949 | 51,612,745 | 10,796 | 8.698 | 17 |
| L578 | thousand seed weight | drought | 15 | 51,647,432 | 51,672,708 | 25,276 | 10.683 | 23 |
| L579 | yield | control | 9 | 14,264,383 | 14,264,673 | 290 | 5.644 | 6 |
| L580 | yield | control | 12 | 8,308,619 | 8,308,754 | 135 | 5.665 | 10 |
| L581 | yield | control | 14 | 17,423,935 | 17,423,984 | 49 | 5.378 | 7 |
| L582 | yield | control | 14 | 39,804,905 | 39,804,930 | 25 | 6.832 | 5 |
| L583 | yield | drought | 2 | 33,111,434 | 33,111,439 | 5 | 6.075 | 3 |
| L584 | yield | drought | 6 | 43,413,410 | 43,413,653 | 243 | 8.355 | 11 |
| L585 | yield | drought | 10 | 11,274,166 | 11,274,986 | 820 | 5.664 | 4 |
| L586 | yield | drought | 14 | 26,859,860 | 26,860,052 | 192 | 5.754 | 9 |
| L587 | yield | drought | 15 | 36,507,650 | 36,514,657 | 7,007 | 7.568 | 31 |
| L588 | yield | drought | 17 | 20,988,080 | 20,988,184 | 104 | 7.815 | 4 |
| L589 | yield | drought | 17 | 32,719,854 | 32,719,858 | 4 | 6.953 | 3 |

Supplementary table 6: Significant hits in the local score GWAS approach for all traits. Identified using a Lindley value of xi = 2.

| trait | control | drought | total |
| --- | --- | --- | --- |
| beginning of flowering | 3 | 11 | 14 |
| end of flowering | 10 | 2 | 12 |
| maturity time | 65 | 7 | 72 |
| oil content | 47 | 11 | 58 |
| plant height | 13 | 14 | 27 |
| pods per plant | 66 | 11 | 77 |
| protein content | 31 | 10 | 41 |
| seeds per plot | 8 | 14 | 22 |
| spad 1 | 66 | 49 | 115 |
| spad 2 | 15 | 58 | 73 |
| thousand seed weight | 32 | 35 | 67 |
| yield | 4 | 7 | 11 |

Supplementary table 7: Significant hits in the local score GWAS approach for all chromosomes. Identified using a Lindley value of xi = 2.

| chromosome | control | drought | total |
| --- | --- | --- | --- |
| 1 | 17 | 2 | 19 |
| 2 | 2 | 2 | 4 |
| 3 | 46 | 14 | 60 |
| 4 | 20 | 2 | 22 |
| 5 | 0 | 1 | 1 |
| 6 | 25 | 3 | 28 |
| 7 | 3 | 3 | 6 |
| 8 | 9 | 1 | 10 |
| 9 | 13 | 9 | 22 |
| 10 | 6 | 13 | 19 |
| 11 | 7 | 2 | 9 |
| 12 | 3 | 4 | 7 |
| 13 | 3 | 10 | 13 |
| 14 | 3 | 2 | 5 |
| 15 | 106 | 135 | 241 |
| 16 | 4 | 1 | 5 |
| 17 | 32 | 6 | 38 |
| 18 | 22 | 6 | 28 |
| 19 | 10 | 9 | 19 |
| 20 | 29 | 4 | 33 |

Supplementary table 8: Significant hits in the local score GWAS defined based on an LD threshold of r=0.2.

| locus_id | trait | condition | chromosome | start | end | a1freq | effect | peak_log10p | gen_var_pct |
| --- | --- | --- | --- | --- | --- | --- | --- | --- | --- |
| LD001 | beginning of flowering | control | 13 | 516,345 | 516,466 | 0.0346154 | 1.830 | 2.97454 |  |
| LD002 | beginning of flowering | control | 18 | 23,685,567 | 23,685,851 | 0.0500000 | -1.160 | 2.61437 |  |
| LD003 | beginning of flowering | control | 19 | 4,478,022 | 4,478,311 | 0.0384615 | -1.239 | 3.13945 |  |
| LD004 | beginning of flowering | drought | 3 | 39,206,831 | 39,218,487 | 0.0615385 | 0.997 | 3.49676 |  |
| LD005 | beginning of flowering | drought | 3 | 39,865,501 | 39,900,825 | 0.0500000 | 1.240 | 4.19962 |  |
| LD006 | beginning of flowering | drought | 4 | 26,549,524 | 26,549,762 | 0.0423077 | 0.958 | 2.56888 |  |
| LD007 | beginning of flowering | drought | 7 | 19,327,362 | 20,147,270 | 0.3269230 | 0.455 | 3.60136 |  |
| LD008 | beginning of flowering | drought | 15 | 12,669,336 | 12,686,629 | 0.1884620 | -0.598 | 3.46162 |  |
| LD009 | beginning of flowering | drought | 16 | 5,887,092 | 5,889,442 | 0.0653846 | 0.740 | 2.62209 |  |
| LD010 | beginning of flowering | drought | 18 | 17,104,376 | 17,104,598 | 0.0461538 | 1.051 | 3.17157 |  |
| LD011 | beginning of flowering | drought | 18 | 19,357,592 | 19,600,380 | 0.3384620 | -0.650 | 3.59377 |  |
| LD012 | end of flowering | control | 1 | 44,075,279 | 44,319,462 | 0.1038460 | 1.307 | 4.86933 | 5.09 |
| LD013 | end of flowering | control | 3 | 8,229,764 | 8,237,127 | 0.0923077 | -1.243 | 3.05839 | 4.15 |
| LD014 | end of flowering | control | 3 | 10,099,038 | 10,130,906 | 0.0615385 | -1.756 | 3.10949 | 5.71 |
| LD015 | end of flowering | control | 9 | 34,965,676 | 34,965,722 | 0.0423077 | -1.782 | 2.83744 | 4.12 |
| LD016 | end of flowering | control | 16 | 29,747,633 | 30,280,990 | 0.0884615 | -1.124 | 3.24177 | 3.27 |
| LD017 | end of flowering | control | 18 | 594,496 | 817,419 | 0.1038460 | -1.533 | 3.35442 | 7.01 |
| LD018 | end of flowering | control | 18 | 6,863,244 | 6,863,407 | 0.0384615 | 2.678 | 4.41131 | 8.50 |
| LD019 | end of flowering | drought | 4 | 51,007,966 | 51,008,189 | 0.0423077 | -1.452 | 3.20437 | 15.11 |
| LD020 | end of flowering | drought | 13 | 26,750,704 | 26,750,743 | 0.0384615 | -1.414 | 2.57393 | 13.08 |
| LD021 | maturity time | control | 4 | 15,372,765 | 15,409,422 | 0.2461540 | 0.906 | 4.10609 | 7.07 |
| LD022 | maturity time | control | 4 | 17,364,282 | 17,765,923 | 0.2346150 | 0.897 | 3.86107 | 6.70 |
| LD023 | maturity time | control | 4 | 21,050,779 | 21,609,583 | 0.2269230 | 1.006 | 4.42544 | 8.23 |
| LD024 | maturity time | control | 4 | 22,194,638 | 22,985,944 | 0.2269230 | 1.002 | 4.74956 | 8.18 |
| LD025 | maturity time | control | 4 | 24,027,598 | 24,039,290 | 0.2307690 | 0.980 | 4.01390 | 7.90 |
| LD026 | maturity time | control | 4 | 49,597,029 | 49,598,697 | 0.0615385 | -1.337 | 3.60143 | 4.79 |
| LD027 | maturity time | control | 4 | 50,215,277 | 50,368,332 | 0.0500000 | -1.528 | 3.45065 | 5.15 |
| LD028 | maturity time | control | 4 | 50,907,458 | 50,911,509 | 0.0615385 | -1.235 | 3.54845 | 4.08 |
| LD029 | maturity time | control | 8 | 24,988,800 | 25,005,423 | 0.1423080 | -0.970 | 3.50888 | 5.32 |
| LD030 | maturity time | control | 8 | 25,699,835 | 26,081,192 | 0.1115380 | -1.060 | 3.44076 | 5.16 |
| LD031 | maturity time | control | 8 | 29,724,572 | 29,749,847 | 0.1461540 | -1.030 | 3.95387 | 6.14 |
| LD032 | maturity time | control | 8 | 34,183,032 | 34,222,068 | 0.1153850 | -1.054 | 3.23438 | 5.26 |
| LD033 | maturity time | control | 8 | 34,752,261 | 34,768,580 | 0.1384620 | -1.045 | 3.18635 | 6.04 |
| LD034 | maturity time | control | 10 | 9,125,409 | 9,151,499 | 0.1076920 | -1.093 | 3.45212 | 5.33 |
| LD035 | maturity time | control | 11 | 31,145,096 | 31,145,364 | 0.0461538 | -1.239 | 2.74779 | 3.13 |
| LD036 | maturity time | control | 15 | 17,156,567 | 17,575,865 | 0.4500000 | -0.507 | 3.06310 | 2.95 |
| LD037 | maturity time | control | 15 | 18,298,703 | 18,391,561 | 0.4653850 | -0.488 | 2.85518 | 2.74 |
| LD038 | maturity time | control | 15 | 20,544,221 | 21,271,778 | 0.0423077 | -2.012 | 4.29309 | 7.61 |
| LD039 | maturity time | control | 15 | 22,111,242 | 22,405,993 | 0.0500000 | -1.951 | 5.05870 | 8.39 |
| LD040 | maturity time | control | 15 | 22,990,408 | 25,936,487 | 0.0384615 | -2.351 | 5.68232 | 9.49 |
| LD041 | maturity time | control | 15 | 30,663,228 | 30,722,376 | 0.0423077 | -2.095 | 4.64385 | 8.25 |
| LD042 | maturity time | control | 15 | 33,220,717 | 33,893,813 | 0.0500000 | -1.951 | 5.05870 | 8.39 |
| LD043 | maturity time | control | 15 | 35,077,919 | 37,084,997 | 0.0461538 | -2.277 | 5.95312 | 10.60 |
| LD044 | maturity time | control | 15 | 37,689,817 | 38,077,072 | 0.0461538 | -1.851 | 4.71931 | 7.00 |
| LD045 | maturity time | control | 15 | 40,779,162 | 48,637,470 | 0.0692308 | -1.733 | 6.75052 | 8.98 |
| LD046 | maturity time | control | 15 | 51,887,648 | 51,890,442 | 0.0461538 | -2.153 | 4.27227 | 9.47 |
| LD047 | maturity time | control | 20 | 11,760,335 | 19,024,624 | 0.0846154 | 2.230 | 6.03684 | 17.88 |
| LD048 | maturity time | drought | 1 | 25,732,326 | 25,732,384 | 0.0423077 | -1.592 | 2.79184 | 5.07 |
| LD049 | maturity time | drought | 6 | 29,060,180 | 29,060,433 | 0.0384615 | 2.057 | 3.21665 | 7.73 |
| LD050 | maturity time | drought | 9 | 37,931,751 | 38,062,137 | 0.0961538 | 1.666 | 4.57742 | 11.91 |
| LD051 | maturity time | drought | 9 | 49,926,602 | 49,962,875 | 0.3346150 | 0.805 | 3.33938 | 7.12 |
| LD052 | maturity time | drought | 19 | 31,500,692 | 31,500,773 | 0.0423077 | -1.554 | 2.55617 | 4.83 |
| LD053 | maturity time | drought | 20 | 9,348,260 | 9,348,410 | 0.0346154 | 2.020 | 3.63909 | 6.73 |
| LD054 | oil content | control | 1 | 4,597,738 | 4,986,683 | 0.3730770 | 0.165 | 3.07578 | 1.11 |
| LD055 | oil content | control | 1 | 27,329,058 | 27,336,447 | 0.0615385 | -0.387 | 2.72623 | 1.50 |
| LD056 | oil content | control | 7 | 11,174,751 | 14,216,683 | 0.0500000 | -0.582 | 4.41077 | 2.80 |
| LD057 | oil content | control | 7 | 38,593,873 | 38,648,428 | 0.0500000 | -0.527 | 3.89119 | 2.29 |
| LD058 | oil content | control | 9 | 5,266,359 | 5,315,673 | 0.0384615 | 0.542 | 3.51013 | 1.89 |
| LD059 | oil content | control | 9 | 47,060,357 | 47,078,034 | 0.0653846 | 0.365 | 2.93817 | 1.42 |
| LD060 | oil content | control | 11 | 33,033,557 | 33,695,415 | 0.0423077 | 0.598 | 4.03973 | 2.52 |
| LD061 | oil content | control | 11 | 34,998,904 | 35,444,380 | 0.0500000 | 0.509 | 4.38097 | 2.14 |
| LD062 | oil content | control | 12 | 34,475,217 | 34,523,767 | 0.4615380 | 0.168 | 4.01967 | 1.22 |
| LD063 | oil content | control | 15 | 17,269,736 | 21,318,007 | 0.4307690 | -0.196 | 4.68380 | 1.64 |
| LD064 | oil content | control | 15 | 24,108,432 | 24,370,255 | 0.0615385 | -0.448 | 3.30032 | 2.01 |
| LD065 | oil content | control | 15 | 25,779,634 | 25,977,888 | 0.0384615 | -0.636 | 3.23256 | 2.60 |
| LD066 | oil content | control | 15 | 33,787,883 | 33,795,038 | 0.4500000 | -0.200 | 3.63050 | 1.72 |
| LD067 | oil content | control | 15 | 40,816,926 | 41,714,736 | 0.0500000 | -0.520 | 3.99370 | 2.23 |
| LD068 | oil content | control | 15 | 42,457,071 | 43,239,138 | 0.0538462 | -0.536 | 3.91820 | 2.55 |
| LD069 | oil content | control | 15 | 43,853,922 | 43,858,425 | 0.0538462 | -0.432 | 3.11129 | 1.66 |
| LD070 | oil content | control | 15 | 44,768,870 | 44,859,447 | 0.0615385 | -0.425 | 3.58006 | 1.81 |
| LD071 | oil content | control | 15 | 45,648,513 | 45,780,145 | 0.0615385 | -0.425 | 3.58006 | 1.81 |
| LD072 | oil content | control | 15 | 47,654,991 | 48,585,191 | 0.0538462 | -0.540 | 3.61909 | 2.59 |
| LD073 | oil content | control | 15 | 53,359,497 | 53,372,480 | 0.0615385 | 0.323 | 2.89667 | 1.05 |
| LD074 | oil content | control | 17 | 37,680,315 | 37,680,399 | 0.0461538 | -0.442 | 2.88272 | 1.49 |
| LD075 | oil content | control | 18 | 55,922,013 | 56,386,511 | 0.4076920 | 0.207 | 3.62443 | 1.80 |
| LD076 | oil content | control | 20 | 11,760,335 | 19,025,172 | 0.1153850 | -0.683 | 6.49547 | 8.27 |
| LD077 | oil content | drought | 8 | 35,779,442 | 35,779,495 | 0.0461538 | -0.610 | 3.81557 | 4.31 |
| LD078 | oil content | drought | 9 | 17,474,520 | 17,474,750 | 0.0307692 | -0.835 | 4.76964 | 5.47 |
| LD079 | oil content | drought | 11 | 9,062,145 | 9,074,203 | 0.0846154 | 0.372 | 3.38398 | 2.83 |
| LD080 | oil content | drought | 11 | 23,451,018 | 23,536,457 | 0.0500000 | -0.505 | 3.17302 | 3.19 |
| LD081 | oil content | drought | 13 | 218,723 | 511,528 | 0.3730770 | 0.195 | 3.30424 | 2.35 |
| LD082 | oil content | drought | 13 | 1,720,909 | 1,727,325 | 0.1807690 | 0.251 | 3.36215 | 2.46 |
| LD083 | oil content | drought | 13 | 9,215,748 | 9,288,033 | 0.1076920 | 0.336 | 3.26531 | 2.86 |
| LD084 | oil content | drought | 18 | 33,351,727 | 33,351,957 | 0.0307692 | -0.895 | 4.75072 | 6.28 |
| LD085 | oil content | drought | 19 | 39,387,499 | 39,736,201 | 0.0500000 | -0.750 | 5.16295 | 7.02 |
| LD086 | oil content | drought | 20 | 11,760,335 | 17,539,251 | 0.0692308 | -0.976 | 5.09158 | 16.15 |
| LD087 | plant height | control | 6 | 13,366,669 | 13,825,998 | 0.0769231 | 3.068 | 5.48660 | 6.49 |
| LD088 | plant height | control | 6 | 14,444,185 | 15,198,110 | 0.0807692 | 2.582 | 5.03359 | 4.81 |
| LD089 | plant height | control | 13 | 20,951,466 | 21,075,132 | 0.0538462 | -2.815 | 3.45551 | 3.92 |
| LD090 | plant height | control | 17 | 29,652,658 | 29,716,779 | 0.1038460 | 1.994 | 3.81648 | 3.59 |
| LD091 | plant height | control | 17 | 36,049,689 | 36,058,638 | 0.3576920 | -1.144 | 3.08605 | 2.92 |
| LD092 | plant height | control | 18 | 56,351,812 | 56,613,400 | 0.3423080 | 1.191 | 4.16369 | 3.10 |
| LD093 | plant height | drought | 2 | 41,840,013 | 41,975,282 | 0.0461538 | -2.008 | 3.35690 | 3.63 |
| LD094 | plant height | drought | 3 | 24,176,838 | 24,182,283 | 0.0384615 | 2.499 | 3.29105 | 4.72 |
| LD095 | plant height | drought | 5 | 37,500,975 | 37,505,469 | 0.0807692 | 1.339 | 2.75252 | 2.72 |
| LD096 | plant height | drought | 12 | 10,034,158 | 10,564,670 | 0.0576923 | -2.611 | 4.49361 | 7.58 |
| LD097 | plant height | drought | 12 | 11,110,369 | 11,585,852 | 0.0576923 | -2.306 | 4.44925 | 5.91 |
| LD098 | plant height | drought | 15 | 10,353,970 | 10,556,040 | 0.0500000 | 2.224 | 2.98910 | 4.80 |
| LD099 | plant height | drought | 15 | 12,426,233 | 12,521,488 | 0.1038460 | 1.438 | 3.68050 | 3.94 |
| LD100 | plant height | drought | 17 | 11,246,823 | 11,344,327 | 0.0461538 | -2.113 | 2.91136 | 4.02 |
| LD101 | plant height | drought | 17 | 15,892,135 | 15,892,372 | 0.0538462 | 2.281 | 3.71884 | 5.42 |
| LD102 | plant height | drought | 17 | 19,014,316 | 19,051,760 | 0.1000000 | 1.616 | 3.38784 | 4.80 |
| LD103 | plant height | drought | 17 | 27,561,403 | 27,606,541 | 0.1038460 | 1.503 | 3.34583 | 4.30 |
| LD104 | pods per plant | control | 2 | 40,371,448 | 40,449,123 | 0.0423077 | -2.498 | 3.61016 |  |
| LD105 | pods per plant | control | 2 | 42,663,957 | 43,145,286 | 0.0730769 | -1.971 | 4.25323 |  |
| LD106 | pods per plant | control | 3 | 6,439,551 | 9,129,035 | 0.0653846 | 3.048 | 4.60902 |  |
| LD107 | pods per plant | control | 3 | 10,320,763 | 11,570,316 | 0.0653846 | 2.824 | 4.50378 |  |
| LD108 | pods per plant | control | 3 | 12,125,743 | 13,627,494 | 0.0653846 | 2.842 | 4.27029 |  |
| LD109 | pods per plant | control | 3 | 14,210,000 | 17,724,189 | 0.0730769 | 2.632 | 5.04128 |  |
| LD110 | pods per plant | control | 6 | 34,146,283 | 34,166,080 | 0.0615385 | 2.066 | 2.87222 |  |
| LD111 | pods per plant | control | 6 | 37,856,970 | 38,113,328 | 0.0653846 | 2.246 | 3.29551 |  |
| LD112 | pods per plant | control | 6 | 40,876,638 | 41,581,308 | 0.0615385 | 3.056 | 4.52272 |  |
| LD113 | pods per plant | control | 6 | 44,826,973 | 45,138,475 | 0.4461540 | 1.467 | 5.14221 |  |
| LD114 | pods per plant | control | 6 | 45,727,448 | 46,346,127 | 0.4730770 | -1.280 | 4.85481 |  |
| LD115 | pods per plant | control | 6 | 47,679,874 | 48,375,364 | 0.4692310 | -1.274 | 4.78605 |  |
| LD116 | pods per plant | control | 15 | 12,841,091 | 13,269,558 | 0.2000000 | -1.536 | 4.51247 |  |
| LD117 | pods per plant | control | 15 | 13,888,935 | 15,099,832 | 0.1423080 | -2.169 | 5.67332 |  |
| LD118 | pods per plant | control | 16 | 36,731,329 | 37,603,516 | 0.0423077 | -3.371 | 4.93968 |  |
| LD119 | pods per plant | control | 18 | 2,539,087 | 2,574,929 | 0.3653850 | -1.007 | 3.49835 |  |
| LD120 | pods per plant | control | 18 | 4,849,668 | 4,907,517 | 0.3192310 | -0.986 | 3.21343 |  |
| LD121 | pods per plant | drought | 1 | 27,322,448 | 27,332,588 | 0.0769231 | -1.341 | 3.16309 |  |
| LD122 | pods per plant | drought | 9 | 8,926,588 | 9,183,107 | 0.3538460 | 0.699 | 3.08928 |  |
| LD123 | pods per plant | drought | 13 | 12,681,230 | 12,968,015 | 0.0807692 | -1.633 | 4.37902 |  |
| LD124 | pods per plant | drought | 15 | 17,060,608 | 17,822,196 | 0.2884620 | -0.907 | 3.73490 |  |
| LD125 | pods per plant | drought | 15 | 20,523,051 | 21,241,373 | 0.4192310 | -0.728 | 3.72774 |  |
| LD126 | pods per plant | drought | 15 | 22,348,506 | 22,373,167 | 0.0423077 | -2.379 | 3.57544 |  |
| LD127 | pods per plant | drought | 15 | 24,103,349 | 45,780,145 | 0.1192310 | -1.838 | 6.78797 |  |
| LD128 | protein content | control | 1 | 5,408,345 | 6,451,853 | 0.4730770 | -0.318 | 2.96498 | 1.58 |
| LD129 | protein content | control | 4 | 45,228,323 | 45,509,334 | 0.0961538 | -1.060 | 3.47071 | 6.12 |
| LD130 | protein content | control | 4 | 49,335,201 | 49,543,898 | 0.0576923 | -0.910 | 3.54984 | 2.82 |
| LD131 | protein content | control | 4 | 50,109,092 | 50,923,663 | 0.0653846 | -0.871 | 3.76581 | 2.91 |
| LD132 | protein content | control | 8 | 22,609,423 | 22,652,509 | 0.0884615 | 0.598 | 3.45610 | 1.81 |
| LD133 | protein content | control | 9 | 1,688,971 | 1,764,642 | 0.3769230 | -0.355 | 3.13965 | 1.85 |
| LD134 | protein content | control | 9 | 5,315,579 | 5,315,673 | 0.0384615 | -1.126 | 3.79751 | 2.94 |
| LD135 | protein content | control | 12 | 34,475,217 | 34,486,536 | 0.4615380 | -0.272 | 2.58337 | 1.15 |
| LD136 | protein content | control | 15 | 30,534,900 | 30,547,221 | 0.0538462 | -1.070 | 3.17131 | 3.66 |
| LD137 | protein content | control | 15 | 32,444,830 | 33,039,655 | 0.0576923 | -1.144 | 3.79834 | 4.46 |
| LD138 | protein content | control | 15 | 36,477,479 | 36,570,209 | 0.0576923 | -1.050 | 3.70035 | 3.76 |
| LD139 | protein content | control | 15 | 39,140,989 | 39,347,586 | 0.0615385 | -0.990 | 3.82319 | 3.55 |
| LD140 | protein content | control | 16 | 21,672,513 | 21,679,726 | 0.2192310 | -0.628 | 3.24326 | 4.23 |
| LD141 | protein content | control | 18 | 7,027,269 | 7,049,417 | 0.3038460 | 0.313 | 2.88731 | 1.30 |
| LD142 | protein content | control | 19 | 13,591,026 | 13,591,242 | 0.0346154 | -1.022 | 2.89390 | 2.19 |
| LD143 | protein content | control | 20 | 11,760,335 | 19,065,474 | 0.1000000 | 1.416 | 6.90729 | 11.31 |
| LD144 | protein content | drought | 3 | 1,819,508 | 1,987,778 | 0.0384615 | 1.291 | 4.30612 | 6.14 |
| LD145 | protein content | drought | 9 | 39,231,861 | 39,314,016 | 0.4115380 | 0.366 | 2.91459 | 3.22 |
| LD146 | protein content | drought | 13 | 218,723 | 223,938 | 0.3807690 | -0.309 | 2.68287 | 2.24 |
| LD147 | protein content | drought | 13 | 9,215,748 | 9,288,033 | 0.1076920 | -0.593 | 3.08938 | 3.36 |
| LD148 | protein content | drought | 14 | 14,524,327 | 14,524,420 | 0.0269231 | 1.366 | 3.18821 | 4.86 |
| LD149 | protein content | drought | 19 | 28,477,190 | 28,602,037 | 0.0461538 | 0.817 | 2.97258 | 2.93 |
| LD150 | protein content | drought | 19 | 29,236,889 | 30,300,176 | 0.0461538 | 0.912 | 3.63381 | 3.64 |
| LD151 | protein content | drought | 19 | 39,590,339 | 39,655,043 | 0.0538462 | 1.004 | 4.20592 | 5.11 |
| LD152 | seeds per plot | control | 3 | 39,029,107 | 39,055,990 | 0.0653846 | 142.330 | 2.89621 | 3.10 |
| LD153 | seeds per plot | control | 6 | 44,744,304 | 44,793,174 | 0.3423080 | 86.013 | 3.07779 | 4.17 |
| LD154 | seeds per plot | control | 8 | 10,833,639 | 11,259,972 | 0.0730769 | 172.175 | 3.66229 | 5.03 |
| LD155 | seeds per plot | control | 9 | 49,449,996 | 50,465,172 | 0.3538460 | 110.980 | 4.27062 | 7.06 |
| LD156 | seeds per plot | control | 18 | 9,618,457 | 9,639,559 | 0.3461540 | -73.919 | 2.81229 | 3.10 |
| LD157 | seeds per plot | drought | 6 | 7,528,147 | 7,713,226 | 0.0653846 | 87.953 | 3.61031 |  |
| LD158 | seeds per plot | drought | 7 | 39,142,526 | 39,145,409 | 0.0538462 | -84.439 | 3.09829 |  |
| LD159 | seeds per plot | drought | 10 | 4,602,803 | 4,611,953 | 0.0692308 | 91.758 | 3.39621 |  |
| LD160 | seeds per plot | drought | 15 | 1,554,374 | 1,588,754 | 0.0615385 | 92.213 | 2.72586 |  |
| LD161 | seeds per plot | drought | 15 | 31,056,266 | 31,106,452 | 0.0615385 | 94.261 | 2.99283 |  |
| LD162 | seeds per plot | drought | 15 | 32,424,139 | 32,985,912 | 0.0769231 | 80.461 | 3.20125 |  |
| LD163 | seeds per plot | drought | 15 | 36,476,913 | 36,554,067 | 0.0807692 | 78.994 | 3.19900 |  |
| LD164 | seeds per plot | drought | 15 | 38,543,538 | 39,347,957 | 0.0615385 | 95.354 | 3.19512 |  |
| LD165 | seeds per plot | drought | 15 | 40,285,588 | 40,298,316 | 0.0653846 | 94.403 | 3.00956 |  |
| LD166 | seeds per plot | drought | 20 | 42,527,752 | 42,531,786 | 0.2076920 | 41.426 | 2.87170 |  |
| LD167 | spad 1 | control | 1 | 27,145,705 | 27,391,734 | 0.0807692 | -0.746 | 4.34608 | 5.95 |
| LD168 | spad 1 | control | 1 | 28,073,718 | 28,152,356 | 0.0846154 | -0.605 | 3.71738 | 4.08 |
| LD169 | spad 1 | control | 1 | 29,751,482 | 30,592,609 | 0.0769231 | -0.697 | 4.29698 | 4.96 |
| LD170 | spad 1 | control | 1 | 31,366,087 | 31,426,043 | 0.0653846 | -0.827 | 4.12379 | 6.01 |
| LD171 | spad 1 | control | 1 | 32,477,036 | 32,564,326 | 0.0730769 | -0.664 | 3.43331 | 4.29 |
| LD172 | spad 1 | control | 1 | 33,761,903 | 33,870,480 | 0.0461538 | -0.964 | 4.35602 | 5.88 |
| LD173 | spad 1 | control | 3 | 24,063,680 | 24,063,887 | 0.0461538 | -0.812 | 3.18051 | 4.18 |
| LD174 | spad 1 | control | 4 | 40,975,824 | 40,976,076 | 0.0423077 | -0.900 | 3.36019 | 4.72 |
| LD175 | spad 1 | control | 11 | 6,443,323 | 6,457,439 | 0.0538462 | 0.803 | 3.32532 | 4.73 |
| LD176 | spad 1 | control | 11 | 7,192,162 | 7,206,138 | 0.0769231 | 0.788 | 4.06960 | 6.34 |
| LD177 | spad 1 | control | 13 | 17,390,964 | 17,492,858 | 0.3846150 | -0.294 | 2.64074 | 2.95 |
| LD178 | spad 1 | control | 14 | 43,277,446 | 43,312,551 | 0.4576920 | 0.380 | 3.23020 | 5.15 |
| LD179 | spad 1 | control | 15 | 1,454,751 | 1,714,900 | 0.4000000 | -0.376 | 4.75422 | 4.88 |
| LD180 | spad 1 | control | 15 | 13,085,015 | 13,269,558 | 0.1769230 | 0.515 | 4.37246 | 5.55 |
| LD181 | spad 1 | control | 15 | 13,986,872 | 15,966,386 | 0.1923080 | -0.769 | 6.26777 | 13.22 |
| LD182 | spad 1 | control | 15 | 26,896,069 | 28,846,010 | 0.0576923 | -1.090 | 4.44307 | 9.30 |
| LD183 | spad 1 | control | 15 | 30,011,827 | 39,505,941 | 0.0692308 | -1.022 | 5.13208 | 9.68 |
| LD184 | spad 1 | control | 15 | 42,891,934 | 43,742,353 | 0.0653846 | -1.117 | 5.44654 | 10.96 |
| LD185 | spad 1 | control | 15 | 44,735,057 | 44,758,921 | 0.1076920 | -0.590 | 4.03332 | 4.81 |
| LD186 | spad 1 | control | 15 | 49,576,068 | 49,596,745 | 0.0730769 | -0.801 | 3.47917 | 6.25 |
| LD187 | spad 1 | control | 18 | 52,671,433 | 53,793,714 | 0.1384620 | 0.706 | 5.56705 | 8.56 |
| LD188 | spad 1 | control | 18 | 54,837,703 | 55,109,600 | 0.3884620 | 0.407 | 5.27618 | 5.67 |
| LD189 | spad 1 | control | 18 | 56,718,731 | 57,242,277 | 0.2230770 | 0.480 | 4.90221 | 5.75 |
| LD190 | spad 1 | control | 20 | 11,829,767 | 12,196,814 | 0.0692308 | 1.256 | 3.92999 | 14.62 |
| LD191 | spad 1 | control | 20 | 12,984,598 | 14,722,233 | 0.0692308 | 1.277 | 4.50364 | 15.12 |
| LD192 | spad 1 | control | 20 | 15,682,083 | 16,497,574 | 0.0730769 | 1.126 | 4.07724 | 12.36 |
| LD193 | spad 1 | control | 20 | 17,083,456 | 17,526,929 | 0.0692308 | 1.262 | 4.33583 | 14.77 |
| LD194 | spad 1 | drought | 3 | 6,692,548 | 6,692,966 | 0.0423077 | -0.774 | 2.89686 | 6.14 |
| LD195 | spad 1 | drought | 3 | 20,365,702 | 20,742,565 | 0.3346150 | -0.292 | 3.35311 | 4.79 |
| LD196 | spad 1 | drought | 3 | 27,123,676 | 27,556,975 | 0.3346150 | -0.298 | 3.39515 | 5.00 |
| LD197 | spad 1 | drought | 15 | 27,165,004 | 27,490,733 | 0.0615385 | -0.782 | 3.52316 | 8.95 |
| LD198 | spad 1 | drought | 15 | 28,337,385 | 29,443,257 | 0.0615385 | -0.835 | 3.70969 | 10.19 |
| LD199 | spad 1 | drought | 15 | 30,011,827 | 33,088,963 | 0.0653846 | -0.746 | 3.69865 | 8.60 |
| LD200 | spad 1 | drought | 15 | 35,836,517 | 36,579,346 | 0.0692308 | -0.748 | 3.63042 | 9.14 |
| LD201 | spad 1 | drought | 15 | 37,439,569 | 37,665,875 | 0.0576923 | -0.776 | 3.30973 | 8.30 |
| LD202 | spad 1 | drought | 15 | 38,512,109 | 39,480,273 | 0.0615385 | -0.851 | 4.10597 | 10.58 |
| LD203 | spad 1 | drought | 15 | 40,308,041 | 41,310,471 | 0.0730769 | -0.650 | 3.43868 | 7.25 |
| LD204 | spad 1 | drought | 15 | 43,442,769 | 43,480,071 | 0.0692308 | -0.599 | 2.86511 | 5.85 |
| LD205 | spad 2 | control | 3 | 6,650,700 | 6,652,489 | 0.4269230 | 0.350 | 2.67480 |  |
| LD206 | spad 2 | control | 9 | 40,319,228 | 40,594,253 | 0.0730769 | -0.907 | 3.78795 |  |
| LD207 | spad 2 | control | 9 | 41,565,358 | 41,791,516 | 0.0384615 | -1.367 | 5.12580 |  |
| LD208 | spad 2 | control | 10 | 26,183,048 | 26,183,316 | 0.0384615 | -1.323 | 4.32521 |  |
| LD209 | spad 2 | control | 17 | 17,907,944 | 17,983,801 | 0.4269230 | 0.450 | 2.75532 |  |
| LD210 | spad 2 | control | 17 | 19,073,325 | 19,081,663 | 0.1076920 | 0.768 | 3.80407 |  |
| LD211 | spad 2 | control | 17 | 27,206,153 | 27,234,278 | 0.1230770 | 0.650 | 3.26738 |  |
| LD212 | spad 2 | control | 17 | 28,735,475 | 28,748,599 | 0.1038460 | 0.849 | 3.81736 |  |
| LD213 | spad 2 | control | 17 | 29,652,658 | 29,716,779 | 0.1153850 | 0.800 | 3.81305 |  |
| LD214 | spad 2 | control | 17 | 33,384,174 | 33,388,990 | 0.0538462 | 1.158 | 3.60241 |  |
| LD215 | spad 2 | control | 17 | 37,987,997 | 38,080,456 | 0.0769231 | 1.118 | 4.07724 |  |
| LD216 | spad 2 | control | 18 | 29,659,642 | 29,659,965 | 0.0384615 | -1.135 | 3.46476 |  |
| LD217 | spad 2 | control | 19 | 29,621,058 | 29,836,786 | 0.0423077 | 0.963 | 2.97347 |  |
| LD218 | spad 2 | drought | 9 | 5,839,026 | 5,839,057 | 0.0384615 | -1.258 | 4.52057 | 12.86 |
| LD219 | spad 2 | drought | 10 | 19,953,036 | 19,953,246 | 0.0384615 | -1.228 | 4.15151 | 12.25 |
| LD220 | spad 2 | drought | 13 | 28,273,646 | 28,355,671 | 0.0807692 | -0.618 | 3.35946 | 6.22 |
| LD221 | spad 2 | drought | 15 | 11,481,024 | 11,541,024 | 0.0346154 | -1.212 | 3.18743 | 10.78 |
| LD222 | spad 2 | drought | 15 | 15,750,608 | 15,806,917 | 0.1923080 | -0.635 | 3.65907 | 13.76 |
| LD223 | spad 2 | drought | 15 | 26,927,629 | 31,195,942 | 0.0615385 | -1.273 | 4.39657 | 20.57 |
| LD224 | spad 2 | drought | 15 | 31,814,849 | 33,431,647 | 0.0692308 | -1.226 | 4.64789 | 21.30 |
| LD225 | spad 2 | drought | 15 | 37,356,773 | 39,345,824 | 0.0653846 | -1.149 | 4.26126 | 17.73 |
| LD226 | spad 2 | drought | 15 | 40,239,787 | 42,314,855 | 0.0692308 | -1.127 | 4.65291 | 18.00 |
| LD227 | spad 2 | drought | 15 | 42,997,500 | 43,883,798 | 0.0692308 | -1.132 | 4.44208 | 18.16 |
| LD228 | spad 2 | drought | 18 | 56,184,396 | 56,199,808 | 0.3653850 | -0.506 | 3.81834 | 13.03 |
| LD229 | spad 2 | drought | 19 | 38,916,364 | 39,849,371 | 0.1192310 | -0.633 | 4.72376 | 9.25 |
| LD230 | spad 2 | drought | 20 | 11,760,335 | 18,731,895 | 0.0730769 | 1.691 | 5.75051 | 42.57 |
| LD231 | thousand seed weight | control | 10 | 9,120,664 | 9,129,770 | 0.1153850 | -8.064 | 3.92042 | 3.20 |
| LD232 | thousand seed weight | control | 10 | 10,235,035 | 11,014,380 | 0.1076920 | -9.687 | 4.00739 | 4.35 |
| LD233 | thousand seed weight | control | 10 | 37,423,919 | 37,447,974 | 0.0653846 | -13.127 | 3.29522 | 5.08 |
| LD234 | thousand seed weight | control | 17 | 15,643,924 | 18,075,275 | 0.4153850 | 5.244 | 3.66941 | 3.22 |
| LD235 | thousand seed weight | control | 17 | 24,043,542 | 24,146,212 | 0.1807690 | -7.341 | 5.17640 | 3.85 |
| LD236 | thousand seed weight | control | 17 | 30,077,477 | 32,006,307 | 0.1961540 | -7.061 | 4.96175 | 3.80 |
| LD237 | thousand seed weight | control | 17 | 32,761,674 | 33,390,778 | 0.2038460 | -6.672 | 5.10695 | 3.49 |
| LD238 | thousand seed weight | control | 17 | 34,893,588 | 35,223,183 | 0.0461538 | -11.109 | 4.29162 | 2.62 |
| LD239 | thousand seed weight | control | 19 | 8,444,263 | 8,492,601 | 0.3461540 | 4.983 | 3.08054 | 2.71 |
| LD240 | thousand seed weight | control | 19 | 9,306,656 | 9,388,142 | 0.3230770 | 5.372 | 3.09169 | 3.05 |
| LD241 | thousand seed weight | control | 19 | 11,036,302 | 11,604,613 | 0.3423080 | 5.055 | 2.98005 | 2.78 |
| LD242 | thousand seed weight | control | 19 | 13,077,409 | 13,129,287 | 0.3269230 | 5.020 | 3.19631 | 2.68 |
| LD243 | thousand seed weight | control | 19 | 14,619,886 | 14,794,601 | 0.3384620 | 5.649 | 3.75997 | 3.45 |
| LD244 | thousand seed weight | control | 19 | 16,612,204 | 16,655,755 | 0.3192310 | 5.503 | 3.33555 | 3.18 |
| LD245 | thousand seed weight | control | 19 | 28,099,916 | 28,110,076 | 0.3230770 | 5.073 | 3.24361 | 2.72 |
| LD246 | thousand seed weight | drought | 3 | 32,223,075 | 32,504,325 | 0.0846154 | -8.504 | 3.92688 | 6.93 |
| LD247 | thousand seed weight | drought | 3 | 33,186,239 | 33,209,538 | 0.0846154 | -7.665 | 3.83012 | 5.63 |
| LD248 | thousand seed weight | drought | 10 | 10,135,619 | 12,029,454 | 0.0538462 | -14.601 | 5.39179 | 13.44 |
| LD249 | thousand seed weight | drought | 10 | 18,885,278 | 18,946,642 | 0.0692308 | -11.403 | 5.29406 | 10.37 |
| LD250 | thousand seed weight | drought | 10 | 21,475,944 | 21,512,638 | 0.0807692 | -9.750 | 4.87638 | 8.73 |
| LD251 | thousand seed weight | drought | 10 | 22,606,695 | 23,322,133 | 0.0846154 | -9.483 | 5.09712 | 8.62 |
| LD252 | thousand seed weight | drought | 10 | 24,221,887 | 29,294,180 | 0.0653846 | -12.665 | 5.86993 | 12.13 |
| LD253 | thousand seed weight | drought | 10 | 37,331,831 | 37,479,201 | 0.0653846 | -11.477 | 5.31332 | 9.96 |
| LD254 | thousand seed weight | drought | 15 | 28,811,926 | 28,825,737 | 0.0615385 | 7.684 | 3.37916 | 4.22 |
| LD255 | thousand seed weight | drought | 15 | 30,281,278 | 30,326,160 | 0.0576923 | 8.111 | 3.12361 | 4.42 |
| LD256 | thousand seed weight | drought | 15 | 31,402,226 | 31,424,237 | 0.0538462 | 8.379 | 3.15841 | 4.42 |
| LD257 | thousand seed weight | drought | 15 | 32,368,739 | 32,985,937 | 0.0615385 | 7.684 | 3.37916 | 4.22 |
| LD258 | thousand seed weight | drought | 15 | 35,974,580 | 36,502,357 | 0.0615385 | 7.684 | 3.37916 | 4.22 |
| LD259 | thousand seed weight | drought | 15 | 38,830,000 | 39,432,804 | 0.0576923 | 7.860 | 3.39586 | 4.15 |
| LD260 | thousand seed weight | drought | 15 | 41,302,718 | 41,307,545 | 0.0576923 | 7.922 | 3.08537 | 4.22 |
| LD261 | thousand seed weight | drought | 15 | 51,078,962 | 51,672,708 | 0.0769231 | -5.589 | 3.86692 | 2.74 |
| LD262 | yield | control | 9 | 14,264,383 | 14,264,673 | 0.0346154 | -5.341 | 4.51745 | 21.11 |
| LD263 | yield | control | 12 | 8,308,619 | 8,308,754 | 0.0461538 | -3.215 | 2.75195 | 10.08 |
| LD264 | yield | control | 14 | 17,423,935 | 17,423,984 | 0.0423077 | 4.511 | 3.51296 | 18.26 |
| LD265 | yield | control | 14 | 39,804,905 | 39,804,930 | 0.0384615 | 4.694 | 3.36646 | 18.05 |
| LD266 | yield | drought | 2 | 33,111,434 | 33,111,439 | 0.0346154 | 2.190 | 4.02484 |  |
| LD267 | yield | drought | 6 | 43,413,410 | 43,413,653 | 0.0384615 | -1.812 | 3.23575 |  |
| LD268 | yield | drought | 10 | 11,274,166 | 11,274,986 | 0.0653846 | -2.131 | 4.00075 |  |
| LD269 | yield | drought | 14 | 26,859,860 | 26,860,052 | 0.0384615 | -1.627 | 2.69914 |  |
| LD270 | yield | drought | 15 | 36,507,650 | 36,514,657 | 0.0653846 | 1.582 | 2.90684 |  |
| LD271 | yield | drought | 17 | 20,988,080 | 20,988,184 | 0.0346154 | 2.429 | 4.61653 |  |
| LD272 | yield | drought | 17 | 32,719,854 | 32,719,858 | 0.0423077 | -2.186 | 4.39157 |  |

Supplementary table 9: Genetic correlations across treatments between the same traits.

| trait | Var control | Var drought | Cov control drought | r genetic | Se var control | Se var drought | Se cov | converged | r genetic status | r genetic reported |
| --- | --- | --- | --- | --- | --- | --- | --- | --- | --- | --- |
| beginning of flowering | 1.482 | 1.432 | 1.446 | 0.993 | 0.336 | 0.329 | 0.259 | true | converged | 0.993 |
| end of flowering | 8.111 | 0.876 | 2.634 | 0.988 | 1.396 | 0.562 | 0.654 | false | approached convergence | 0.988 |
| maturity time | 6.362 | 7.143 | 6.693 | 0.993 | 1.412 | 1.497 | 1.155 | false | approached convergence | 0.993 |
| plant height | 23.348 | 7.386 | 12.876 | 0.980 | 4.324 | 2.393 | 2.495 | true | converged | 0.980 |
| spad 1 | 1.777 | 1.149 | 0.945 | 0.661 | 0.379 | 0.300 | 0.247 | true | converged | 0.661 |
| spad 2 | 1.203 | 0.984 | 0.495 | 0.455 | 0.411 | 0.373 | 0.263 | true | converged | 0.455 |
| thousand seed weight | 425.779 | 192.789 | 277.375 | 0.968 | 57.998 | 29.433 | 37.866 | true | converged | 0.968 |
| yield | 26.293 | 0.679 | 4.024 | 0.952 | 5.407 | 2.887 | 2.610 | false | not estimable |  |
| seeds per plot | 103,315.801 | 4,341.140 | 20,621.053 | 0.974 | 17,015.115 | 5,560.300 | 6,903.921 | false | not estimable |  |
| protein content | 3.034 | 2.425 | 2.297 | 0.847 | 0.439 | 0.364 | 0.346 | true | converged | 0.847 |
| oil content | 1.058 | 0.893 | 0.880 | 0.905 | 0.149 | 0.128 | 0.124 | true | converged | 0.905 |
| pods per plant | 0.086 | 0.037 | 0.052 | 0.924 | 0.019 | 0.013 | 0.012 | true | converged | 0.924 |

Supplementary table 10: Genetic correlations between traits in control conditions. Calculated using bivariate models.

| env | trait1 | trait2 | var1 | var2 | cov12 | rg | se_var1 | se_var2 | se_cov | converged |
| --- | --- | --- | --- | --- | --- | --- | --- | --- | --- | --- |
| Control | beginning of flowering | end of flowering | 2.000 | 9.117 | -1.469 | -0.344 | 0.521 | 1.745 | 0.680 | true |
| Control | beginning of flowering | maturity time | 2.015 | 5.830 | 0.250 | 0.073 | 0.522 | 1.241 | 0.568 | true |
| Control | beginning of flowering | plant height | 2.007 | 23.988 | -2.625 | -0.378 | 0.522 | 4.074 | 1.048 | true |
| Control | beginning of flowering | spad 1 | 2.017 | 1.598 | -0.423 | -0.236 | 0.522 | 0.336 | 0.297 | true |
| Control | beginning of flowering | spad 2 | 2.013 | 0.690 | -0.761 | -0.646 | 0.522 | 0.393 | 0.324 | true |
| Control | beginning of flowering | thousand seed weight | 2.015 | 433.160 | -4.588 | -0.155 | 0.523 | 57.780 | 3.845 | true |
| Control | beginning of flowering | yield | 2.011 | 16.148 | -0.778 | -0.137 | 0.522 | 4.303 | 1.053 | true |
| Control | beginning of flowering | seeds per plot | 2.008 | 94,795.128 | 31.218 | 0.072 | 0.522 | 17,430.876 | 67.174 | true |
| Control | beginning of flowering | protein content | 2.011 | 3.293 | -0.280 | -0.109 | 0.522 | 0.436 | 0.333 | true |
| Control | beginning of flowering | oil content | 2.009 | 1.164 | 0.266 | 0.174 | 0.522 | 0.152 | 0.197 | true |
| Control | beginning of flowering | pods per plant | 2.019 | 0.079 | 0.035 | 0.087 | 0.523 | 0.019 | 0.070 | true |
| Control | end of flowering | maturity time | 9.090 | 5.851 | 5.213 | 0.715 | 1.743 | 1.243 | 1.146 | true |
| Control | end of flowering | plant height | 9.173 | 24.252 | 9.971 | 0.668 | 1.749 | 4.099 | 2.061 | true |
| Control | end of flowering | spad 1 | 9.118 | 1.599 | 0.243 | 0.064 | 1.745 | 0.336 | 0.542 | true |
| Control | end of flowering | spad 2 | 9.109 | 0.688 | 1.465 | 0.585 | 1.743 | 0.393 | 0.589 | true |
| Control | end of flowering | thousand seed weight | 9.122 | 433.077 | -1.312 | -0.021 | 1.745 | 57.759 | 7.056 | true |
| Control | end of flowering | yield | 9.090 | 15.957 | 6.487 | 0.539 | 1.741 | 4.287 | 1.991 | true |
| Control | end of flowering | seeds per plot | 9.085 | 94,357.302 | 338.532 | 0.366 | 1.741 | 17,396.426 | 126.163 | true |
| Control | end of flowering | protein content | 9.132 | 3.294 | 1.139 | 0.208 | 1.746 | 0.437 | 0.621 | true |
| Control | end of flowering | oil content | 9.126 | 1.164 | -0.728 | -0.223 | 1.746 | 0.152 | 0.367 | true |
| Control | end of flowering | pods per plant | 9.133 | 0.079 | 0.406 | 0.476 | 1.747 | 0.019 | 0.134 | true |
| Control | maturity time | plant height | 5.823 | 24.145 | 3.901 | 0.329 | 1.240 | 4.093 | 1.613 | true |
| Control | maturity time | spad 1 | 5.817 | 1.597 | 0.917 | 0.301 | 1.240 | 0.336 | 0.462 | true |
| Control | maturity time | spad 2 | 5.836 | 0.696 | 1.575 | 0.782 | 1.241 | 0.393 | 0.503 | true |
| Control | maturity time | thousand seed weight | 5.814 | 433.254 | 8.893 | 0.177 | 1.240 | 57.793 | 5.997 | true |
| Control | maturity time | yield | 5.787 | 16.145 | 1.336 | 0.138 | 1.235 | 4.294 | 1.625 | true |
| Control | maturity time | seeds per plot | 5.784 | 94,596.632 | -29.841 | -0.040 | 1.234 | 17,397.501 | 104.538 | true |
| Control | maturity time | protein content | 5.838 | 3.294 | 0.773 | 0.176 | 1.242 | 0.436 | 0.521 | true |
| Control | maturity time | oil content | 5.853 | 1.163 | -0.537 | -0.206 | 1.243 | 0.152 | 0.309 | true |
| Control | maturity time | pods per plant | 5.841 | 0.079 | 0.170 | 0.250 | 1.242 | 0.019 | 0.109 | true |
| Control | plant height | spad 1 | 24.072 | 1.594 | 0.814 | 0.131 | 4.083 | 0.336 | 0.835 | true |
| Control | plant height | spad 2 | 24.104 | 0.694 | 2.214 | 0.541 | 4.086 | 0.394 | 0.908 | true |
| Control | plant height | thousand seed weight | 23.953 | 432.647 | -19.386 | -0.190 | 4.070 | 57.717 | 10.915 | true |
| Control | plant height | yield | 24.302 | 15.973 | 8.035 | 0.408 | 4.122 | 4.307 | 3.175 | true |
| Control | plant height | seeds per plot | 24.169 | 93,781.991 | 636.886 | 0.423 | 4.107 | 17,382.034 | 204.155 | true |
| Control | plant height | protein content | 24.000 | 3.293 | 2.866 | 0.322 | 4.076 | 0.436 | 0.972 | true |
| Control | plant height | oil content | 23.986 | 1.164 | -1.486 | -0.281 | 4.075 | 0.152 | 0.569 | true |
| Control | plant height | pods per plant | 23.949 | 0.079 | 0.390 | 0.283 | 4.069 | 0.019 | 0.196 | true |
| Control | spad 1 | spad 2 | 1.620 | 0.641 | 1.011 | 0.992 | 0.339 | 0.387 | 0.270 | true |
| Control | spad 1 | thousand seed weight | 1.599 | 433.254 | 4.486 | 0.170 | 0.336 | 57.793 | 3.129 | true |
| Control | spad 1 | yield | 1.594 | 16.137 | -0.965 | -0.190 | 0.336 | 4.301 | 0.849 | true |
| Control | spad 1 | seeds per plot | 1.595 | 94,650.954 | -109.843 | -0.283 | 0.336 | 17,419.352 | 54.780 | true |
| Control | spad 1 | protein content | 1.592 | 3.291 | 0.284 | 0.124 | 0.335 | 0.436 | 0.270 | true |
| Control | spad 1 | oil content | 1.596 | 1.163 | -0.188 | -0.138 | 0.336 | 0.152 | 0.159 | true |
| Control | spad 1 | pods per plant | 1.589 | 0.080 | -0.053 | -0.149 | 0.335 | 0.019 | 0.057 | true |
| Control | spad 2 | thousand seed weight | 0.698 | 433.136 | 7.067 | 0.407 | 0.394 | 57.776 | 3.338 | true |
| Control | spad 2 | yield | 0.701 | 16.350 | 0.111 | 0.033 | 0.394 | 4.319 | 0.928 | true |
| Control | spad 2 | seeds per plot | 0.709 | 95,317.152 | -88.407 | -0.340 | 0.395 | 17,480.018 | 58.223 | true |
| Control | spad 2 | protein content | 0.706 | 3.292 | 0.177 | 0.116 | 0.395 | 0.436 | 0.285 | true |
| Control | spad 2 | oil content | 0.700 | 1.164 | -0.142 | -0.157 | 0.394 | 0.152 | 0.168 | true |
| Control | spad 2 | pods per plant | 0.694 | 0.080 | 0.069 | 0.292 | 0.393 | 0.019 | 0.061 | true |
| Control | thousand seed weight | yield | 434.100 | 16.255 | 8.735 | 0.104 | 57.898 | 4.319 | 11.049 | true |
| Control | thousand seed weight | seeds per plot | 432.437 | 93,904.989 | -4,889.382 | -0.767 | 57.693 | 17,330.824 | 829.200 | true |
| Control | thousand seed weight | protein content | 432.987 | 3.292 | 5.116 | 0.136 | 57.761 | 0.436 | 3.578 | true |
| Control | thousand seed weight | oil content | 432.675 | 1.164 | -2.187 | -0.097 | 57.715 | 0.152 | 2.102 | true |
| Control | thousand seed weight | pods per plant | 432.947 | 0.080 | -2.926 | -0.498 | 57.743 | 0.019 | 0.774 | true |
| Control | yield | seeds per plot | 15.521 | 91,426.988 | 638.942 | 0.536 | 4.350 | 17,364.086 | 237.483 | true |
| Control | yield | protein content | 16.207 | 3.292 | -1.071 | -0.147 | 4.307 | 0.436 | 0.957 | true |
| Control | yield | oil content | 16.215 | 1.164 | 0.591 | 0.136 | 4.309 | 0.152 | 0.563 | true |
| Control | yield | pods per plant | 16.263 | 0.079 | -0.078 | -0.069 | 4.311 | 0.019 | 0.202 | true |
| Control | seeds per plot | protein content | 94,912.950 | 3.294 | -132.624 | -0.237 | 17,443.650 | 0.437 | 62.469 | true |
| Control | seeds per plot | oil content | 94,723.140 | 1.165 | 66.168 | 0.199 | 17,426.353 | 0.152 | 36.619 | true |
| Control | seeds per plot | pods per plant | 94,289.556 | 0.079 | 33.954 | 0.394 | 17,386.141 | 0.019 | 12.943 | true |
| Control | protein content | oil content | 3.307 | 1.174 | -1.856 | -0.942 | 0.438 | 0.153 | 0.250 | true |
| Control | protein content | pods per plant | 3.292 | 0.079 | -0.052 | -0.102 | 0.436 | 0.019 | 0.063 | true |
| Control | oil content | pods per plant | 1.164 | 0.080 | 0.023 | 0.076 | 0.152 | 0.019 | 0.037 | true |

Supplementary table 11: Genetic correlations between traits in drought conditions. Calculated using bivariate models.

| env | trait1 | trait2 | var1 | var2 | cov12 | rg | se_var1 | se_var2 | se_cov | converged |
| --- | --- | --- | --- | --- | --- | --- | --- | --- | --- | --- |
| Drought | beginning of flowering | end of flowering | 1.524 | 3.646 | -0.871 | -0.369 | 0.448 | 0.941 | 0.460 | true |
| Drought | beginning of flowering | maturity time | 1.512 | 6.210 | -0.038 | -0.012 | 0.447 | 1.414 | 0.564 | true |
| Drought | beginning of flowering | plant height | 1.509 | 11.556 | -1.101 | -0.264 | 0.447 | 2.270 | 0.723 | true |
| Drought | beginning of flowering | spad 1 | 1.507 | 1.084 | -0.822 | -0.643 | 0.447 | 0.269 | 0.262 | true |
| Drought | beginning of flowering | spad 2 | 1.536 | 2.042 | 0.230 | 0.130 | 0.450 | 0.658 | 0.387 | true |
| Drought | beginning of flowering | thousand seed weight | 1.525 | 156.143 | -2.027 | -0.131 | 0.448 | 26.176 | 2.410 | true |
| Drought | beginning of flowering | yield | 1.524 | 1.646 | -0.031 | -0.019 | 0.448 | 0.767 | 0.419 | true |
| Drought | beginning of flowering | seeds per plot | 1.516 | 11,391.023 | 15.759 | 0.120 | 0.448 | 3,943.631 | 29.896 | true |
| Drought | beginning of flowering | protein content | 1.537 | 2.206 | -0.211 | -0.115 | 0.449 | 0.357 | 0.282 | true |
| Drought | beginning of flowering | oil content | 1.544 | 0.857 | 0.430 | 0.374 | 0.450 | 0.131 | 0.174 | true |
| Drought | beginning of flowering | pods per plant | 1.532 | 0.043 | 0.117 | 0.454 | 0.449 | 0.012 | 0.053 | true |
| Drought | end of flowering | maturity time | 3.631 | 6.108 | 3.492 | 0.741 | 0.941 | 1.403 | 0.872 | true |
| Drought | end of flowering | plant height | 3.687 | 11.555 | 3.998 | 0.613 | 0.947 | 2.267 | 1.091 | true |
| Drought | end of flowering | spad 1 | 3.654 | 1.101 | -0.186 | -0.093 | 0.942 | 0.270 | 0.358 | true |
| Drought | end of flowering | spad 2 | 3.659 | 2.029 | 1.707 | 0.627 | 0.943 | 0.655 | 0.562 | true |
| Drought | end of flowering | thousand seed weight | 3.663 | 156.038 | 0.919 | 0.038 | 0.944 | 26.174 | 3.501 | true |
| Drought | end of flowering | yield | 3.661 | 1.695 | 0.862 | 0.346 | 0.943 | 0.770 | 0.601 | true |
| Drought | end of flowering | seeds per plot | 3.661 | 11,561.809 | 49.949 | 0.243 | 0.943 | 3,951.705 | 43.093 | true |
| Drought | end of flowering | protein content | 3.696 | 2.215 | -0.664 | -0.232 | 0.948 | 0.358 | 0.418 | true |
| Drought | end of flowering | oil content | 3.680 | 0.859 | 0.344 | 0.193 | 0.946 | 0.131 | 0.250 | true |
| Drought | end of flowering | pods per plant | 3.671 | 0.044 | 0.130 | 0.324 | 0.945 | 0.012 | 0.078 | true |
| Drought | maturity time | plant height | 6.157 | 11.466 | 3.965 | 0.472 | 1.407 | 2.259 | 1.309 | true |
| Drought | maturity time | spad 1 | 6.159 | 1.103 | 0.733 | 0.281 | 1.407 | 0.270 | 0.437 | true |
| Drought | maturity time | spad 2 | 6.208 | 2.122 | 1.707 | 0.470 | 1.415 | 0.666 | 0.728 | true |
| Drought | maturity time | thousand seed weight | 6.325 | 156.231 | 7.293 | 0.232 | 1.427 | 26.196 | 4.439 | true |
| Drought | maturity time | yield | 6.162 | 1.671 | 0.393 | 0.123 | 1.409 | 0.769 | 0.733 | true |
| Drought | maturity time | seeds per plot | 6.185 | 11,468.859 | -17.788 | -0.067 | 1.411 | 3,950.313 | 53.381 | true |
| Drought | maturity time | protein content | 6.196 | 2.210 | 0.350 | 0.094 | 1.412 | 0.358 | 0.502 | true |
| Drought | maturity time | oil content | 6.202 | 0.859 | -0.205 | -0.089 | 1.413 | 0.131 | 0.303 | true |
| Drought | maturity time | pods per plant | 6.198 | 0.043 | -0.011 | -0.021 | 1.413 | 0.012 | 0.093 | true |
| Drought | plant height | spad 1 | 11.526 | 1.097 | 1.080 | 0.304 | 2.266 | 0.270 | 0.566 | true |
| Drought | plant height | spad 2 | 11.499 | 2.047 | 2.232 | 0.460 | 2.263 | 0.659 | 0.888 | true |
| Drought | plant height | thousand seed weight | 11.645 | 156.607 | -0.295 | -0.007 | 2.278 | 26.230 | 5.465 | true |
| Drought | plant height | yield | 11.630 | 1.655 | -1.603 | -0.365 | 2.277 | 0.768 | 0.936 | true |
| Drought | plant height | seeds per plot | 11.564 | 11,386.059 | -108.061 | -0.298 | 2.270 | 3,944.465 | 66.955 | true |
| Drought | plant height | protein content | 11.583 | 2.210 | -0.963 | -0.190 | 2.272 | 0.358 | 0.642 | true |
| Drought | plant height | oil content | 11.538 | 0.857 | -0.009 | -0.003 | 2.266 | 0.131 | 0.384 | true |
| Drought | plant height | pods per plant | 11.488 | 0.044 | 0.007 | 0.010 | 2.263 | 0.012 | 0.119 | true |
| Drought | spad 1 | spad 2 | 1.102 | 2.050 | 0.665 | 0.443 | 0.271 | 0.659 | 0.306 | true |
| Drought | spad 1 | thousand seed weight | 1.099 | 155.971 | 0.227 | 0.017 | 0.270 | 26.168 | 1.878 | true |
| Drought | spad 1 | yield | 1.108 | 1.705 | -0.724 | -0.526 | 0.271 | 0.771 | 0.324 | true |
| Drought | spad 1 | seeds per plot | 1.106 | 11,584.946 | -59.307 | -0.524 | 0.271 | 3,953.730 | 23.296 | true |
| Drought | spad 1 | protein content | 1.096 | 2.199 | 0.525 | 0.338 | 0.270 | 0.356 | 0.225 | true |
| Drought | spad 1 | oil content | 1.095 | 0.854 | -0.433 | -0.448 | 0.270 | 0.131 | 0.138 | true |
| Drought | spad 1 | pods per plant | 1.103 | 0.043 | -0.042 | -0.190 | 0.270 | 0.012 | 0.042 | true |
| Drought | spad 2 | thousand seed weight | 2.082 | 155.847 | 5.143 | 0.285 | 0.662 | 26.148 | 2.983 | true |
| Drought | spad 2 | yield | 2.058 | 1.697 | -0.139 | -0.074 | 0.659 | 0.772 | 0.505 | true |
| Drought | spad 2 | seeds per plot | 2.046 | 11,527.338 | -44.982 | -0.293 | 0.658 | 3,954.497 | 36.103 | true |
| Drought | spad 2 | protein content | 2.055 | 2.206 | -0.288 | -0.135 | 0.659 | 0.357 | 0.340 | true |
| Drought | spad 2 | oil content | 2.055 | 0.858 | 0.233 | 0.175 | 0.660 | 0.131 | 0.206 | true |
| Drought | spad 2 | pods per plant | 2.057 | 0.043 | 0.089 | 0.299 | 0.660 | 0.012 | 0.064 | true |
| Drought | thousand seed weight | yield | 154.318 | 1.677 | 5.205 | 0.324 | 26.043 | 0.773 | 3.237 | true |
| Drought | thousand seed weight | seeds per plot | 157.349 | 11,597.567 | -791.242 | -0.586 | 26.294 | 3,954.331 | 239.305 | true |
| Drought | thousand seed weight | protein content | 156.332 | 2.210 | 3.071 | 0.165 | 26.197 | 0.358 | 2.179 | true |
| Drought | thousand seed weight | oil content | 156.206 | 0.863 | -0.892 | -0.077 | 26.207 | 0.132 | 1.314 | true |
| Drought | thousand seed weight | pods per plant | 156.101 | 0.043 | -0.571 | -0.220 | 26.173 | 0.012 | 0.399 | true |
| Drought | yield | seeds per plot | 1.431 | 10,916.673 | 65.404 | 0.523 | 0.828 | 4,237.597 | 54.077 | true |
| Drought | yield | protein content | 1.696 | 2.206 | -0.720 | -0.372 | 0.772 | 0.357 | 0.373 | true |
| Drought | yield | oil content | 1.684 | 0.857 | 0.599 | 0.498 | 0.771 | 0.131 | 0.229 | true |
| Drought | yield | pods per plant | 1.693 | 0.043 | 0.027 | 0.098 | 0.771 | 0.012 | 0.069 | true |
| Drought | seeds per plot | protein content | 11,575.901 | 2.207 | -79.289 | -0.496 | 3,957.343 | 0.357 | 27.253 | true |
| Drought | seeds per plot | oil content | 11,477.223 | 0.857 | 52.712 | 0.531 | 3,947.162 | 0.131 | 16.512 | true |
| Drought | seeds per plot | pods per plant | 11,521.609 | 0.043 | 6.444 | 0.290 | 3,954.632 | 0.012 | 4.984 | true |
| Drought | protein content | oil content | 2.292 | 0.893 | -1.270 | -0.888 | 0.384 | 0.140 | 0.220 | true |
| Drought | protein content | pods per plant | 2.203 | 0.044 | -0.134 | -0.434 | 0.357 | 0.012 | 0.049 | true |
| Drought | oil content | pods per plant | 0.859 | 0.044 | 0.094 | 0.488 | 0.131 | 0.012 | 0.030 | true |

**Figures:**

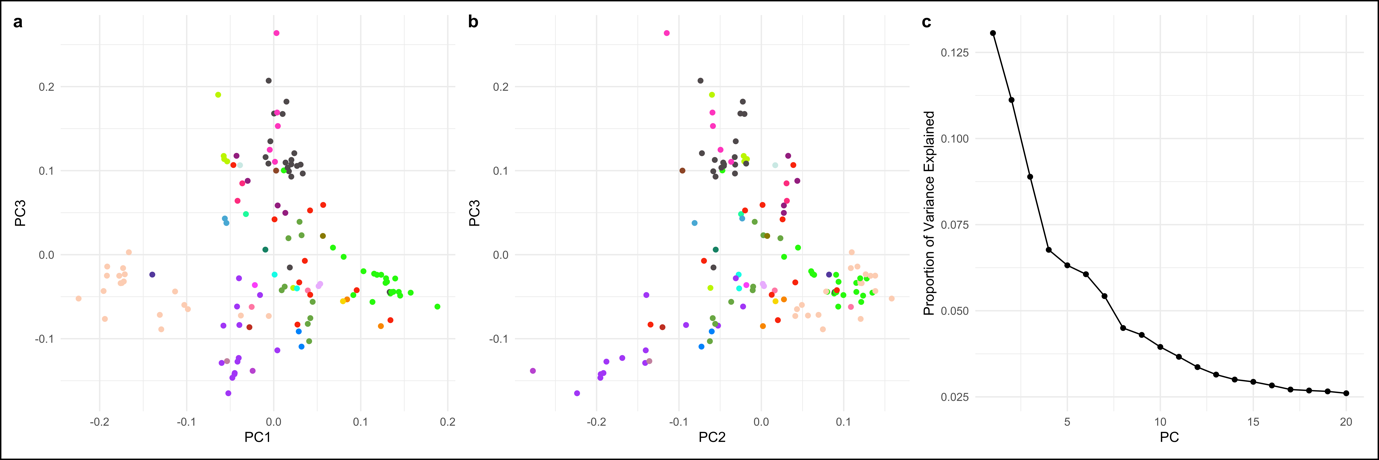

*Supplementary figure 1: Scatter plot visualization of the first three principal components from the genomic PCA calculated from the pruned genetic dataset. a) Comparison of principle component 1 and 3, b) comparison of principal components 2 and 3, c) scree plot showing the decay of the explained variance by the principal components.*

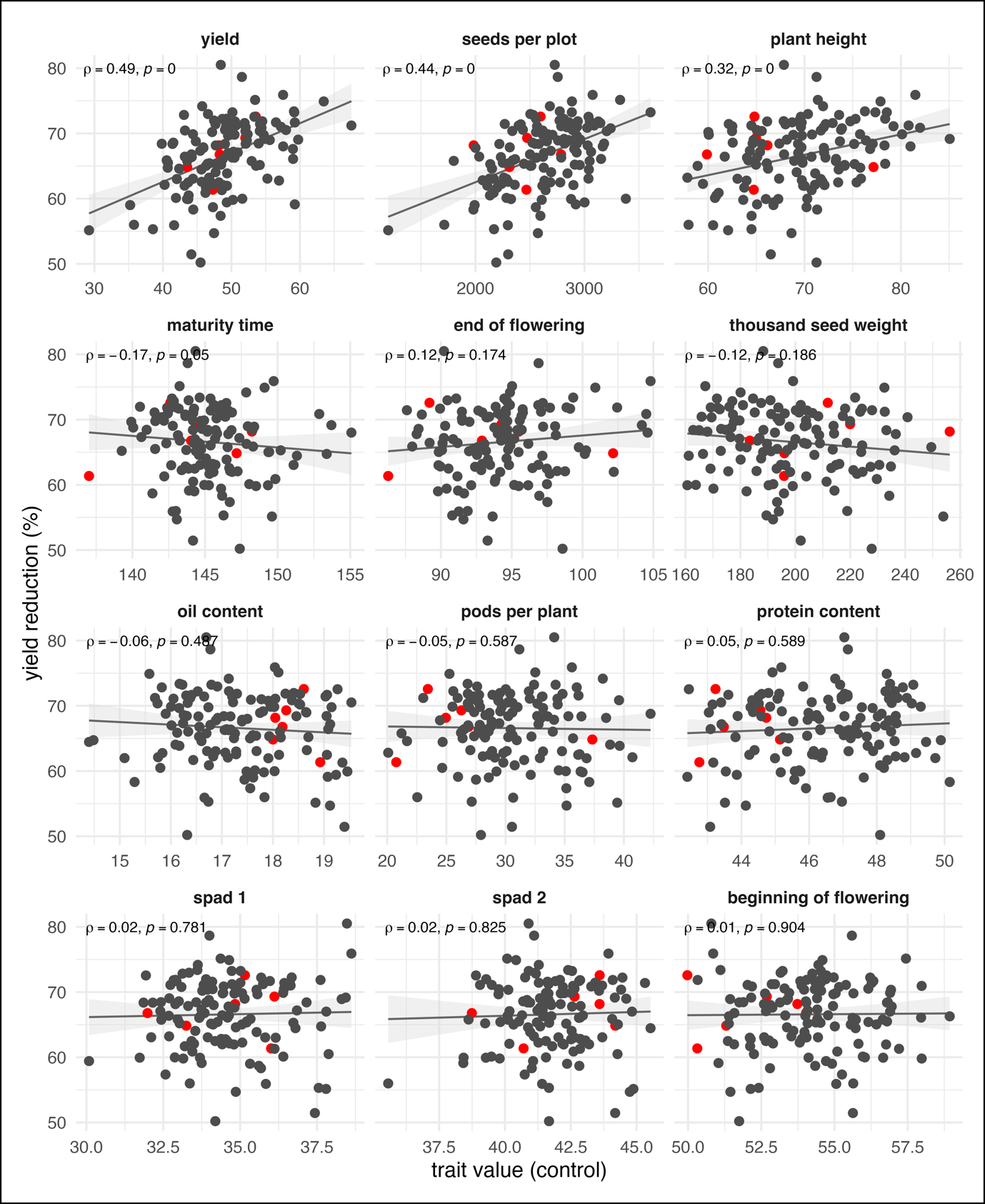

*Supplementary figure 1: Pearson correlation coefficient between the relative reduction for yield and the respective trait. Including all 132 genotypes. Red data points indicate the registered varieties that are part of the panel.*

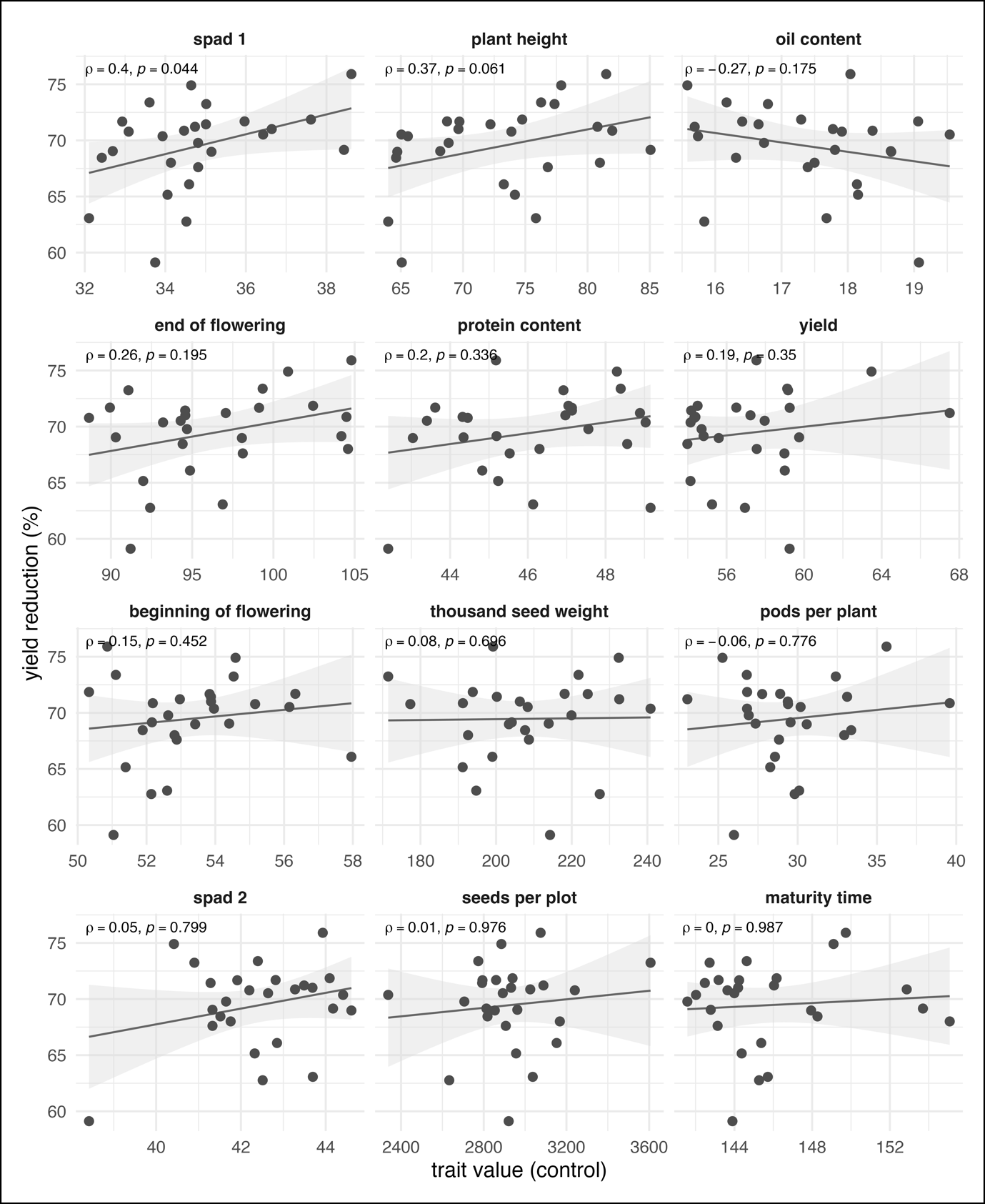

*Supplementary figure 3: Pearson correlation coefficient between the relative reduction for yield and the respective trait. Including only the genotypes in the top 20% for yield in control conditions to account for the bias induced by the higher relative reduction for yield present in high yielding genotypes.*

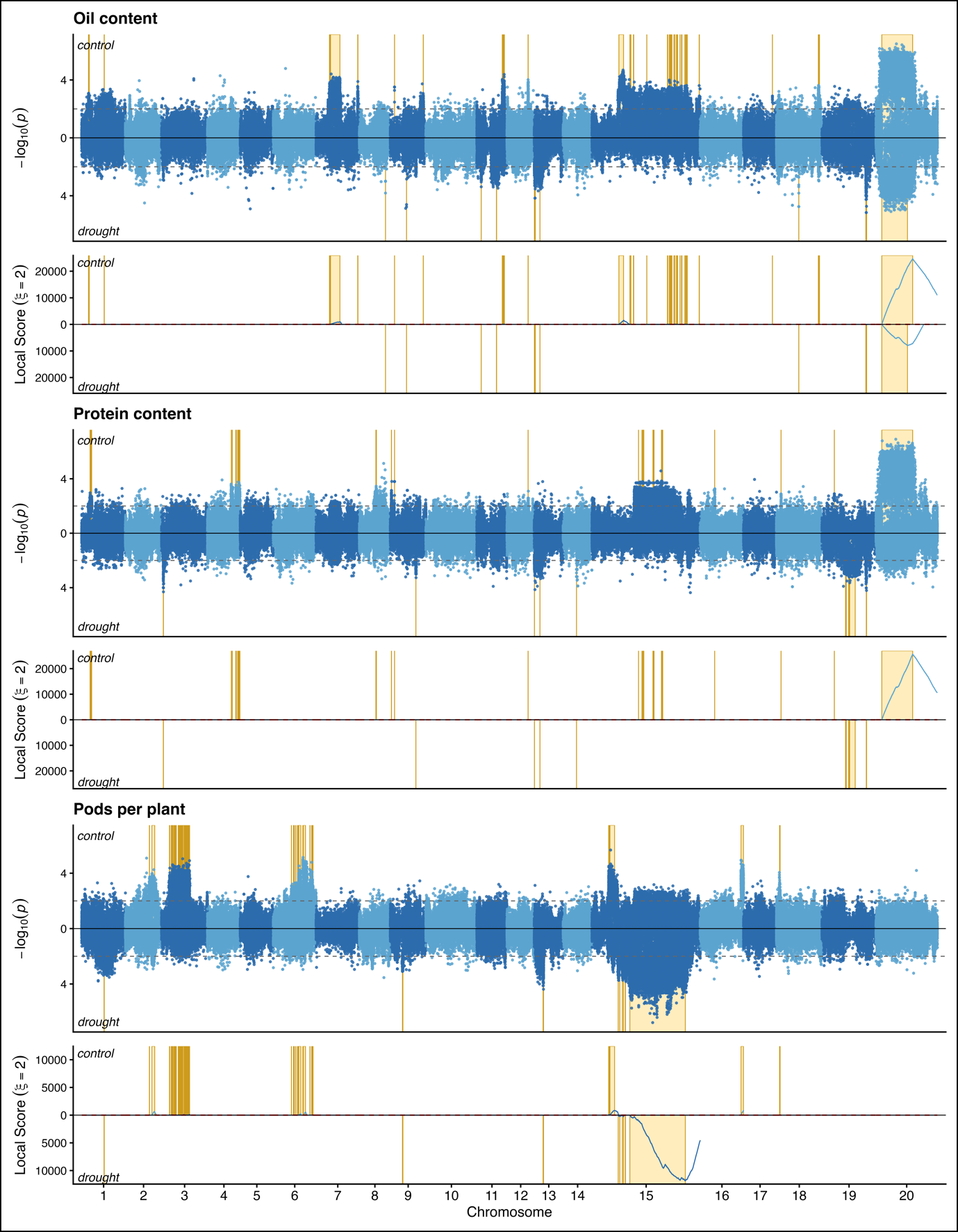

Supplementary figure 4: GWAS results for the traits oil concentration, protein concentration and pods per plant. The upper panels display the Manhattan plots with the negative logarithm of the p-values of the GWAS conducted with Regenie. The bottom panels display the local score approach with a ξ value of 2. The dashed red line in the lower panels represent the chromosome specific significance threshold for a false discovery rate of 0.05. The orange rectangles represent significant loci. Each panel is separated into control and drought treatment as indicated by the labels.

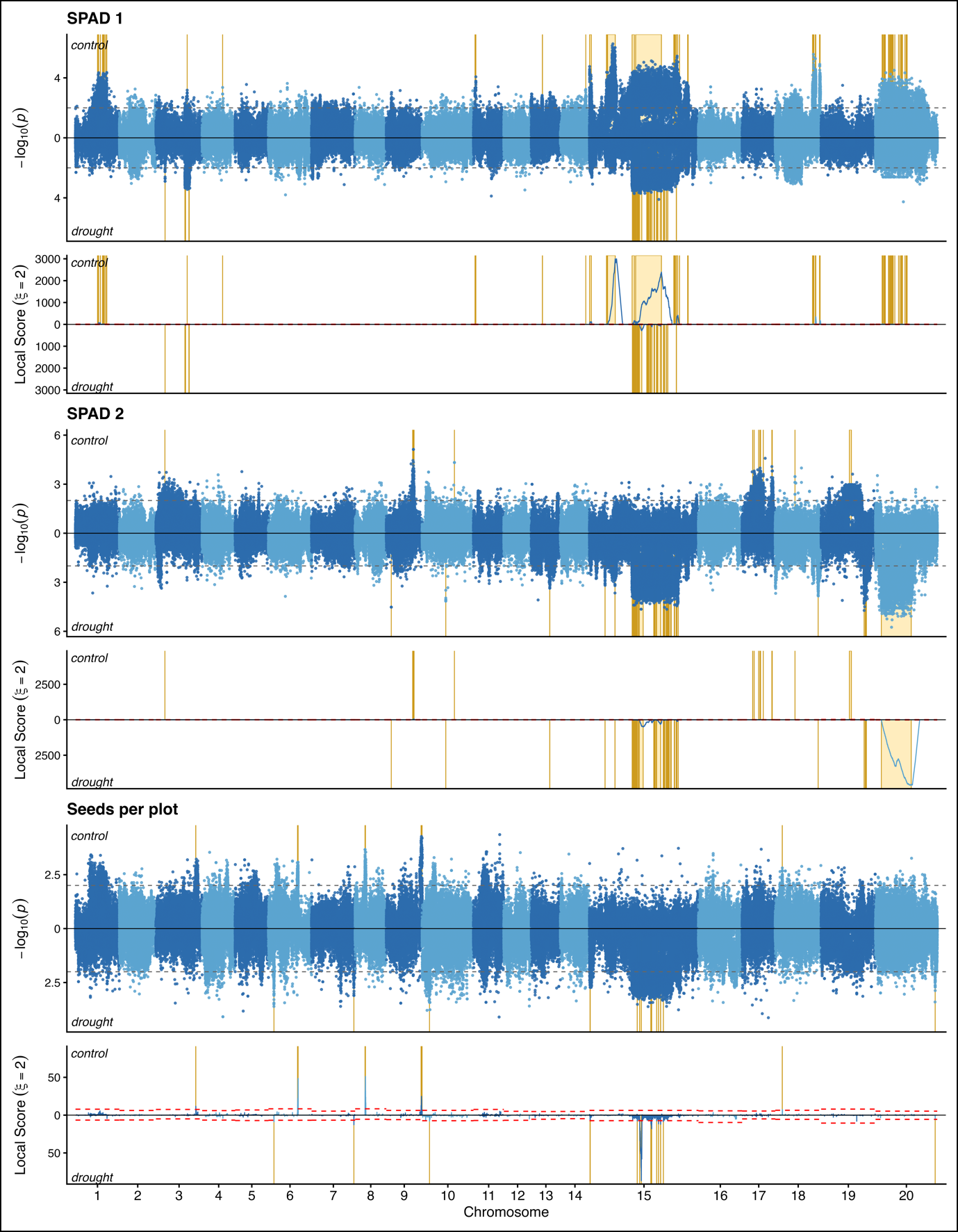

Supplementary figure 5: GWAS results for the traits SPAD 1, SPAD 2 and Seeds per plot. The upper panels display the Manhattan plots with the negative logarithm of the p-values of the GWAS conducted with Regenie. The bottom panels display the local score approach with a ξ value of 2. The dashed red line in the lower panels represent the chromosome specific significance threshold for a false discovery rate of 0.05. The orange rectangles represent significant loci. Each panel is separated into control and drought treatment as indicated by the labels.

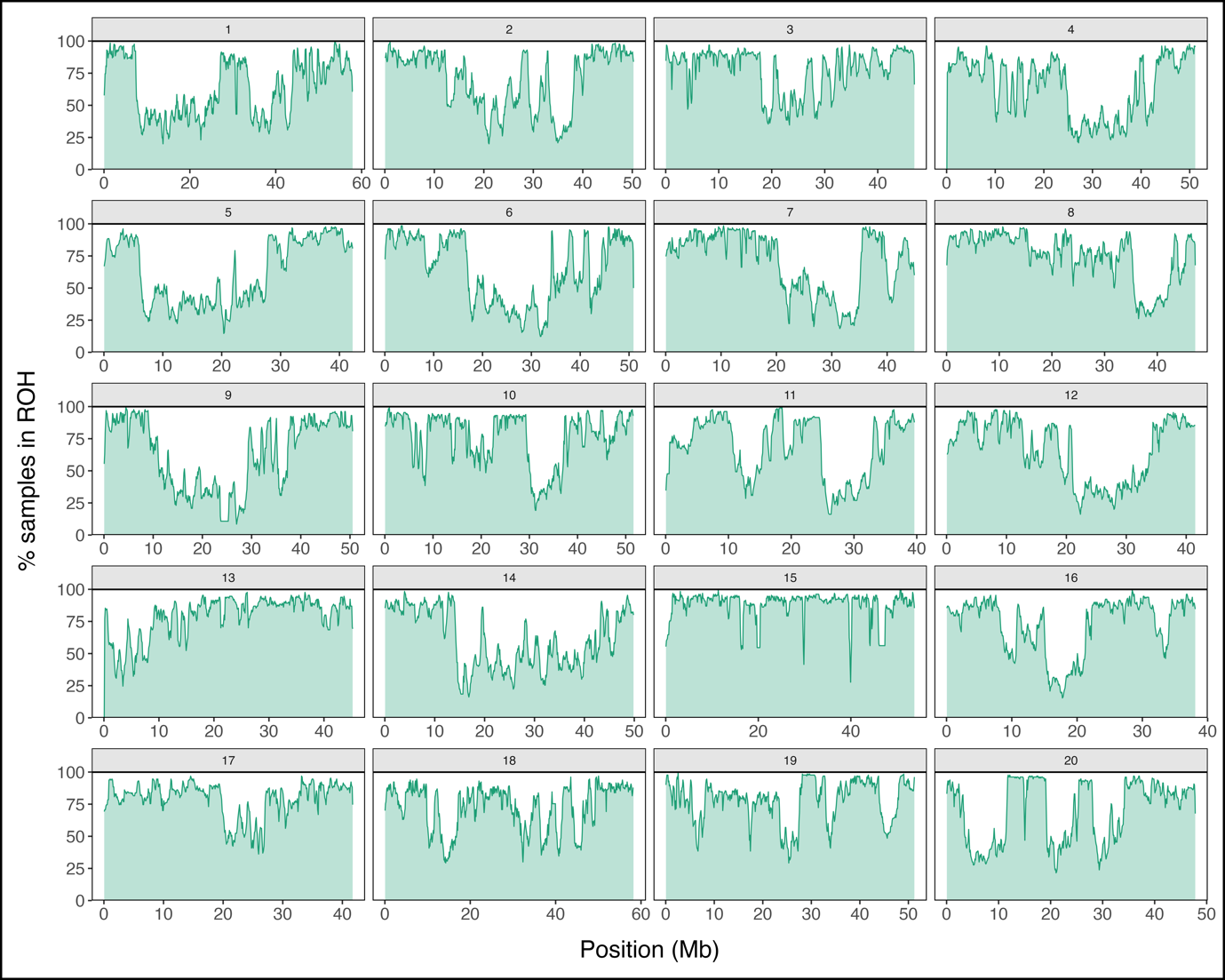

*Supplementary figure 6: Genome wide visualization of runs of homozygosity. Calculated using bcftools. The y axis displays the percentage of the 130 samples that display the run of homozygosity at the position displayed on the x axis. The subplots indicate the 20 chromosomes of soybean.*

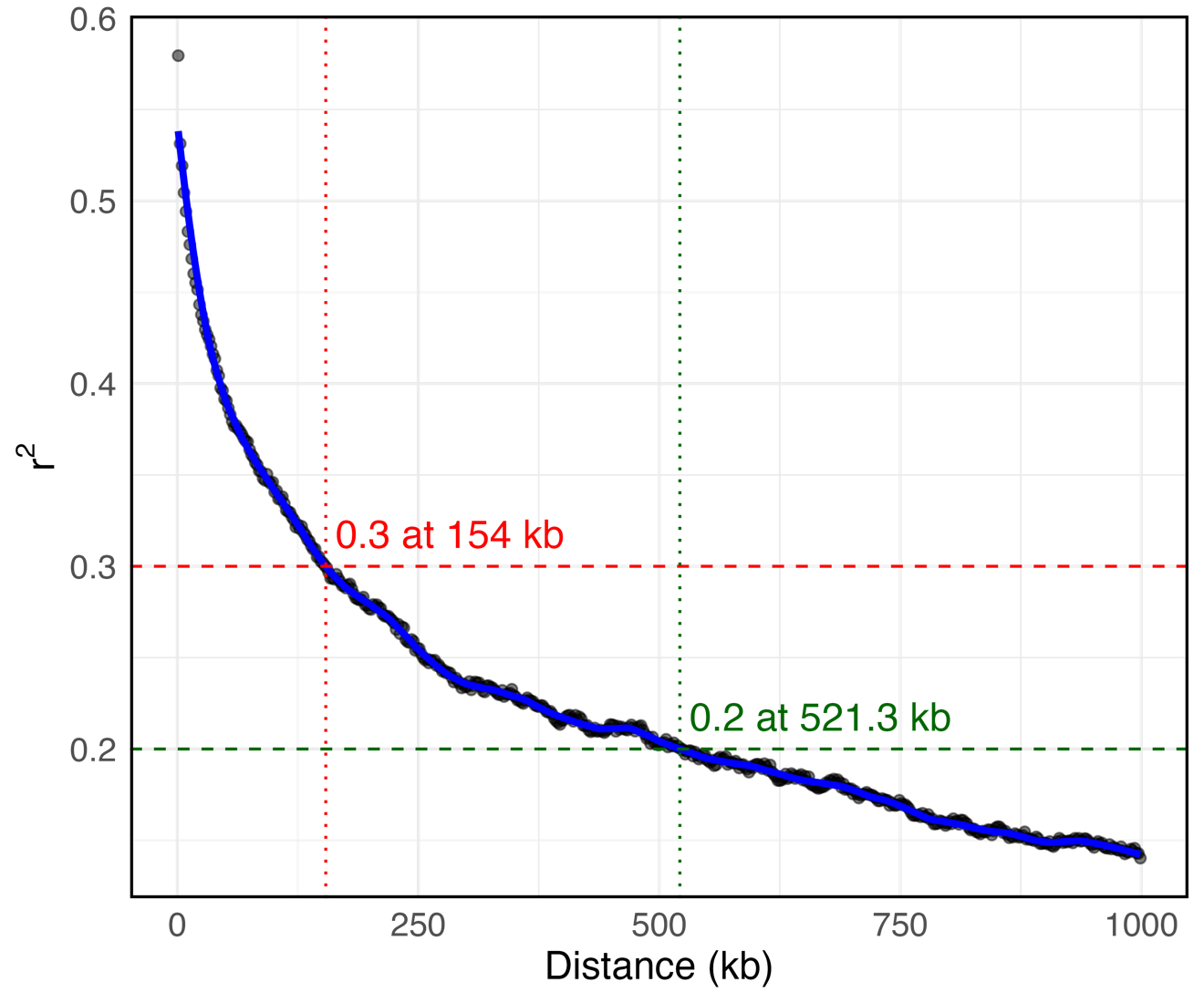

*Supplementary figure 7: Scatter plot and loess curve of binned pairwise linkage disequilibrium estimates from PopLDdecay. Visualizing the decay of linkage disequilibrium and highlighting the distances at which linkage disequilibrium decays under a threshold of r^2^ = 0.3 and r^2^ = 0.2.*

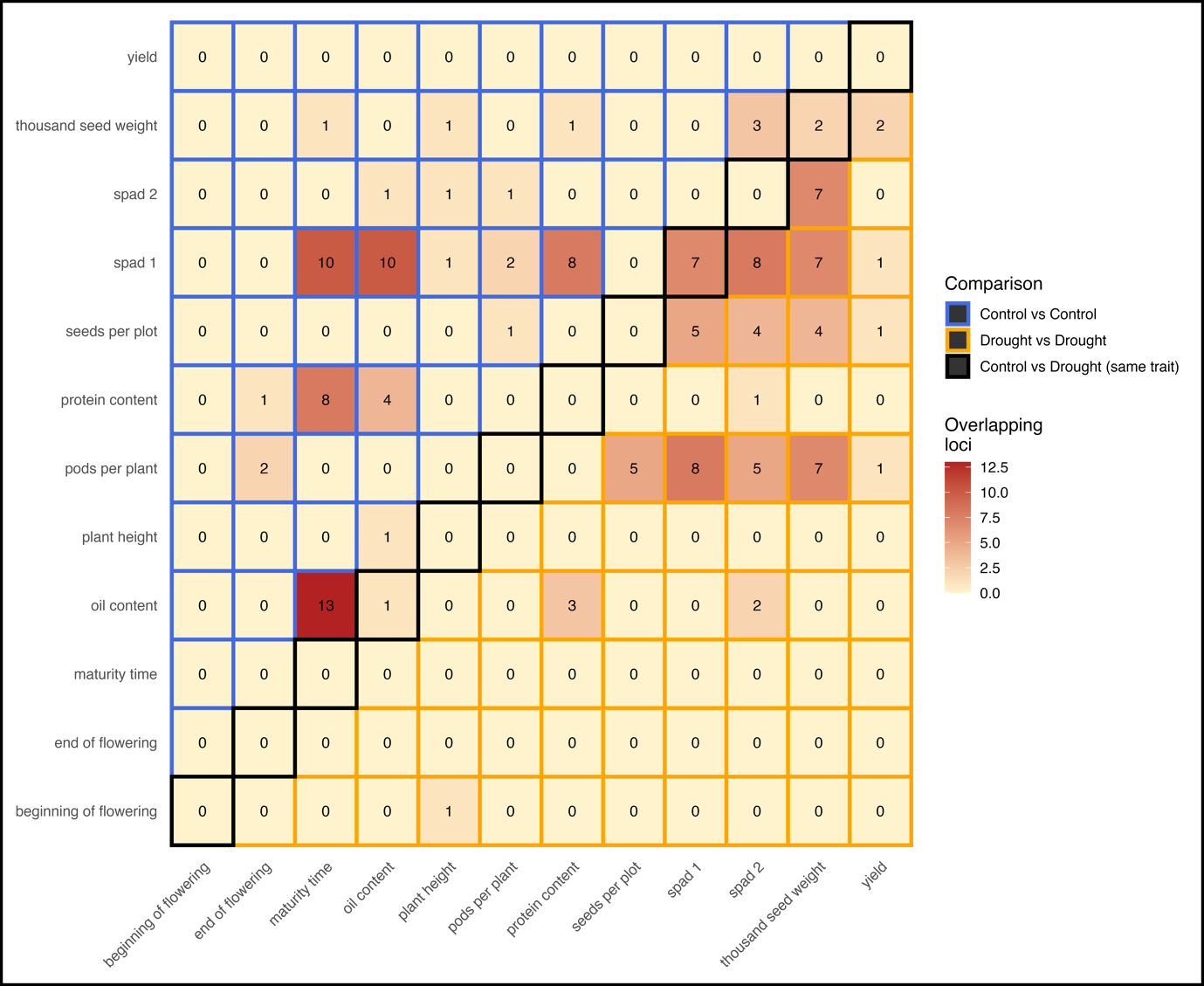

*Supplementary figure 8: Overlap in significant loci, collapsed by LD = 0.2, identified in the joint analysis of the Regenie GWAS with the local score approach between all traits visualized as a heatmap. The upper triangle indicated in blue displays the comparisons between the traits in control conditions. The lower triangle indicated in orange displays the comparisons between the traits in drought conditions. The diagonal indicated in black displays the comparison of the same trait between control and drought conditions.*

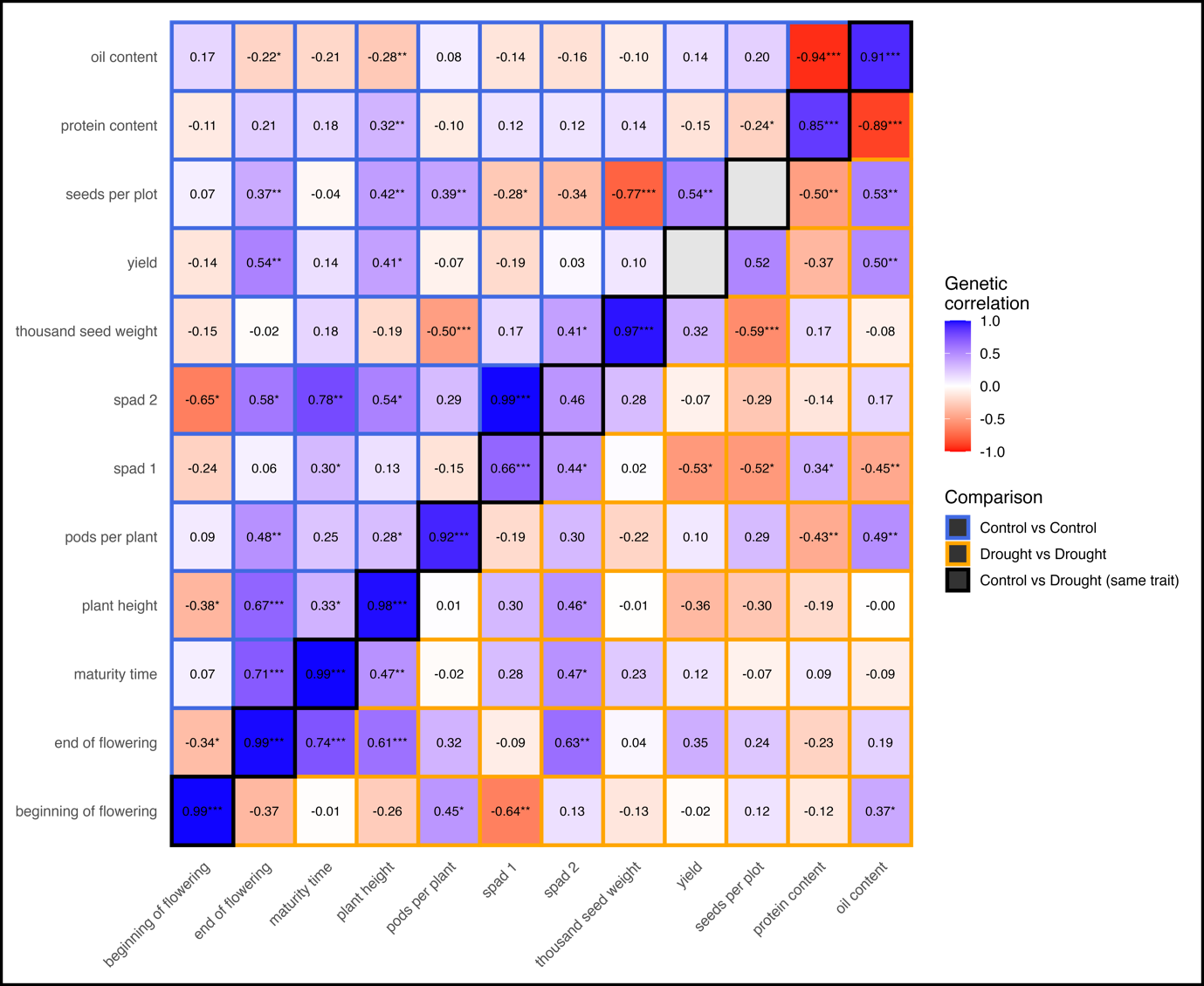

Supplementary figure 9: Genetic correlations between the traits in control and drought conditions. The upper triangle compares the traits under control conditions. While the bottom triangle compares the traits in drought conditions. In both cases the genetic variances and the covariance were calculated using bivariate models. The diagonal shows the genetic correlation between control and drought for the same trait. This was done by allowing the genotype variance to be unstructured for the treatment effect to obtain the genetic covariance between the two treatments. The stars indicating a significant correlation between the traits with a p-value of * less than 0.05, ** less than 0.01 or *** less than 0.001.

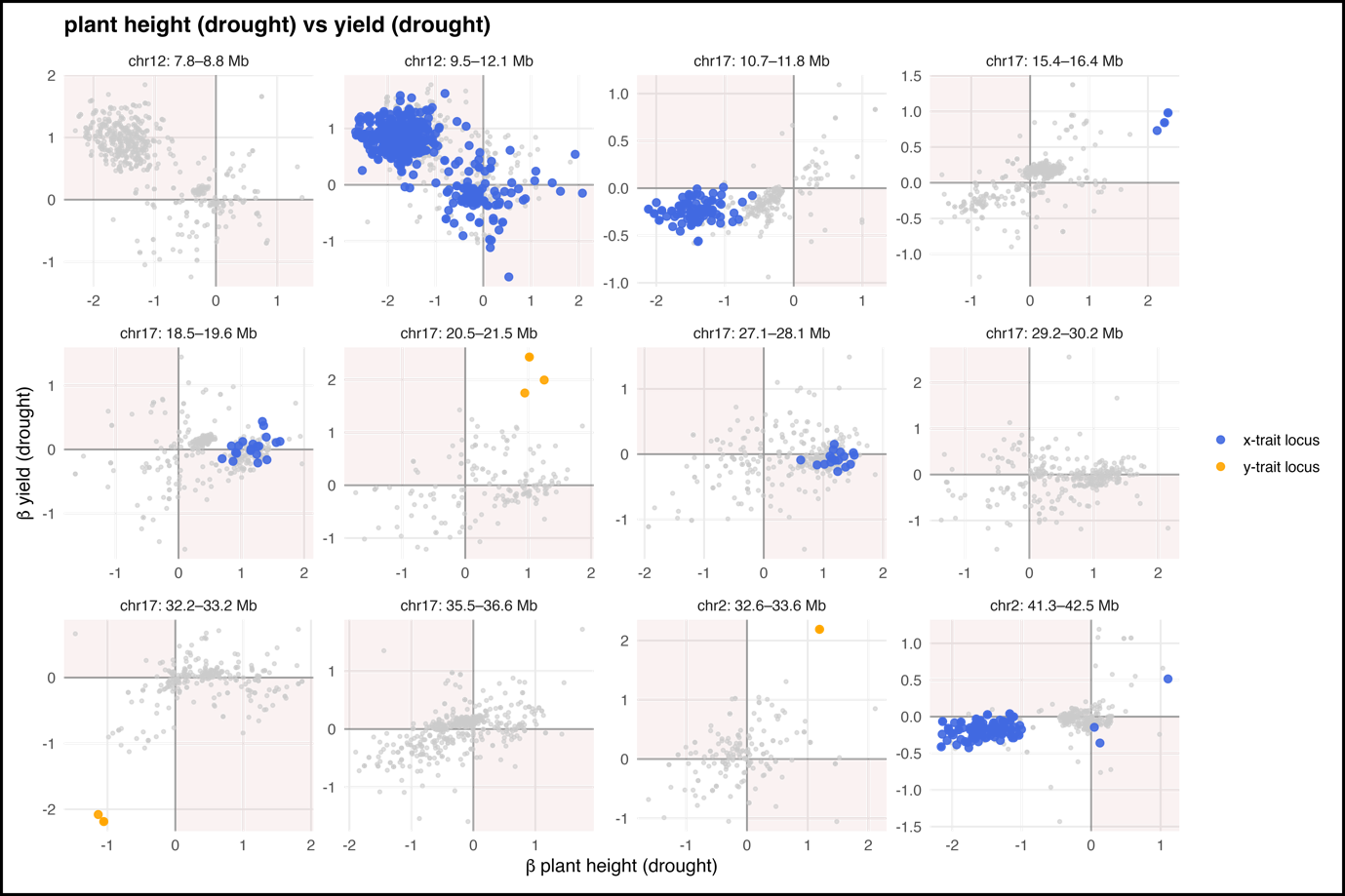

Supplementary figure 10: Comparison of the effects of loci on shared chromosomes between plant height and yield under drought stress. Blue dots indicate that the locus was significant for the trait on the x axis, while yellow dots indicate that the trait was significant for the trait on the y axis. The absence of yellow or blue dots indicates that one of the two traits was significant under control conditions.

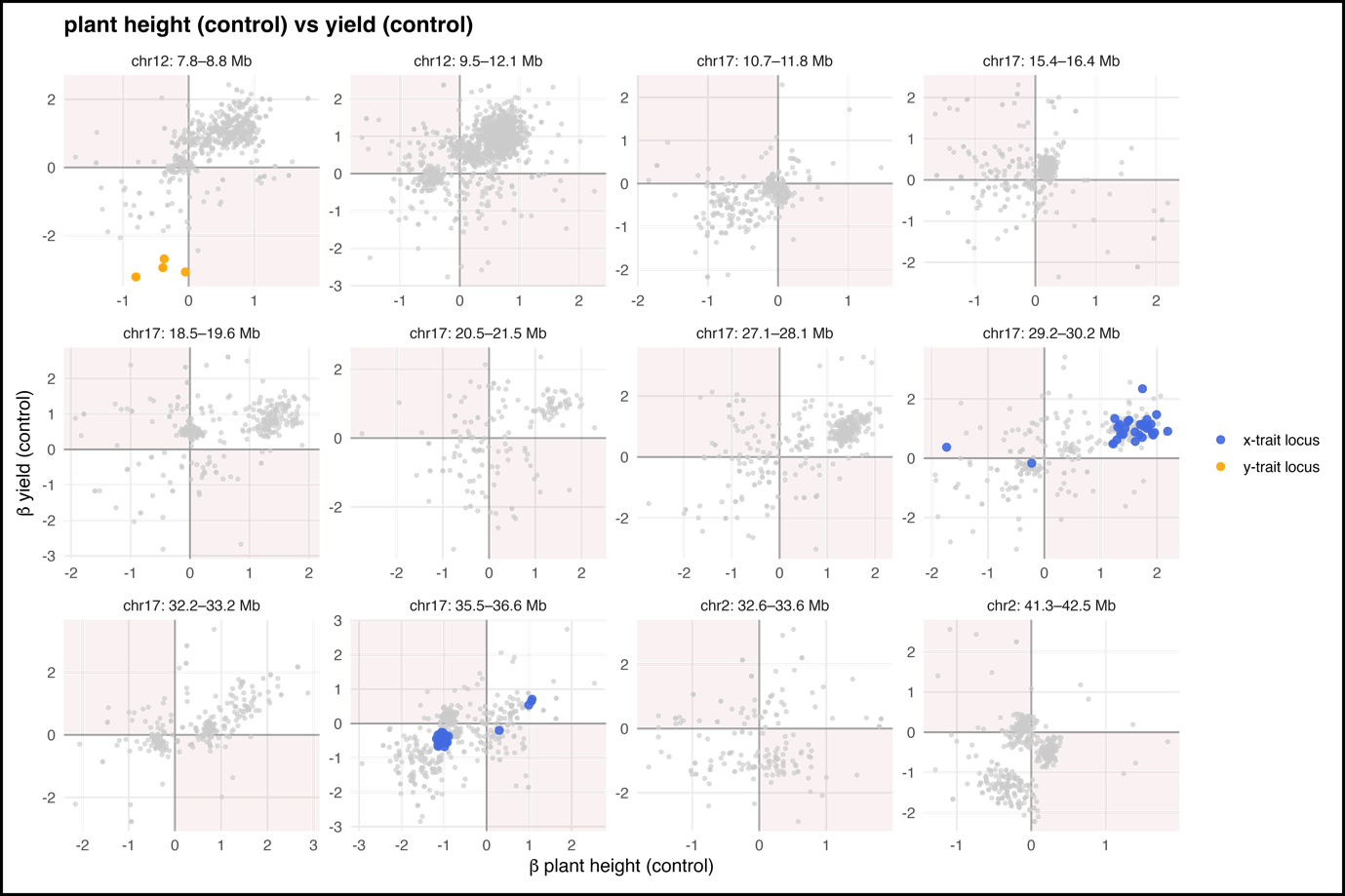

Supplementary figure 11: Comparison of the effects of loci on shared chromosomes between plant height and yield under control conditions. Blue dots indicate that the locus was significant for the trait on the x axis, while yellow dots indicate that the trait was significant for the trait on the y axis. The absence of yellow or blue dots indicates that one of the two traits was significant under drought conditions.
